# Adversity-linked cell-type-specific molecular changes in the orbitofrontal cortex in major psychiatric disorders

**DOI:** 10.64898/2026.12.11.773433

**Authors:** Tamim Ahsan, Dominic Kaul, Amber R Curry, Nathalie Gerstner, Lezanne Ooi, Janine Knauer-Arloth, Natalie Matosin

## Abstract

Adversity, such as neglect or abuse, increases risk for many psychiatric disorders, suggesting shared biological pathways that cut across diagnoses. To resolve these, we profiled the orbitofrontal cortex (BA11), a region critical for emotion regulation and decision-making, in 91 brain donors (34 controls; 57 with schizophrenia, major depression, or bipolar disorder) stratified by adversity exposure. Single-nucleus transcriptomic (∼800,000 nuclei), chromatin accessibility (∼400,000 nuclei), and spatial transcriptomic analyses identified deep-layer excitatory neurons and oligodendrocyte progenitor cells as most affected by adversity. In deep-layer excitatory neurons, adversity was associated with upregulated dendritic morphogenesis, increased *SH3GL2* expression, disrupted *FOSL2*- and *STAT1*-regulated networks converging on dendritic spine remodelling, and repressed DNA repair. Oligodendrocyte progenitor cells showed dysregulated proliferation and differentiation. Astrocyte signalling to both cell types was impaired. Spatial data suggested adversity-related reduction of deep-layer excitatory neurons and increase in oligodendrocyte progenitor cell abundances. These findings reveal cell-type-specific mechanisms linking adversity to psychiatric risk.

## Introduction

Psychiatric disorders affect nearly 1 billion people worldwide, costing trillions of dollars in healthcare expenses and lost productivity [1]. Unfortunately, available treatment options are insufficient, and their efficacy has not improved in over five decades [2]. This stagnation of therapeutic development is mainly caused by the inability of the existing classification systems, including Diagnostic and Statistical Manual of Mental Disorders (DSM), to offer accurate diagnosis [3]. Such challenges of achieving diagnostic accuracy stem partly from overlapping symptoms and high comorbidities, which may arise from shared molecular aetiologies across psychiatric disorders [4]. This warrants a paradigm shift in psychiatric research that involves explorations of molecular alterations induced by risk factors of psychopathologies that cut across diagnostic boundaries. This approach of investigating shared aetiology rather than focusing on an individual diagnostic category is known as a transdiagnostic approach.

Adversity, defined as exposure to external harmful conditions such as neglect, abuse or violence, is a major transdiagnostic risk factor for psychiatric disorders [5,6]. Adverse experiences may lead to changes in gene expression and regulation, which can generalise across multiple mental disorders [7,8]. Therefore, identifying adversity-linked molecular alterations that constitute common etiological mechanisms underlying diverse psychiatric disorders may facilitate the discovery of biomarkers for patient stratification and consequently enable the development of more precise therapeutic approaches.

The orbitofrontal cortex (OFC), a subregion of the prefrontal cortex (PFC), is involved in higher cognitive processes including decision making, reward processing and regulation of emotions [9]. In humans, it develops over an extended period, with its synaptic pruning continuing well into the third decade of life [10]. This makes this region highly vulnerable to adversity, which may affect its developmental trajectory during its prolonged window of maturation [11]. Studies have shown adversity-induced cross-diagnostic structural changes in the OFC [12–14], but molecular studies are quite limited. Additionally, human OFC does not have a one-to-one homologue in rodents and displays distinct connectivity patterns compared to other primates [15], making it difficult to study in animal models.

Although there are several single-nucleus and/or spatial multiomics studies that explored the effects of adversity in various PFC subregions in psychiatric patients [16–18] and examined neurodegenerative disorder-related molecular changes in OFC [19], most of the existing knowledge pertaining to adversity-induced and/or psychopathology-associated alterations in human OFC comes from neuroimaging and bulk omics studies [20,21]. In general, these studies reported reduced cortical thickness, as well as dysregulated inflammatory pathways, calcium signalling, energy metabolism, proteostasis and neurotransmissions, among other processes, in the OFC of psychiatric patients [22,23]. However, these approaches cannot fully resolve the cellular, spatial and functional heterogeneity of complex brain tissues, which are best addressed by single-cell and spatial omics technologies [24]. Although a recent study showed altered regulatory landscapes in the OFC astrocytes of major depressive disorder (MDD) patients by leveraging fluorescence-activated nuclei sorting (FANS) and bulk omics [21], adversity-linked molecular changes in the OFC of psychiatric patients are yet to be clearly established at the spatial and cellular resolution.

In our earlier studies, we first illustrated cell-type-specific transcriptomic and epigenomic changes in the OFC of psychiatric cases without considering any history of adversity exposure [25,26]. We then navigated adversity-related transcriptomic changes in astrocytes from OFC and mapped them to cortical layers [27]. In the present study, we further explored adversity-linked gene expression and regulatory changes across multiple cell-types from the OFC by profiling single-nucleus transcriptomics and chromatin accessibility and localized some of these alterations to cortical layers utilizing spatial transcriptomics. Specifically, we focused on Brodmann Area 11 (BA11) of postmortem human brain samples, which is a subregion of OFC without any homologue in rodents. We adopted a transdiagnostic approach incorporating four different psychiatric diagnoses, namely schizophrenia (SCZ), major depressive disorder (MDD), bipolar disorder (BD) and schizoaffective disorder (SCA). Our efforts identified a set of candidate genes, cell-types and cortical layers that may be disproportionately affected by adversity across psychiatric disorders, highlighting priorities for future hypothesis-driven studies.

## Materials and Methods

### Experimental design and datasets

The study employed single-nucleus RNA sequencing (snRNA-seq), single-nucleus assay for transposase-accessible chromatin sequencing (snATAC-seq), and spatial transcriptomics (spRNA-seq) to characterise molecular alterations across three groups: neurotypical controls, low-adversity cases, and high-adversity cases (Figure 1A). High adversity was defined as severely adverse life experiences involving psychological stressors such as neglect, abuse or loss of a loved one, that had the potential to directly contribute to psychopathology. Data on this categorization was made by clinicians and provided by the New South Wales Brain Tissue Resource Centre (NSW BTRC) in Sydney, Australia (Table S1). Integration of the snRNA-seq and snATAC-seq datasets enabled the identification of adversity-associated, cell type-specific dysregulation of genes and biological pathways, a subset of which was subsequently validated using spRNA-seq data. These analyses utilized single-nucleus datasets previously generated, published and made publicly available by our group and collaborators [25,26].

**Figure 1:**
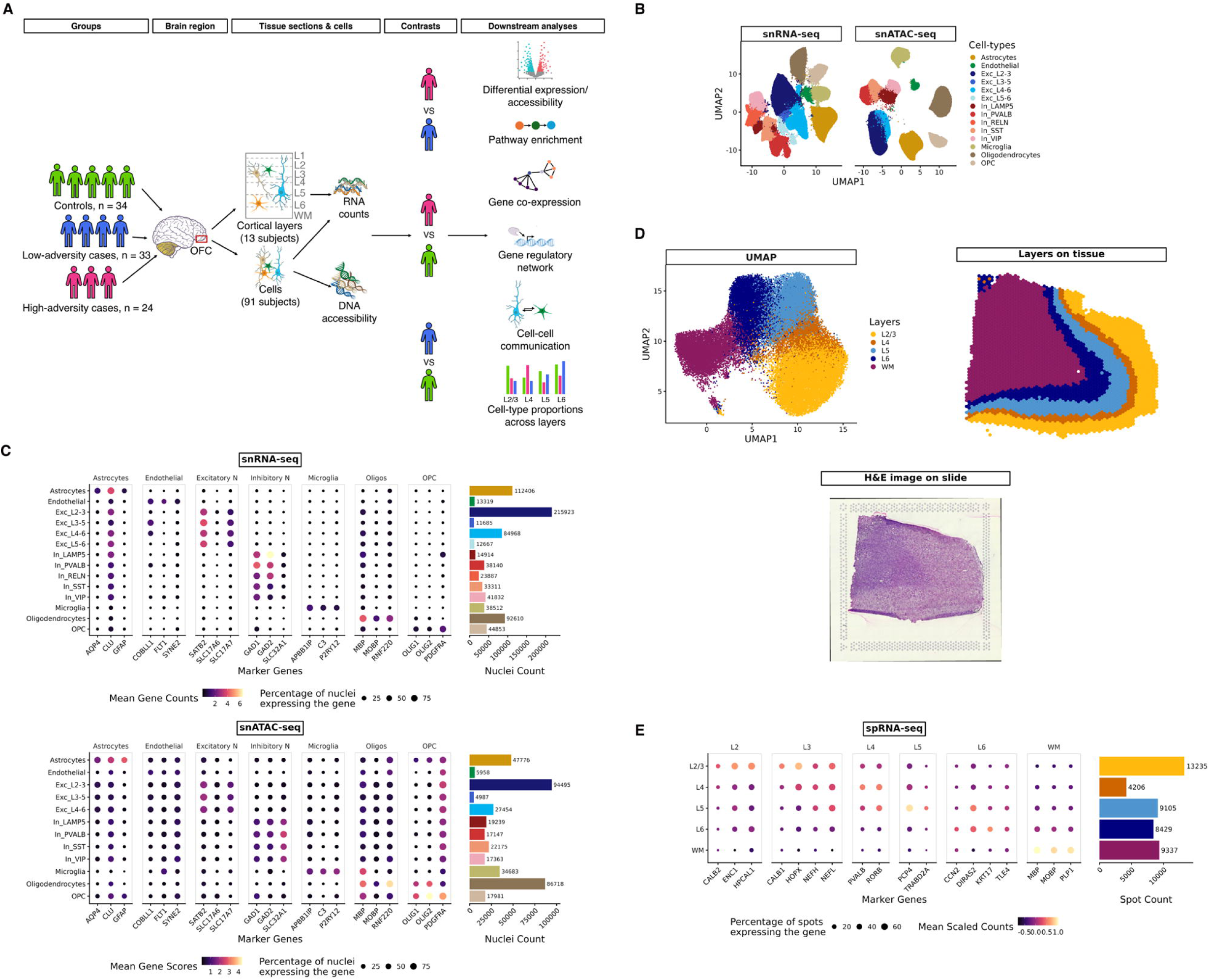
Cellular and spatial heterogeneity of orbitofrontal cortex. **(A)** A schematic representation of the experimental design. Orbitofrontal cortex (OFC) samples were collected from neurotypical controls, high-adversity cases and low-adversity cases. Adversity-associated molecular changes were then investigated by profiling single-nucleus transcriptome and chromatin accessibility, as well as spatial transcriptome, followed by a series of downstream analyses aimed at unmasking alterations in gene expression, regulation, pathways, cell-cell communications and cellular abundances. **(B)** Uniform manifold approximation and projection (UMAP) of 779,027 nuclei belonging to 14 cell-types in 86 donors from single-nucleus RNA sequencing (snRNA-seq) data and of 395,976 nuclei belonging to 12 cell-types in 89 donors from single-nucleus Assay for Transposase-Accessible Chromatin using sequencing (snATAC-seq) data. **(C)** Patterns of cell-type-specific marker gene expressions and nuclei counts across the annotated cell-types in snRNA-seq (upper subpanel) and snATAC-seq (lower subpanel) datasets. In both subpanels, the bubble plots on the left show expression/accessibility patterns of marker genes (x axis) across the cell-types (y axis), with the colour gradients showing either the mean gene expressions (snRNA-seq) or mean gene scores (snATAC-seq) and the bubble sizes depicting the percentage of nuclei which had non-zero counts for the genes. The bar plots on the right illustrate nuclei counts (x axis) across the cell-types (y axis) **(D)** Computationally detected spatial domains (layers) and representative tissue section from spatial transcriptomic (spRNA-seq) dataset. The upper left subpanel contains UMAP plot of the 44,312 spots belonging to different spatial layers including cortical layers (L2/3, L4, L5 and L6) and white matter (WM) in 13 donors. The bottom subpanel shows a Hematoxylin & Eosin (H&E)-stained representative tissue section, while the upper right subpanel depicts the computationally detected layers overlayed in the same tissue section. **(E)** Spatial distribution of the cortical layer-specific canonical marker gene counts (scaled) across the spatial domains (layers) and the spot counts per layer. The contents of the bubble and the bar plots can be described in the same manner as (C).

The cohort initially comprised 92 adults consisting of 35 neurotypical controls (low-adversity exposure, n = 34; high-adversity exposure, n = 1) and 57 psychiatric cases (low-adversity exposure, n = 33; high-adversity exposure; n = 24) [25,26]. For the current study, 34 neurotypical controls with low-adversity exposure and all 57 psychiatric cases were retained since 1 high-adversity control would not benefit downstream analyses based on adversity-derived stratification. The 91 selected samples were matched for sex, age, brain pH and post-mortem interval (Table 1). The cases were diagnosed with one of the four psychiatric disorders, namely schizophrenia (SCZ) (n = 38), schizoaffective disorder (SCA) (n = 7), major depressive disorder (MDD) (n = 7) and bipolar disorder (BD) (n = 5), and none had a diagnosis of any neurodegenerative disorder. The detailed cohort metadata can be found in Table S1.

**Table 1:** Metadata of the subjects included into downstream analysis.

| **Omics layers** | **Contrasts<sup>a</sup>** | **Conditions** | **Number of donors (n)** | **Age (years)<sup>b</sup>** | **PMI (hours)<sup>b</sup>** | **RIN<sup>b</sup>** | **Brain pH<sup>b</sup>** | **Sex<sup>c</sup>** | **Diagnosis<sup>d</sup>** | **Nuclei/spot counts<sup>e</sup>** |
|---|---|---|---|---|---|---|---|---|---|---|
| **snRNA-seq** | High- vs low-adversity cases | High-adversity cases | 21 | 54.95 ± 17.02 | 38.67 ± 20.06 | 7.31 ± 1.36 | 6.58 ± 0.24 | M = 14<br>F = 7 | SCZ = 12<br>BD = 3<br>MDD = 4<br>SZA = 2 | 199335 |
|  |  | Low-adversity cases | 27 | 53.00 ± 11.82 | 31.29 ± 13.85 | 7.38 ± 0.89 | 6.59 ± 0.2 | M = 17<br>F = 10 | SCZ = 18<br>BD = 2<br>MDD = 2<br>SZA = 5 | 248790 |
|  | High-adversity cases vs Controls | High-adversity cases | 22 | 54.36 ± 17.07 | 36.7 ± 18.6 | 7.3 ± 1.3 | 6.57 ± 0.23 | M = 16<br>F = 6 | SCZ = 14<br>BD = 2<br>MDD = 4<br>SZA = 2 | 208433 |
|  |  | Controls | 28 | 57.03 ± 13.52 | 28.75 ± 10.37 | 7.31 ±1.09 | 6.66 ± 0.23 | M = 17<br>F = 11 | - | 249269 |
|  | Low-adversity cases vs Controls | Low-adversity cases | 31 | 52.77 ± 11.22 | 31.77 ± 13.68 | 7.36 ± 0.86 | 6.57 ± 0.2 | M = 19<br>F = 12 | SCZ = 22<br>BD = 2<br>MDD = 2<br>SZA = 5 | 280007 |
|  |  | Controls | 27 | 57.11 ± 12.51 | 31.53 ± 10.56 | 7.4 ± 1.1 | 6.69 ± 0.23 | M =15<br>F = 12 | - | 236782 |
| **snATAC-seq** | High- vs low-adversity cases | High-adversity cases | 20 | 54.45 ± 17.3 | 37.6 ± 19.96 | - | 6.59 ± 0.24 | M = 14<br>F = 6 | SCZ = 11<br>BD = 3<br>MDD = 4<br>SZA = 2 | 88983 |
|  |  | Low-adversity cases | 24 | 52.15 ± 11.89 | 31.79 ± 14.53 | - | 6.62 ± 0.19 | M = 15<br>F = 9 | SCZ = 15<br>BD = 2<br>MDD = 2<br>SZA = 5 | 106778 |
|  | High-adversity cases vs Controls | High-adversity cases | 22 | 53.86 ± 16.91 | 37.27 ± 19.53 | - | 6.6 ± 0.24 | M = 16<br>F = 6 | SCZ = 13<br>BD = 3<br>MDD = 4<br>SZA = 2 | 97882 |
|  |  | Controls | 26 | 57.07 ± 13.97 | 28.17 ± 10.54 | - | 6.65 ± 0.23 | M = 15<br>F = 11 | - | 115678 |
|  | Low-adversity cases vs Controls | Low-adversity cases | 33 | 52.36 ± 11.61 | 32.27 ± 13.4 | - | 6.57 ± 0.2 | M = 19<br>F = 14 | SCZ = 23<br>BD = 2<br>MDD = 3<br>SZA = 5 | 146822 |
|  |  | Controls | 29 | 55.51 ± 13.72 | 32.57 ± 10.94 | - | 6.67 ± 0.24 | M = 17<br>F = 12 | - | 129025 |
| **spRNA-seq** | - | High-adversity cases | 7 | 51.43 ± 17.04 | 45.79 ± 23.52 | 7.44 ±1.28 | 6.6 ± 0.14 | M = 7 | SCZ = 4<br>BD = 2<br>SZA = 1 | 25630 |
|  |  | Low-adversity cases | 2 | 60 | 30.5 ± 4.24 | 7.00 ± 0.42 | 6.52 ± 0.11 | M = 1<br>F = 1 | SCZ = 1<br>BD = 1 | 6784 |
|  |  | Controls | 4 | 49 ± 17.87 | 34.38 ± 4.42 | 7.85 ± 0.17 | 6.74 ± 0.06 | M = 3<br>F = 1 | - | 11898 |

<sup>a</sup>For spRNA-seq, there was not enough samples to carry out the pair-wise contrasts. Contrasts indicate comparisons among groups
<sup>b</sup>For continuous covariates, mean ± standard deviation values are being reported. PMI = postmortem interval, RIN = RNA integrity number.
<sup>c</sup>M = Male and F = Female
<sup>d</sup>SCZ = Schizophrenia, BD = Bipolar Disorder, MDD = Major Depressive Disorder and SZA = Schizoaffective Disorder
<sup>e</sup>Numbers of nuclei in snRNA-seq and snATAC-seq, and number of spots in spRNA-seq that passed the quality control step

Fresh-frozen postmortem tissues of BA11 from OFC were sourced from NSW BTRC. Gray matter was sampled via a straight-edge razor from the third 8- to 10-mm coronal slice. The dissection level was standardized using neuroanatomical landmarks, primarily the straight and medial orbital gyri, at a plane anterior to the corpus callosum. snRNA-seq and snATAC-seq datasets contained samples from all 91 donors selected for the current study. A subset of the cohort (13 donors including 4 controls, 2 low-adversity cases and 7 high-adversity cases) was used to generate the spatial transcriptomic (spRNA-seq) dataset (Table S1).

This study was conducted with ethical approval from The University of Sydney (HE2024/000380) the University of Wollongong (HE2018/351; HE2020/308) and Ludwig Maximilians-Universität Munich (#22-0523) as previously described [25–27]. Informed consent was obtained from all donors or their next of kin through each brain bank’s established protocols under their ethical approval.

### Generation, preprocessing and cell-type annotation of snRNA-seq and snATAC-seq datasets

The details of the single-nucleus dataset generation, preprocessing and annotation can be found in the Methods S1. Briefly, nuclei extraction, library preparation (Chromium Next GEM Single Cell 3′ Kit v3.1, paired snRNA-seq and snATAC-seq per donor, ∼10,000 nuclei each) and sequencing (Illumina NovaSeq 6000) were performed using our established protocol [26].

For snRNA-seq data, quality control (QC), doublet removal, normalisation, dimensionality reduction and Leiden clustering were performed in Scanpy [28]. 86 high-quality donors were retained. Cell types were annotated by label transfer from the Allen Brain Map reference (Human Multiple Cortical Areas) and fine-tuned with canonical marker genes. Multiple subpopulations of the same cell-type (three for Exc_L4-6, two each for Exc_L5-6, In_PVALB and astrocytes) were aggregated within the same cluster resulting in a total of one cluster each for Exc_L4-6, Exc_L5-6, In_PVALB and astrocytes to increase nuclei counts for our adversity-stratified analysis.

For snATAC-seq data, 89 donors were retained after QC. Gene-score matrices (ArchR [29]) were used to align snATAC-seq nuclei to snRNA-seq nuclei for label transfer. Cell-type annotation was done based on similarity with annotated snRNA-seq nuclei and fine-tuned with the same marker genes used for snRNA-seq. Like snRNA-seq annotation, multiple subpopulations of cell-types were aggregated within the same cluster to aid our analysis.

### Downstream analysis of snRNA-seq data

#### Differential expression analysis

Covariate selection to account for the impact of demographic, biological and technical variables on gene expression was performed as described before [25]. Briefly, PCA and canonical correlation analysis on a normalised full pseudobulk matrix identified RIN, PMI, brain pH, age, library preparation batch and sex as relevant covariates (Methods S2). Next, donor x gene count matrices were generated for all cell-types separately. The effects of the selected covariates, along with the condition variable (controls and cases with high or low adversity) were removed from voom-transformed counts for each cell-type using the removeBatchEffect function from limma v3.66.0 [30]. PCA was performed using the corrected counts, and the first PC (PC_noise) was included into our model to account for cell-type-specific hidden noises.

To remove outliers and perform differential expression analysis (DEA), only genes with at least 10 counts in cell-type-specific pseudobulk donor x gene count matrix for at least 75% of the donors were kept. For outlier detection, variance stabilising transformation was done, followed by PCA. Donors with PC1 outside the range of mean PC1 ± 3SD (plus/minus 3 times the standard deviation) were removed. The process was repeated until no outliers remained. DEA was done using the raw counts from the outlier-removed matrices with design matrix “∼ condition + age + pH + RIN + PMI + sex + lib_batch + PC_noise” in DESeq2 v1.50.2 [31] and edgeR v4.8.2 [32]. With DESeq2, log_2_FoldChange shrinkage was performed using apeglm [33], followed by Wald test. With edgeR, quasi-likelihood negative binomial generalised log-linear model was fitted to the count data. Three pairwise contrasts, namely high- vs low-adversity cases, high-adversity cases vs controls and low-adversity cases vs controls, were made.

From here on, donors were selected for all downstream analyses on the single-nucleus modalities involving pairwise contrasts using following criteria – (a) all selected library preparation batches had donors from both biological conditions being contrasted (Figure S1A), (b) all psychiatric diagnoses were represented in each of the contrasts (Figures S1B, C) and (c) values of the continuous covariates of interest did not significantly differ between the groups across the contrasts in either of the single-nucleus datasets (Figure S1D and S1E). Additionally, various cell-types had similar proportions across the contrasts (Figures S2A, B).

Impacts of adversity on the gene expressions and stable differentially expressed genes (DEGs) were further determined by 100 iterations of down-sampling to 6000 nuclei and 80% nuclei per cell-types, respectively, followed by DEA. Down-sampling to 6000 nuclei per cell-type made sure equal number of nuclei were being compared. Resulting DEG counts were compared using Wilcoxon Rank Sum test followed by p value adjustment using Benjamini-Hochberg method. Random subsampling of 80% nuclei per cell-type ensured adequate nuclei were sampled for identifying stable DEGs. Both scenarios facilitated the randomization of various covariates and thus assured the robustness of the findings.

#### Multivariate adaptive shrinkage (MASH) analysis

Multivariate adaptive shrinkage (MASH) analysis was performed using mashr package v0.2.79 [34] to allow for an improved estimation of log_2_FoldChange via information sharing across the contrasts leveraging a Bayesian approach. Unshrunk log_2_FoldChange values from DEA (DESeq2) were used. A correlation matrix was generated using the estimate_null_correlation_simple function to account for the overlapping samples across contrasts. Only genes with strong signals (Z-score > 2) were retained. Both data-driven and canonical covariance matrices were then used to run the MASH analysis.

#### Gene set enrichment analysis

Genes were ranked based on the metric -log_10_(p-value)*sign(log_2_FoldChange), and gene set enrichment analysis (GSEA) was performed using clusterProfiler package v4.18.4 [35]. Gene ontology (GO) [36], Kyoto encyclopedia of genes and genomes (KEGG) pathway [37] and Reactome pathway [38] (via ReactomePA package v1.54.0 [39]) enrichments were performed.

#### Cell-cell communication analysis

Cell-cell communications were inferred using LIANA+ v1.5.1 [40] leveraging a modified framework of multi-omics factor analysis (MOFA) to capture context-driven intercellular communication programmes following the tutorial for LIANA+. First, an scVI model was set up on gene expression data from high- and low-adversity cases with the library preparation batches as the batch key utilising scvi-tools v1.3.3 to get batch-corrected normalised counts [41]. The model was trained for a maximum of 50 epochs with early stopping enabled. Corrected counts were then extracted from the trained model using all batches for transformation. The counts were scaled so that they would sum to 10000 and log1p transformed.

Next, ligand-receptor interaction scores were obtained separately for each donor via a consensus ranking approach. A multiview structure was then constructed using the ligand-receptor scores per donor, where each view comprised interactions between two cell-types. Initially, the data was then decomposed into 15 factors using the MOFA+ model via muon python package v0.1.7 [42]. The scores for the factors from high- and low-adversity cases were compared by fitting linear models (factor scores ∼ condition + sex + Age + PMI + RIN + brain PH). Beyond factor 8, none of the factors had mean R^2^ values > 2.5%. Therefore, three more rounds of CCCI analyses were performed where the ligand-receptor data was decomposed into 8, 9 and 10 factors. Factor scores between the conditions were compared using linear models with the same formula as before. The pathways implicated in the cell-cell communication patterns captured by the factors with significantly different scores across the conditions were identified by fitting multivariate linear models to the ligand-receptor loadings using decoupler python package v2.1.1 [43]. The pathway-related information came from PROGENy, which contains data from signalling perturbation experiments [44].

#### Weighted gene co-expression network analysis (WGCNA)

Cell-type-specific pseudobulk count matrices were generated and genes were filtered exactly in the same way as DEA. Effects of age, sex, PMI, RIN, brain_pH and lib_batch were removed while preserving the condition-specific effects using limma v3.66.0 [30]. The corrected counts were used to find coexpression modules using PyWGCNA v2.2.1 [45]. The module-trait correlations (Pearson’s correlation) were calculated and the p-values were adjusted using BH method. Interactions among protein-coding genes from the modules with strong correlations with the condition were queried in STRING database via Cytoscape app v3.10.3 [46]. MCODE v2.0.3 [47] was used to find densely connected subnetwork within the network.

#### Compositional/differential abundance analysis

Differential abundance analysis was performed with scCODA v0.1.9 [48]. Excitatory and inhibitory neuronal subtypes were aggregated into two clusters and labelled as excitatory and inhibitory neurons, respectively. Age, sex, PMI, RIN, lib_batch and condition were included as covariates into the model. scCODA requires a reference cell-type, which is assumed to be unchanged by the biological condition of interest, so that the abundance of other cell-types can be compared to it. Since we did not make any such assumption about our dataset, we carried out the process iteratively. During each iteration, one cell-type was set to be the reference cell-type and the abundance of other cell-types were compared across the conditions.

#### Gene regulatory network inference

Gene regulatory networks were inferred in high- and low-adversity cases using PySCENIC v0.12.1 [49]. Only genes that were expressed in at least 5% of the nuclei were kept. Raw counts were normalised by a shifted logarithm approach. Batch correction was performed using the ComBat API [50] of Scanpy to remove the effects of library preparation batches while retaining the biological impacts of the conditions. The corrected counts were used to infer GRNs for candidate transcription factors (TFs) using GRNBoost2 [51]. Transcription factor lists were obtained from PySCENIC’s reference data (https://resources.aertslab.org/cistarget/) and from https://humantfs.ccbr.utoronto.ca/download/v_1.01/TF_names_v_1.01.txt. These two lists were merged to obtain a list of 2093 unique TFs. Indirect targets were pruned based on motif discovery, and regulon activity per cell was calculated using area under curve. The reference ranked whole genome (hg38_500bp_up_100bp_down_full_tx_v10_clust.genes_vs_motifs.rankings, hg38_10kbp_up_10kbp_down_full_tx_v10_clust.genes_vs_motifs.rankings) and TF to motif enrichment databases (motifs-v10nr_clust-nr.hgnc-m0.001-o0.0.tbl) were downloaded from https://resources.aertslab.org/cistarget/. Regulons with AUC values of 0 in ≥ 10% of the nuclei were removed. The values between high- and low-adversity cases were compared using Wilcoxon Rank-Sum method, followed by p-value adjustment by BH method.

### Downstream analysis of snATAC-seq data

#### Gene score-based differential accessibility and gene set enrichment analyses

Gene-wise scores per donor were summed up for each cell-type and divided by the number of nuclei aggregated. Only genes with at least 0.1 score in at least 75% of the donors were retained for the analysis. Outliers were removed using the same process as DEA. Linear models were fitted for each gene in each cell-type with gene scores as the response variables and covariates selected during DEA (except RIN) as the explanatory variables, followed by Wald test. Genes with false discovery rate (FDR) < 0.1 were considered differentially accessible.

#### Integration with snRNA-seq

To integrate snRNA-seq data with snATAC-seq data, a subset of snRNA-seq data was taken. Only cell-types found in both modalities were retained. Nuclei with < 200 genes and genes with > 0 counts in < 50 nuclei were removed. This type of integration does not require all donors from snRNA-seq but needs all cell-types to be adequately represented [18]. Hence, Shannon’s entropy, Gini-Simpson diversity and number of nuclei for each donor were calculated to find out donors with good representation of the cell-types. Based on these three metrics, the donors were ranked and nine highest quality donors (three from of the three conditions) were selected (Table S2). This subset of snRNA-seq dataset was integrated with snATAC-seq dataset using addGeneIntegrationMatrix function in ArchR v1.0.3 [29].

#### Peak calling and linking genes to peaks

Pseudobulk replicates were created using addGroupCoverages function in ArchR. Peaks were called using macs2 algorithm [52] via ArchR. Using the GeneIntegrationMatrix added in the previous step, peaks were linked to genes with addPeak2GeneLinks function in ArchR. Empirical p-values were calculated during the process. Peaks with correlation > 0.5 and empirical FDR < 0.05 were retained. Peak matrix was called and link of these peaks to genes were reestablished.

#### Differentially accessible peak analysis

Differential accessibility of peaks linked to genes were determined in two ways – 1) peaks with ≥10 counts in ≥ 75% of the donors for each cell-type were retained and differential analysis was done using DESeq2 exactly in the same way as DEA and (2) negative binomial regression models were fitted to the pseudobulk counts for retained peaks (> 0 counts in at least 1% nuclei) linked to selected genes in specific cell-types using MASS v7.3.65 (ISBN 0-387-95457-0), while accounting for the covariates considered during gene score-based differential accessibility analysis and p values were adjusted using BH method.

#### Motif enrichment analysis

Gene-linked peaks were annotated with motifs from JASPAR database [53] using addMotifAnnotations function in ArchR. Then, peaks with nonzero counts in ≥ 1% of the nuclei and linkage to differentially expressed genes in specific cell-types were kept. Finally, hypergeometric test was performed. Up- and down-regulated genes were considered separately.

### Diagnosis-specific analysis

To assess if the adversity-associated changes in gene expressions and regulation were driven by the psychiatric diagnoses themselves, comparative analyses were performed separately for cases with and without Schizophrenia (details in Methods S2).

### Multiomics pathway enrichment analysis

To examine which pathways were being impacted at both epigenomic and transcriptomic levels, multiomics pathway enrichment analysis was performed using the results from differential expression and gene score-based differential accessibility analyses in ActivePathways v2.0.6 [54]. Only genes tested in both analyses were retained. The raw p-values for the differential results were merged using direction merging method. Gene sets for gene ontology (GO) were downloaded as gmt files from https://download.baderlab.org/EM_Genesets/June_01_2025/Human/symbol/.

### Spatial transcriptomics

#### Dataset generation

The spRNA-seq dataset was prepared following our previous protocol [27]. Briefly, 10 µm OFC (BA11) sections were mounted, H&E-stained, imaged, permeabilised and processed into Visium (10x Genomics) libraries, then sequenced on a NovaSeq 6000 as described (Methods S3). A total of 48,154 spots (2,645-4,422 per slide) across 13 samples (4 controls, 2 low-adversity cases and 7 high-adversity cases) were sequenced (Table S1). Reads were aligned with Space Ranger (GRCh38, Ensembl 98); mapping metrics are in Methods S3.

#### Quality control and clustering

Quality control (QC) and clustering were done in parallel to fully utilise the spatial resolution of the data. The Space Ranger outputs were first loaded into Squidpy v1.6.5 [55] as AnnData objects. Mitochondrial, ribosomal and haemoglobin genes were then removed. Next, for each donor, spots with < 3 and genes with > 0 counts in < 3 spots were filtered out using Scanpy v1.11.1 [28].

The AnnData objects derived therefrom were used for clustering using SEDR v1.0.0 [56]. It leverages deep autoencoder combined with a masked self-supervised learning mechanism to learn low-dimensional latent representation of the gene expression, which can then be used for clustering. First, a graph dictionary containing neighbourhood graph based on spatial coordinates was constructed for each AnnData object separately. All AnnData objects and graph dictionaries were then combined to form a single AnnData object. Genes detected in < 50 spots and with < 10 counts were filtered out.

Normalisation was performed using a shifted-logarithm approach and 4000 highly variable genes (HVGs) were identified using the seurat_v3 flavour in Scanpy. The normalised gene expression values for the HVGs were scaled and 200 PCs were calculated which were used to learn low-dimensional representation of gene expression via SEDR. This representation was batch-corrected, with each donor as a batch, using harmonypy v0.0.10, the python implementation of Harmony algorithm [57]. The batch-corrected low-dimensional representation was then used for clustering with mclust algorithm [58] via SEDR. The number of clusters was set to 7-10.

The identified clusters were visualised on the corresponding tissue sections. Each cluster was manually inspected to see if they represented any of the cortical layers. Clusters that contained very few nuclei with sporadic distribution pattern were removed. Cortical layer annotation was further fine-tuned using the following layer-specific marker genes[27,59] - layer 1: *RELN*, layer 2: *CALB1*, layer 3: *NEFL*, layer 4: *RORB*, layer 5: *PCP4, DIRAS2*, white matter: *MBP*. Finally, 44312 spots and 18872 genes were retained which formed the cortical layers 2/3, 4, 5 and 6, along with white matter.

#### Deconvolution

We used cell2location v0.1.4 [60] to deconvolute our spRNA-seq dataset using our snRNA-seq to map cell-types to spots. First, 12656 genes identified in both our snRNA-seq and spRNA-seq dataset after quality control were retained. Mitochondrial genes were not included for this analysis. To obtain the reference signature, a reference model was set up for snRNA-seq data with the library batch and sex as categorical covariates, RIN, pH and age as continuous ones, individual donors as the batch key. The reference signature derived from this step was used for spatial mapping using the spRNA-seq dataset following Cell2location’s tutorial.

Mean proportions of cell-types per spot were calculated for each donor. Since there were only two low-adversity cases, cell-type proportions were compared between controls (n = 4) and high-adversity cases (n = 7). First, it was made sure that none of the controls was an outlier (no control was > 1.5*standard deviation away from the mean for that group). All combinations of 4 out of 7 high-adversity cases (35 combinations in total) were compared against the 4 controls by estimating Wilcoxon effect sizes using rstatix v0.7.3 [61].

#### Gene regulatory network inference

Gene regulatory network inference was performed to identify regulons from spRNA-seq data using spaGRN v1.1.4 [62] following spaGRN’s tutorial for multi-cellular datasets. This method utilises the SCENIC workflow and incorporates spatial autocorrelations from the expression data. Regulons were identified for each sample individually. The preprocessing step involved removing any spots with < 10 and > 6000 genes and any genes with <10 counts or identified in < 3 spots. The same TF lists, ranked whole genome databases and motif annotation databases used for GRN inference using snRNA-seq data were also used here.

## Results

### Cellular and spatial heterogeneity of orbitofrontal cortex

To elucidate adversity-associated cell-type- and cortical layer-resolved molecular changes in the human OFC, we leveraged single-nucleus chromatin accessibility (snATAC-seq, n=91), gene expression (snRNA-seq, n=91), and spatial gene expression (spRNA-seq, n=13) levels in neurotypical controls (low adversity exposure) and psychiatric cases with either low- or high-adversity exposure (Figure 1A). After quality control, ∼780K nuclei from 86 donors, and ∼400K nuclei from 89 donors remained in the snRNA-seq and snATAC-seq datasets, respectively, along with >44K spots from 13 donors from spRNA-seq dataset. The detailed demographic information for the selected samples across the modalities can be found in Table 1.

In the snRNAseq dataset, we identified 14 cell-types, including 4 excitatory neuronal subtypes localized to different cortical layers (Exc_L2-3, Exc_L3-5, Exc_L4-6, Exc_L5-6), 5 inhibitory neuronal subtypes named after the marker genes that distinguished them (In_LAMP5, In_PVALB, In_RELN, In_SST and In_VIP), 4 glial cell-types (astrocytes, microglia, oligodendrocytes and oligodendrocyte precursor cells (OPCs)) and 1 vascular cell-type (endothelial cells) in snRNA-seq dataset (Figure 1B). Among these 14 cell-types, 12 were also present in the snATAC-seq dataset, but we could not identify any Exc_L5-6 and In_RELN nuclei (Figure 1B). We performed cell-type annotations in both single-nucleus modalities via label transferring from reference datasets and did further refinement based on the expression or accessibility patterns of canonical marker genes (Figure 1C). In both snRNA-seq and snATAC-seq datasets, upper layer excitatory neurons (Exc_L2-3) had the highest nuclei counts (Figure 1C). Significantly different read and feature counts were sampled from the cell-types, with excitatory neurons showing higher counts (Figures S2C, D).

For the spRNA-seq data, we computationally detected the spatial domains (*i.e.*, cortical layers L2/3, L4, L5, L6 and white matter) via spatially aware clustering (Figure 1D & Figure S3A) and confirmed the annotations using expression patterns of cortical layer-specific canonical markers (Figure 1E). The highest number of spots belonged to the upper layer (L2/3). Across the conditions, high adversity cases had lower spot counts sampled from L4 and higher counts from white matter (Figure S3B). Greater sample sizes are required to ascertain if these differences are biologically relevant.

### Differentially expressed and differentially accessible genes

We performed differential expression analysis (DEA) using both DESeq2 and edgeR packages. We reported results from DESeq2 (Figure 2) and ran edgeR as a sensitivity analysis. Both yielded concordant adjusted p values (padj) (Figure S4). The highest number of differentially expressed genes (DEGs) (padj < 0.1) for high- vs low-adversity contrasts were from deeper layer excitatory neurons (Exc_L4-6), followed by astrocytes and upper layer excitatory neurons (Exc_L2-3) (Figure 2A). Most of these DEGs were cell-type-specific (Figure 2B). Detailed results across all contrasts are in Figure S5 and Tables S3-S5.

**Figure 2:**
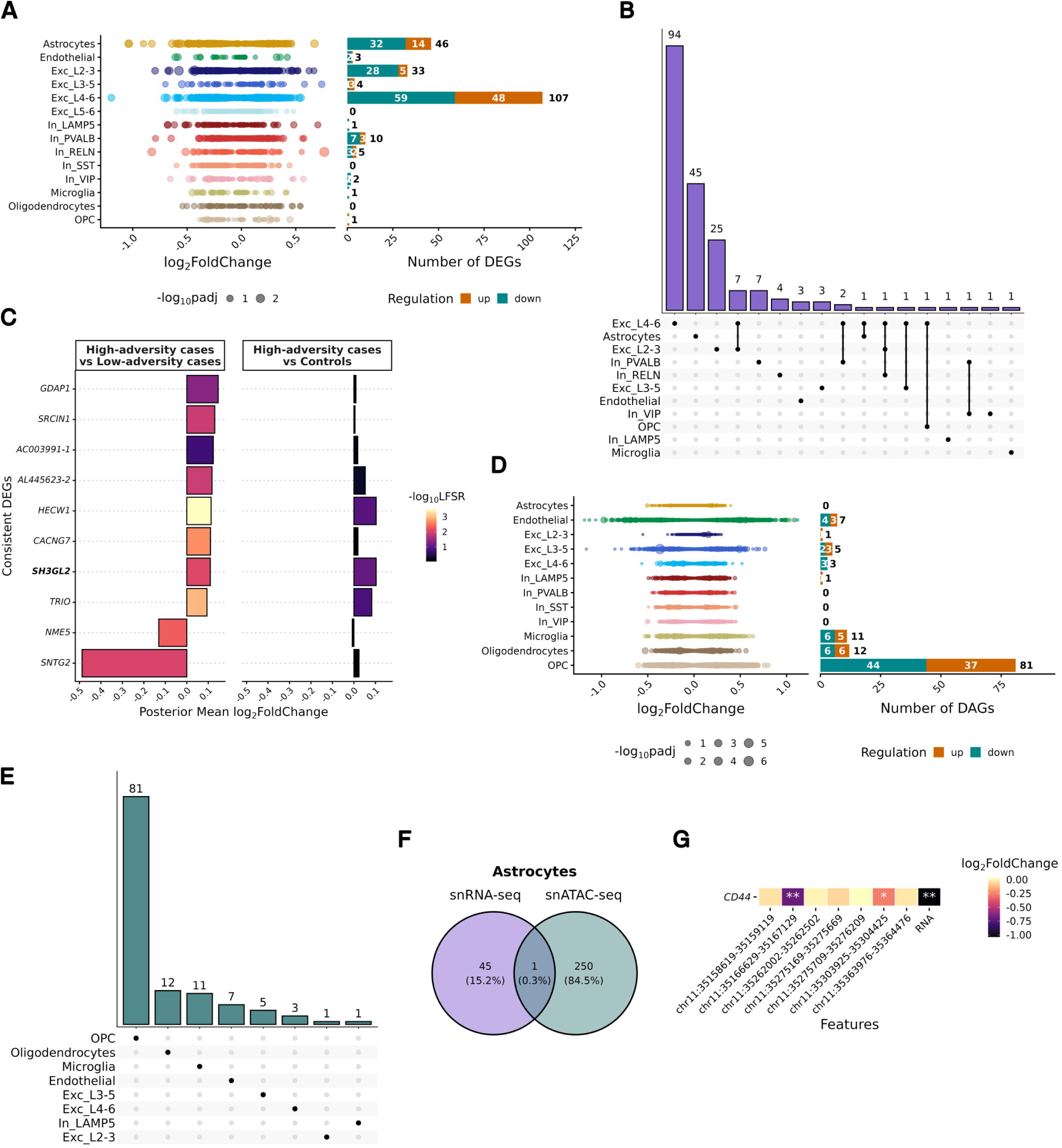
Differentially expressed and differentially accessible genes. **(A)** The distribution of the metrics from differential expression analysis (DEA) (left) and the counts of differentially expressed genes (DEGs) (right). The bubble plot on the left shows the log_2_FoldChanges (x axis) across the cell-types (y axis), with the bubble sizes depicting the - log_10_-transformed adjusted p-values (padj). Different colours indicate different cell-types. The stacked bar plot on the right shows the number of significantly (padj < 0.1) up- and down-regulated genes (x axis) in different fill colours across the cell-types (y axis). **(B)** Upset plot showing the intersections of DEGs across the cell-types for high- vs low-adversity cases. Bars in the upper subpanel shows the DEG counts that are unique to or shared across different cell-types with the actual counts appearing just above the bars, whereas the patterns of the DEG overlaps are depicted using dots and lines in the bottom subpanel. A single dot without any connection to any other dot indicates the DEGs are unique to the cell-type. Lines connecting multiple dots represent DEGs shared across the involved cell-types. **(C)** Estimates of posterior mean log_2_FoldChange (x axis) of the 10 consistent DEGs (y axis) in Exc_L4-6 from multivariate adaptive shrinkage (MASH) analysis of two contrasts involving high-adversity cases. These 10 genes were identified to be significant DEGs (padj < 0.1) in Exc_L4-6 in 100 out of 100 iterations of nuclei down-sampling (80% of the nuclei per cell-type) followed by differential expression analysis (DEA). The colour gradient represents the - log_10_ transformed values of local false sign rate (LFSR). Among the 10 consistent DEGs, only one gene, namely *SH3GL2* (written in bold italic letters) had LFSR < 0.1 in both contrasts. **(D)** The distribution of the metrics from gene score-based differential accessibility analysis (DAA) and the counts of differential accessibility gene (DAGs) across the cell-types. The contents of this plot can be described in the same way as those of (A). **(E)** Upset plot showing ntersections of DAGs across the cell-types for high- vs low-adversity cases. The contents can be described in the same manner as those of (B). **(F)** A Venn diagram depicting the intersection of DEGs and DAGs from gene-linked peak-based accessibility analysis (DESeq2) in Astrocytes for high- vs low-adversity cases. One gene (*CD44*) displayed both significant (padj < 0.1) differential expression and significant (padj < 0.1) differential accessibility in astrocytes. **(G)** A heatmap where colour gradient depicts log_2_FoldChange values in high- vs low-adversity cases for the peaks linked to *CD44* and the gene expression of *CD44* in astrocytes. All features were downregulated. *padj < 0.1, **padj < 0.05.

As different numbers of nuclei were sampled from different cell-types, 6000 nuclei per cell-type were randomly sampled and DEA was performed 100 times. Compared to the rest of the cell-types, Exc_L4-6 had significantly higher DEG counts across the 100 iterations (Fig S6A). For full dataset, DEGs in Exc_L4-6 across the contrasts were mostly unique (Figure S6B). To determine which genes displayed stable adversity-associated expression changes across Exc_L4-6 nuclei, we conducted DEA 100 times on randomly subsampled 80% of the nuclei. 10 genes were differentially expressed in for all 100 iterations (Table S6 and Figure S6C). These will be referred to as consistent DEGs hereafter.

We then performed multivariate adaptive shrinkage (MASH) analysis on the DEA results from the full dataset (*i.e.*, not subsampled) to update the log_2_FoldChange values via information sharing across the contrasts. Among the 10 consistent DEGs, the updated values for one gene (SH3 Domain Containing GRB2 Like 2, *SH3GL2*) were significantly higher than 0 in both contrasts involving high-adversity cases (Local False Sign Rate, LFSR < 0.1) (Figure 2C). Indeed, log_2_FoldChanges of this gene were higher in the DEA whenever high-adversity cases were present, with statistical significance (padj < 0.1) observed for high- vs low-adversity cases only (Figure S6D). For this contrast, *SH3GL2* was also found to be significantly upregulated in Exc_L3-5, in addition to Exc_L4-6 (Figure S6E).

In general, the results from the transdiagnostic DEA strongly correlated with those from schizophrenia-only analysis across cell-types, with Spearman’s ρ of 0.8 for Exc_L4-6 (Figures S7A, B). Although we could not perform DEA analysis separately on the rest of the diagnoses due to small sample sizes and confounding batch effects, we demonstrated that the corrected expressions of *SH3GL2* may be significantly higher in high-adversity cases regardless of diagnosis (Figure S7C).

Next, we performed differential accessibility analysis (DAA) using both gene scores and gene-linked peaks. In gene score-based analysis (Tables S7-S9), OPCs had the highest number of differentially accessible genes (DAGs) (padj < 0.1) for high- vs low-adversity cases (Figure 2D). We found that all the identified DAGs were cell-type-specific (Figure 2E). Notably, we found quite large number of DAGs via the gene score-based analysis in microglia (666 DAGs) and oligodendrocytes (DAGs = 505) for high-adversity cases vs controls and low-adversity cases vs controls, respectively (Figures S8A, B). Subsequent analysis revealed that the log_2_FoldChanges for all DAGs in those cell-types across those two contrasts lay within similar ranges and demonstrated strong correlations within the same cell-type (Figure S8C), suggesting these DAGs may not represent distinct adversity-associated impacts. Like DEA, DAA results also showed strong correlations between transdiagnostic and schizophrenia-only analysis, with Spearman’s ρ of ∼0.8 for OPC (Figures S9A, B). Strong correlations were also observed between results from all cases and from those without schizophrenia diagnosis (Figures S9C, D). Moreover, top differentially accessible genes in OPC had similar log_2_FoldChange values regardless of the diagnosis (Figure S9E).

To perform DAA leveraging the read counts that mapped to gene-linked peaks, we carried out anchor-based integration of snRNA-seq and snATAC-seq datasets. Marker gene distributions were concordant between expected and observed counts, supporting the success of the integration (Figure S10A). Through this peak-based approach (Table S10), we found astrocytes had the highest number of differentially accessible peaks (DESeq2 analysis) in high- vs low-adversity cases (Figure S10B). These peak counts varied widely across cell-types owing to data sparsity and should be interpreted with caution (Figure S11). Nonetheless, we identified 1 DEG (CD44 Molecule, *CD44*) in astrocytes to also have differentially accessible peaks linked to it (Figure 2F). Specifically, we found two peaks linked to *CD44* to be significantly less accessible (padj < 0.1 and log2FoldChange < 0) in astrocytes (Figure 2G), one of which overlapped with a known enhancer/promoter region in GeneHancer (GH11J035157) [63]. This observation agreed with the significant downregulation of *CD44* (padj < 0.1 and log_2_FoldChange < 0) in astrocytes (Figure 2G). Furthermore, the less accessible peaks were not differentially accessible in any other cell-type for high- vs low-adversity cases (Figure S12). Finally, the consistent DEG in Exc_L4-6, *SH3GL2* gene, which was predominantly expressed and accessible in excitatory neurons and showed grey matter-specific expression (Figure S13A), had a peak (chr9:17779719-17780219) with significantly higher accessibility (NB analysis) in high-adversity cases as compared to low-adversity ones (Figure S13B & Table S11).

### Dysregulated pathways in Exc_L4-6 and OPC

To clarify the biological consequences of adversity-associated gene dysregulation, we performed gene set enrichment analysis (GSEA) using DEA and gene score-based DAA results, along with multiomics pathway enrichment which combined these two outcomes.

For Exc_L4-6, we found upregulation of various dendrite and dendritic spine-related processes including postsynapse organization, dendrite development and GTPase activity regulation (Figure 3A and Table S12). Similar processes such as regulation of small GTPase activities, dendrite development and actin polymerization [64,65] were also among the top upregulated pathways in high-adversity cases vs controls (Figure S14A), but not in low-adversity cases vs controls (Figure S14B). Similarly, multiomics pathway enrichment analysis revealed two cell projection-related GO terms (cell projection organization and plasma membrane bounded cell projection organization) were significantly enriched (padj < 0.05) in all contrasts (Figure S14C). Together, these findings indicated adversity-associated dysregulation of dendrite and dendritic spine development in Exc_L4-6. Schizophrenia-only analysis also showed disruption of related processes in Exc_L4-6 (Figure S15). Of note, similar changes were among the top pathways in Exc_L3-5 but not in Exc_L2-3 (Figure S16).

**Figure 3:**
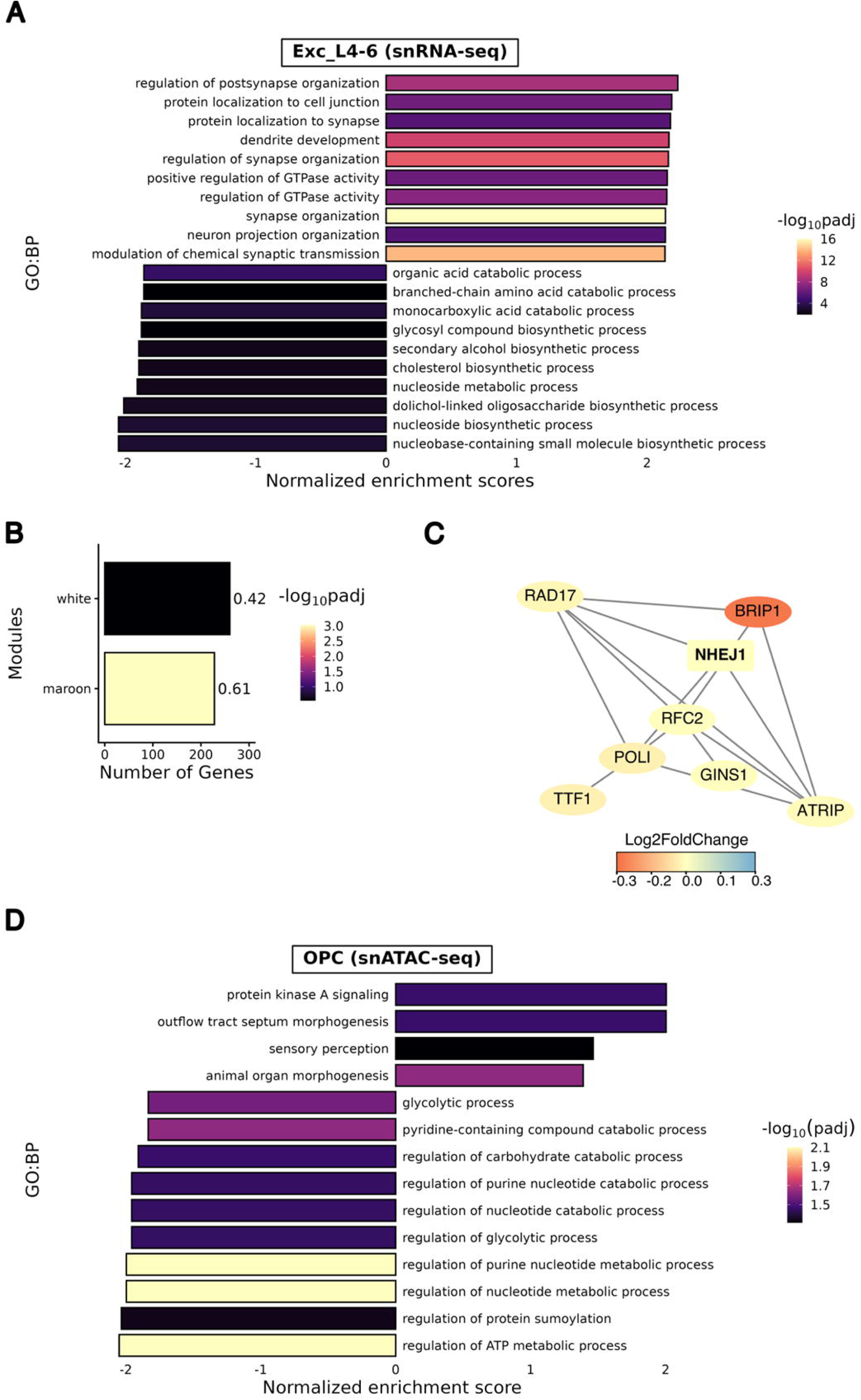
Dysregulated pathways in Exc_L4-6 and OPCs. **(A)** Top 10 upregulated and top 10 downregulated gene ontology (GO) biological processes (BPs) in Exc_L4-6 based on the differential expression analysis results for high- vs low-adversity cases. The normalized enrichment scores are shown in x axis with positive values indicating activation/upregulation and the negative scores representing down-regulation/repression. The enriched terms are being shown in y axis. The colour gradient reflects -log_10_-transformed adjusted p-values (padj). **(B)** Coexpression modules in Exc_L4-6 from weighted gene coexpression network analysis (WGCNA). Only those modules that had Pearson’s correlation coefficients of > 0.4 with the condition of interest (high- and low-adversity cases) are being shown here. The number of genes in the modules are in x axis, the module names are in y axis, the Pearson’s correlation coefficients are written as labels next to the bars, and the colour gradient represents -log_10_-transformed adjusted p-values (padj). **(C)** A protein-protein interaction network (PPIN) identified via clustering analysis of the network from STRING database comprising all protein-coding genes of the maroon co-expression module in Exc_L4-6. The PPIN contained multiple DNA repair-related genes. The colour gradient indicates the log_2_FoldChange values of the genes in Exc_L4-6 from differential expression analysis (high- vs low-adversity cases). The seed protein NHEJ1 is represented with a rectangular box, while all other proteins are being shown as ellipses. **(D)** All upregulated and top 10 downregulated GO BPs in OPC based on gene score-based differential accessibility analysis results for high- vs low-adversity cases. The contents of this plot can describe in the same way as those of (A).

We next assessed if any individual DEG could have significant impact on dendritic spine type and density using the dendritic spine density data measured via Golgi-Cox staining in one of our previous studies [12]. The expression of *SH3GL2* showed significant, negative correlation with stubby spine density/µm in L5 of neurotypical controls (Pearson’s correlation coefficient, R = −0.78; p = 0.03) but significant, positive correlations with the same feature in low-adversity cases (R = 0.9, p = 0.006), whereas high-adversity cases showed similar trend as low-adversity ones but the findings were insignificant (R = 0.33, p = 0.27) (Figure S17A). The sample size was however quite limited (controls = 7, low-adversity cases = 7, high-adversity cases = 13). Both groups had mixtures of donors with various diagnoses (Figure S17B). The schizophrenia-only subset showed the same trend (Figure S17C), but there were not enough samples to explore the other diagnoses separately to establish the observations as transdiagnostic impacts of adversity. Similar but non-significant correlations were seen for Exc_L3-5 and L5, but not Exc_L2-3 and L2/3 (Table S13).

As dendrite and dendritic spine development are complex processes requiring involvement of both neurons and glial cells [66], we performed GSEA for glia (Figure S18). We noted dysregulation of relevant processes in astrocytes (Figure S18A), oligodendrocytes (Figure S18B) and microglia (Figures S18C, D).

Among the downregulated processes in Exc_L4-6, nucleoside biosynthesis (GO:BP term) (Figure 3A) and multiple DNA repair pathways (Reactome) (Figure S19A & Table S14) were noteworthy. All 13 common leading-edge genes across the top six downregulated DNA repair Reactome pathways had log_2_FoldChange < 0 in Exc_L4-6, with RAD9-HUS1-RAD1 Interacting Nuclear Orphan 1 (*RHNO1*) being the only statistically significant result (Figure S19B). Weighted gene coexpression network analysis (WGCNA) identified an adversity-associated coexpression module (maroon) with strong, positive correlation (Pearson’s correlation coefficient > 0.6) with the biological condition (high- and low-adversity cases) (Figure 3B), but not with any other covariates such as age, sex, PMI, RIN and batch (Figure S19C). Via clustering analysis of a STRING [67] PPIN comprising the protein-coding genes of maroon (Table S15), we identified a cluster of eight proteins (Figure 3C), which were involved in nucleotide metabolism and/or DNA repair (Figure S19D). The batch-corrected expressions of BRCA1 Interacting DNA Helicase 1 (*BRIP1*), the gene with the lowest log_2_FoldChange within the cluster from maroon (Figure 3C), and *RHNO1*, the significantly downregulated DNA repair gene, showed similar expressions in high-adversity cases and controls, but overexpression in low-adversity cases (Figure S19E). These trends existed for cases with and without schizophrenia (Figure S19F). Collectively, the adversity-associated gene dysregulation may impact dendrite development, dendritic morphogenesis and DNA repair in Exc_L4-6.

As for OPC, which showed the highest number (81) of DAGs for high- vs low-adversity cases (Figure 2D) and the highest number (20) of DEGs for high-adversity cases vs controls (Figure S5A) among all cell-types, we observed the upregulation of protein kinase A signalling based on DAA results (snATAC-seq data) (Figure 3D & Table S16), as well as that of ErbB, thyroid and WNT signalling pathways based on the DEA results (snRNA-seq data) (Figure S20A), in high- vs low-adversity cases. These dysregulations may affect OPC proliferation and differentiation [68,69]. Through differential abundance analysis, we found non-negative changes in the abundance of OPC with reference to other cell-types for high- vs low-adversity cases, indicating its higher abundance compared to others (Figure S20B & Table S17), and these effects were mostly credible (Figure S20C). Among the affected biological processes in OPC, we also observed adversity-associated downregulation of its metabolic processes such as ATP metabolism and glycolysis (Figure 3D), and cholesterol biosynthesis (Figure S20D). Multiomics pathway enrichment showed that isoprenoid biosynthesis, among other processes, was affected in OPCs (Figure S20E) which, together with abnormal cholesterol metabolism, may impact oligodendrocyte development and myelination [70]. Schizophrenia-only analysis captured significant upregulation of protein kinase A (Figure S21A) and estrogen signalling (Figure S21B). Hence, schizophrenia may be driving some of the observed alterations, but not all of them. Together, these findings may indicate the adversity-associated energy starvation and disruption of OPC proliferation/differentiation with implications for myelination.

### Regulation of differentially expressed genes in Exc_L4-6

Among the adversity-impacted cell-types, we delineated disruption of gene regulation in Exc_L4-6 as it had higher nuclei and sample feature counts than OPC (Figure 1C & Figures S2C,D). Specifically, we investigated the regulatory patterns of all DEGs for high- vs low-adversity cases in Exc_L4-6 by leveraging transcription factor (TF)-binding motif enrichment analysis and gene regulatory network (GRN) inference (Figure 4). We first identified the TF-binding motifs significantly enriched (p < 0.05) in the peaks linked to the DEGs (Table S18) and then detected active regulons via GRN inference. We found that two TFs (FOS Like 2 AP-1 Transcription Factor Subunit, *FOSL2* and Zinc Finger Protein 354C, *ZNF354C*) with binding motifs linked to upregulated genes and three TFs (Signal Transducer And Activator Of Transcription 1, *STAT1*; D-Box Binding PAR BZIP Transcription Factor, *DBP* and POU Class 2 Homeobox 2, *POU2F2*) with motifs linked to downregulated ones overlapped with TFs driving regulons in Exc_L4-6 (Figure 4A). Comparison of the area under the curve (AUC) values for the regulons activated by these 5 TFs across the psychiatric cases revealed *FOSL2* to have significantly higher (padj < 0.001) AUCs, and *STAT1* and *DBP* to have significantly lower (padj < 0.001) AUCs in high-adversity cases (Figure 4B and Table S19).

**Figure 4:**
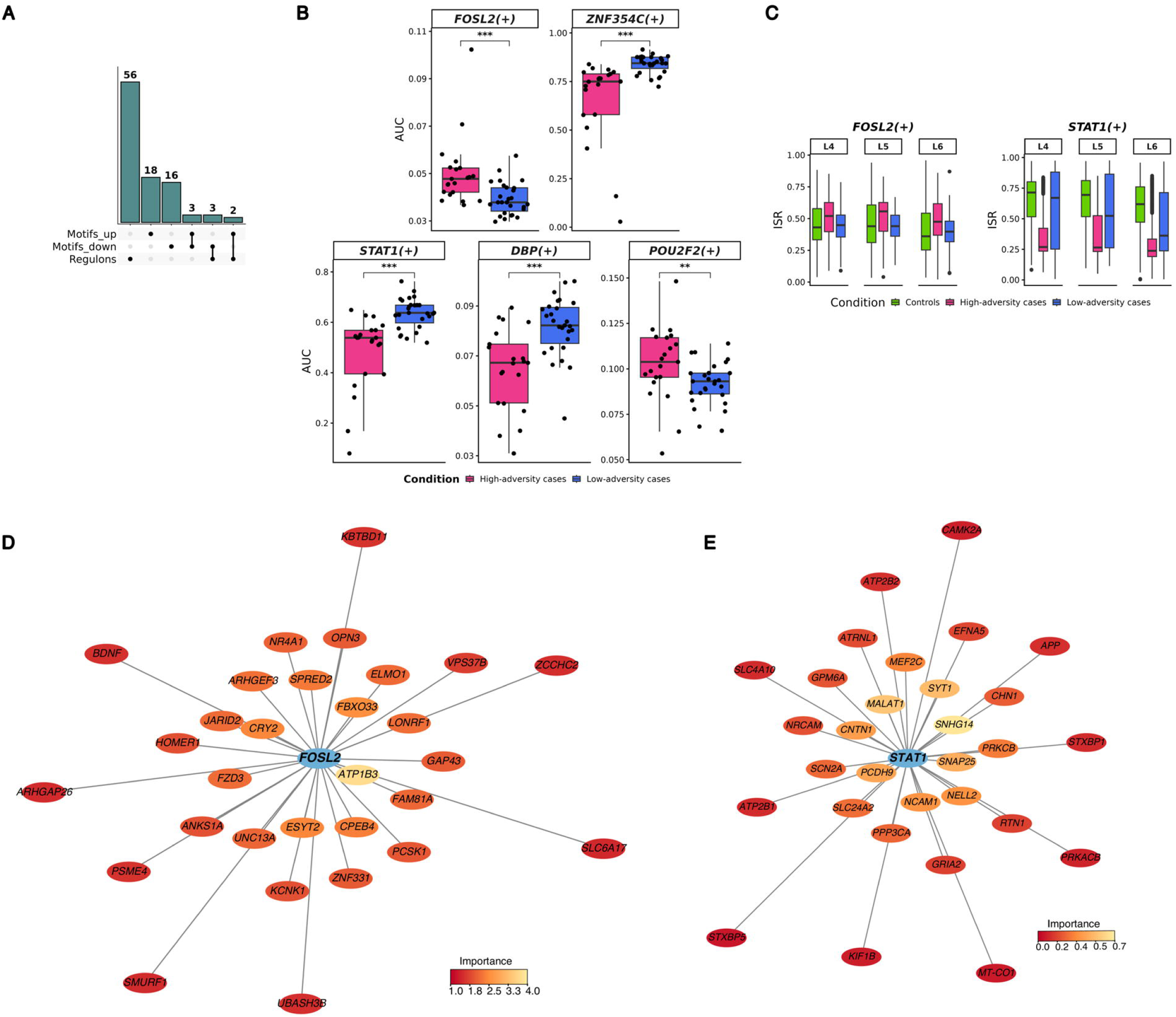
Regulation of differentially expressed genes in Exc_L4-6. **(A)** An upset plot showing the intersections of transcription factors (TFs) with enriched binding motifs in peaks linked to differentially expressed genes or driving regulons in Exc_L4-6 of high- and low-adversity cases. **(B)** Boxplots depicting mean area under the curve (AUC) values (y axis) for the 5 regulons (in 5 subpanels) that overlapped with motifs in peaks linked to DEGs in high- and low-adversity cases (x axis). Each black point shows AUC value for a single donor. The upper and lower subpanels contain motifs linked to up- and down-regulated DEGs, respectively. The plus signs within parentheses denote that the TF activates the regulon. The mean AUCs for each regulon were compared between the conditions using Wilcoxon test, followed by p value adjustments using Benjamini-Hochberg (BH) method. **padj < 0.01, ***padj < 0.001 **(C)** Boxplots showing intracellular signalling regulation (ISR) scores (y axis) for *FOSL2(+)* and *STAT1(+)* (in different subpanels) across the three conditions (x axis) in spRNA-seq dataset. These two regulons showed consistent activation/repression patterns in high- vs low-adversity cases across the omics layers. **(D-E)** Transcription factors *FOSL2* **(D)** and *STAT1* **(E)** (shown in blue), along with top 30 of their target genes each, based on the target genes’ importance scores (depicted using colour gradients) which represent the strength of the regulatory relationship and are shown using a colour gradient here. Target genes with higher importance were placed closer to their transcription factors in these illustrations.

Given that the higher AUCs are indicative of increased activity of the regulon, the interpretations for the regulatory roles of *FOSL2*, *STAT1* and *DBP* would be more straightforward when both motif enrichment and GRN inference results are considered together. We thus focused on these three TFs, and using our spRNA-seq data, we quantified their intracellular signalling regulation (ISR) scores [62], which is a measure of receptor-involved regulon activities, across the cortical layers (Figures 4C & S22). Although we could not perform any statistical analysis to measure the significance of the difference across the groups due to limited number of subjects, the higher ISR values of *FOSL2* and the lower values of *STAT1*-activated regulons in high-adversity cases (Figure 4C) would be concordant with our previously described results from single-nucleus modalities. Therefore, we further explored the genes activated by these TFs in our snRNA-seq dataset, which comprised more subjects than spRNA-seq dataset, and found a number of genes implicated in psychiatric disorders and stress responses (Figures 4D & 4E, and Tables S20 & S21). These will be discussed further in the Discussion section.

### Cell-cell communication inference using snRNA-seq data

Thus far, our findings point towards adversity-related dendritic spine remodelling in excitatory neurons and disruption of OPC proliferation/differentiation. As both processes require involvement of multiple cell-types [71,72], we anticipated adversity-associated interruption of cell-cell interactions. To explore this hypothesis, we performed cell-cell communication inference (CCCI) using a modified workflow of multiomics factor analysis (MOFA), which decomposes ligand-receptor interactions into factors to capture cell-cell communication patterns.

The MOFA framework requires the users to specify the number of factors. Initially, we explored 15 factors fitted linear models to their scores to compare high- and low-adversity cases while accounting for other covariates. Amongst these, factor 6 had a raw p value of < 0.05 (Figure S23A) and median R^2^ value of > 3 (Figure S23B), captured cell-type-specific communication patterns dominated by astrocytes as sources (Figure S23C) and were not impacted by batch effects (Figure S23D). The factors beyond factor 8 hardly captured any variances in cell-cell communications (Figure S23B).

We then performed the CCCI analysis three more times by setting the factor number to 8, 9 and 10. After adjusting for the covariates, at least one factor per analysis had significantly lower scores (padj < 0.05) in high- vs low-adversity cases (Figures 5A & S23E). When more than one factor had significant difference, we selected the one that explained higher variance. All the selected factors captured cell-cell communications dominated by astrocytes, followed by OPCs, as sources (Figure 5B). Enrichment analysis of ligand-receptor pairs involved revealed that VEGF, among other pathways, was broadly implicated in Astrocytes-Exc_L4-6 interactions, as well as communications between Astrocytes and OPC (Figure 5C). These factors were not affected by batch effects (Kruskal-Wallis, p > 0.05) (Figure S23F), and their median scores were lower in high-adversity cases with both schizophrenia and other diagnoses (Figure S23G). Together, these findings may denote adversity-associated declines in Astrocytes’ communications with Exc_L4-6 and OPC, with implications for VEGF signalling pathway.

**Figure 5:**
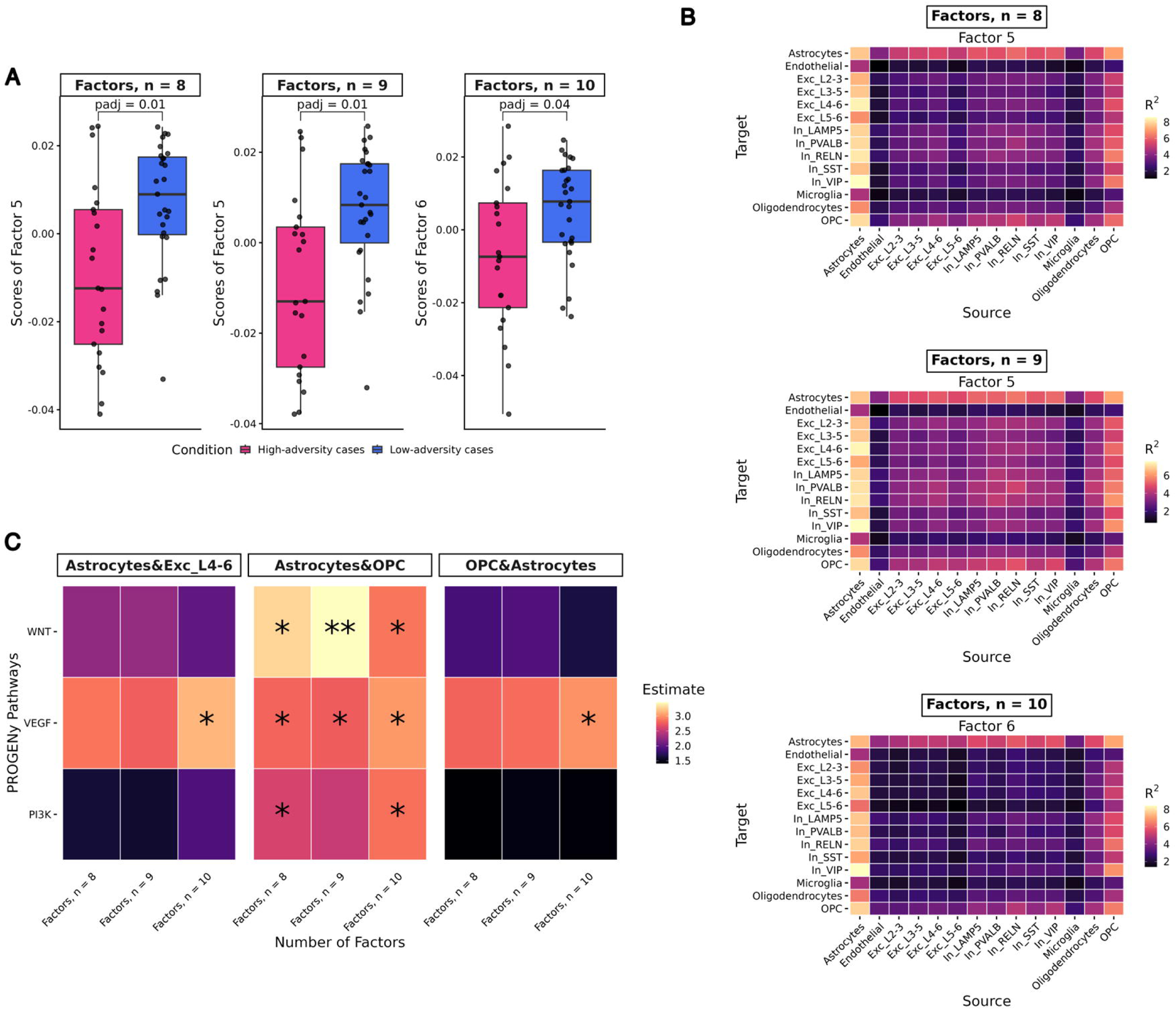
Cell-cell communication inference using snRNA-seq data. **(A)** Boxplots showing the scores of the factors (y axis) that significantly differed between high- and low-adversity cases (x axis). Factor score for each donor is being displayed as a single point. P values were derived by fitting linear models to the factor scores to account for technical and biological covariates of interest and adjusted p values (padj) were obtained via Benjamini-Hochberg (BH) method. Individual subpanel represents the results from different rounds of analyses that specified different number of factors to capture cell-cell communication patterns. Each of the illustrated factors had mean R^2^ of > 3. **(B)** Heatmaps showing the cell-cell communication patterns captured by the factors with significantly different scores between the conditions across the analyses and predefined different numbers of factors, with different factors in different subpanels. The x and y axes contain the source and target cells, respectively. The colour gradient represents the R^2^ values indicating the percentage of variations in the source-target cell communication captured by that factor. **(C)** PROGENy pathways (y axis) implicated in the cell-cell communications of interest across the rounds of analyses involving different numbers of factors (x axis). For each analysis, only the results for the factors with significantly different scores between the conditions are being shown. The colour gradient indicates estimates from multivariate linear models fitted to the ligand-receptor loadings for the source-target cell pairs. The stars indicate statistical significance (***padj < 0.001, **0.001 ≤ padj < 0.01, *0.01 ≤ padj < 0.05). Each subpanel shows pathways associated with one source-target cell pair.

### Deconvolution of spRNA-seq data

Dysregulation of DNA repair in Exc_L4-6 and proliferation/differentiation of OPCs may cause altered abundances of these cell-types in high-adversity cases. To test this hypothesis, we leveraged our spRNA-seq data and deconvoluted it with our snRNA-seq data. The spatial distributions of the cell-types, such as the layer-specific distributions of excitatory neurons and localization of oligodendrocytes to white matter, agreed with existing knowledge (Figure 6A) [27,59].

**Figure 6:**
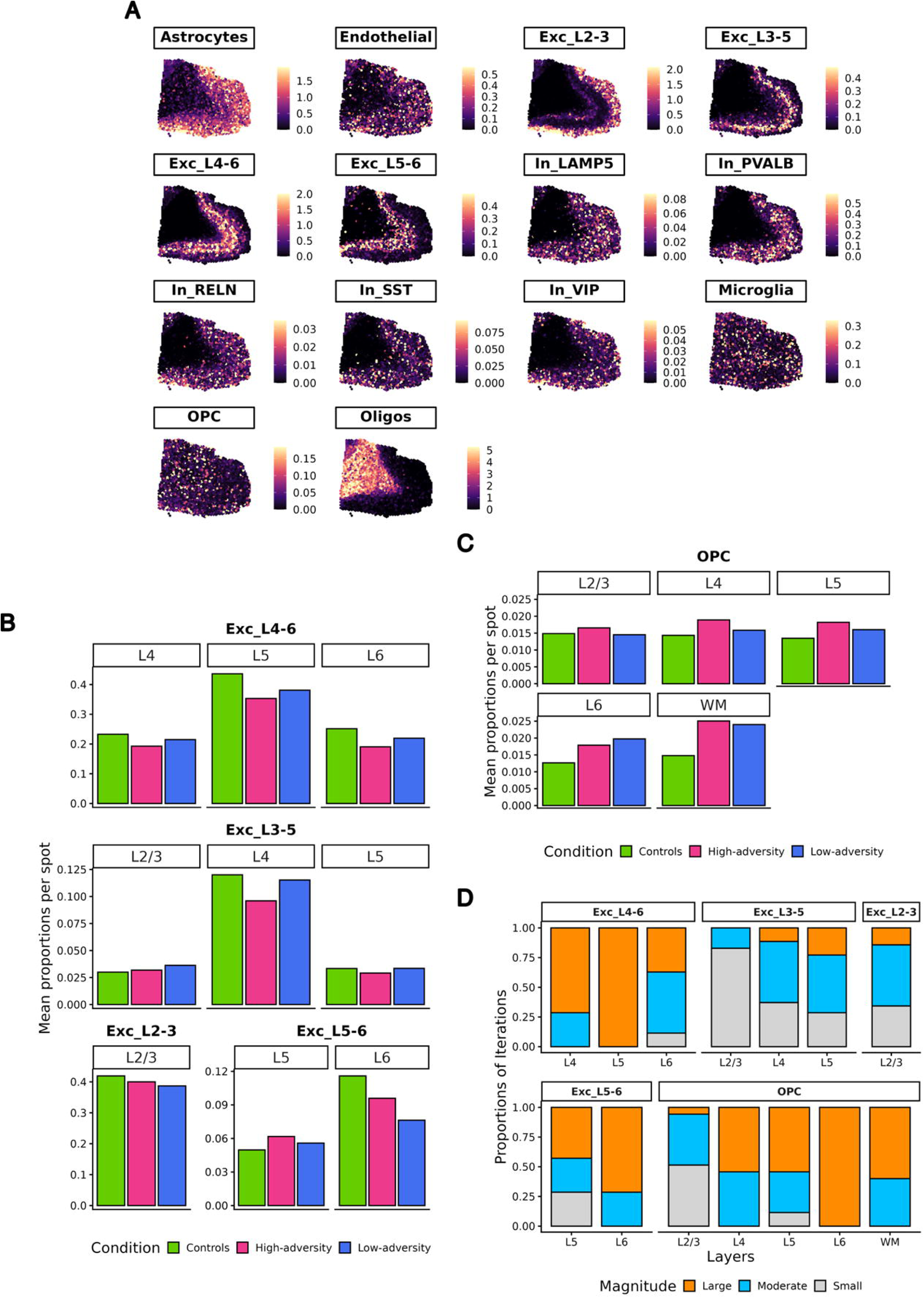
Deconvolution of spRNA-seq data. **(A)** Deconvolution of spRNA-seq data using snRNA-seq data. The spatial mappings for 14 cell-types are being shown in 14 different subpanels, and the colour gradients represent 5% quantile of the posterior distribution of the cell abundance. **(B)** Mean proportions (y axis) of excitatory neurons per spot across the conditions (x axis) within the cortical layers where they reside. 5% quantile of the posterior distribution was used for calculating the cell proportions per spot. Each subpanel contains the values for an excitatory neuronal subtype. **(C)** Mean proportions of OPC per spot across the cortical layers. The contents can be described in the same way as (B). **(D)** The magnitudes of the Wilcoxon effect sizes to compare differences in mean cell abundance per spot between high-adversity cases and controls. These conditions were chosen as they had sample sizes of > 2 (n = 7 and n = 4, respectively) in spRNA-seq dataset. The analysis was done iteratively. In each iteration, 4 out of 7 high-adversity cases were selected and compared against 4 controls. The control group did not have any outliers. All possible combinations of 4 out of 7 high-adversity cases (35 combinations in total) were considered. Magnitudes, represented by different fill colours, were divided into three classes (small: < 0.3, moderate: ≥ 0.3 and < 0.5, and large: ≥ 0.5). The x and y axes display the distributions of different classes of magnitudes across the cortical layers and iterations, respectively. Each subpanel contains an individual cell type/subtype.

We then examined the mean proportions of excitatory neuronal subtypes and OPCs among the conditions across the layers where they were predominantly mapped. Overall lower mean proportions of Exc_L3-5 and Exc_L4-6 were observed in high-adversity cases compared with both controls and low-adversity cases (Figure 6B). Additionally, higher mean per-spot proportions of OPC in high-adversity cases compared to the other two conditions were observed in most of the cortical layers, except L6 (Figure 6C).

As there were only two low-adversity cases in spRNA-seq dataset, we next compared all possible combinations of four out of seven high-adversity cases to four controls and estimated the Wilcoxon effect sizes, with the magnitude of the effect size indicating the immensity of the differences (Figure 6D). Notably, all effect sizes for Exc_L4-6 in L5 and OPC in L6 were large, suggesting reduced Exc_L4-6 but increased OPC abundances in high-adversity cases.

Collectively, these findings were consistent with our hypothesis regarding altered neuronal and OPC abundances. We thus connected adversity-associated molecular changes in specific cell-types to their abundances across cortical layers.

## Discussion

The aim of this study was to identify the molecular processes in OFC, a brain region highly susceptible to stress [11], that may distinguish high-adversity psychiatric cases from low-adversity cases. We employed a spatially resolved single-nucleus multiomics approach to examine the adversity-associated molecular alterations across different cell-types and cortical layers of the OFC (Figure 1). We primarily made comparisons between high- and low-adversity cases to identify any differences and then separately compared these two groups with neurotypical controls to help contextualize these findings, especially by determining the directions of the changes. Additionally, we demonstrated that major adversity-related changes at the gene, cell-cell communication and cellular abundance levels remained consistent across diagnoses, and Schizophrenia, the major diagnosis in our cohort, alone could not capture all altered pathways. Thus, our data indicated substantial transdiagnostic impacts of adversity on deeper layer excitatory neurons (Exc_L4-6) and oligodendrocyte precursor cells (OPCs). By combining single-nucleus multimodal and spatial transcriptomic data, we correlated gene and pathway dysregulations, as well as cell-cell communication disruptions, involving these cell-types, to changes in their abundances across the cortical layers.

### Dendritic spine remodelling in Exc_L4-6

Our study showed several converging lines of evidence indicating dysregulation of dendrite and dendritic spine development in high-adversity cases, which were especially pronounced in Exc_L4-6.

First, we found upregulation (Figure 2C) and higher accessibility (Figure S13B) of *SH3GL2* in high-adversity cases, which is concordant with this gene’s association with suicidal ideation [73] and the strong correlation between stress and suicidal behaviour [74]. Functionally, *SH3GL2* is highly expressed in the brain [75] and encodes endophilin A1, which acts as an effector of calmodulin and a regulator of actin polymerisation, among other functions, to promote activity-dependent spine enlargement [76,77]. We observed strong negative correlation between *SH3GL2* expression in Exc_L4-6 and L5 stubby spine density in controls but strong positive correlations in low-adversity cases, while no significant correlation was detected in high-adversity cases (Figure S17A). Notably, stubby spines differ from mature mushroom spines by their neck widths, with the stubby spines having wider necks that restrict the duration of heightened calcium transients at the synapse [78], possibly leading to the modulation of dendritic morphogenesis by influencing actin polymerization [79]. Our findings may thus be indicative of differences in *SH3GL2*’s involvements in spine remodelling based on psychiatric diagnosis and adversity exposure.

Second, we observed upregulation of multiple dendritic spine-related processes, especially small GTPase activity and actin polymerization (Figures 3A & S14). Actin filaments provide the main foundations for spine morphogenesis [80] and GTPases, such as Rho and Ras family GTPases, play considerable roles in regulating both spine growth and spine retractions [81].

Third, at the gene regulatory level, we uncovered adversity-associated higher activity of *FOSL2-*regulated genes and lower activity of *STAT1-*regulated genes in Exc_L4-6 (Figures 4B & 4C). Many of the *FOSL2* target genes identified in our analysis including Extended Synaptotagmin 2 (*ESYT2*), Cryptochrome Circadian Regulator 2 (*CRY2*), Homer Scaffold Protein 1 (*HOMER1*) and Brain Derived Neurotrophic Factor (*BDNF*) promote dendritic spine formation and maturation [82–85], consistent with a pro-spinogenic role of the *FOSL2(+)* regulon. In contrast, our identified *STAT1* targets have mixed effects on dendritic structure with Metastasis Associated Lung Adenocarcinoma Transcript 1 (*MALAT1*) being associated with reduced dendritic length and spine density [86], whereas Synaptosome Associated Protein 25 (*SNAP25*), Myocyte Enhancer Factor 2C (*MEF2C*) and Protocadherin 9 (*PCDH9*) support spine formation and dendritic morphogenesis [87–89]. Intriguingly, in a previous study, knockdown of the stress-responsive DNA demethylase TET3 in mouse nucleus accumbens reduced expression of *FOSL2* regulon genes *HOMER1* and *BDNF* while increasing *STAT1* expression, implying environmental stress-associated dysregulation of the target *FOSL2* and *STAT1* target genes in the opposite directions [90]. Together, these findings raise the possibility of coordinated, bidirectional dysregulation of *FOSL2* and *STAT1* target genes in Exc_L4-6 as response to adversity.

Finally, we demonstrated the glial involvement in adversity-associated dendrite and dendritic spine remodelling in Exc_L4-6 in two ways: (1) via GSEA, we found upregulation of dendrite and postsynapse-related processes in astrocytes and oligodendrocytes, respectively (Figures S18A, B). In microglia, we observed coordinated downregulation of dendritic spine-related gene expression (Figure S18C) but higher accessibility of dendrite-related genes (Figure S18D). The roles played by astrocytes and microglia in synapse organization, dendrite development and spine morphogenesis is well-known [91]. (2) Cell-cell communication inference revealed interruptions of astrocytes-Exc_L4-6 interactions (Figures 5B), which implicated VEGF signalling pathway (Figure 5C). This could impact spine development [92], neuroprotection [93] and glutamate-mediated calcium signalling [94].

Previous studies reported dendrite and dendritic spine remodelling in schizophrenia, bipolar disorder and depression [95–97] in both superficial and deeper cortical layers. Additionally, rodent and human post-mortem brain studies have both reported that stressful experiences may have variable effects on dendrite and spine morphologies in different subregions of the OFC depending on the timing, duration, severity and types of the stressors [11,98,99]. These studies consistently reported stress-associated reductions in dendritic spine density especially in the deeper layer of OFC [11,99,100] along with increased apical dendrite arborisation [98]. Aligning these reports with our findings implies a compensatory response by Exc_L4-6 to adversity-induced dendritic spine loss, which may be undermined by declines in glial support. Additionally, molecular signatures of dendritic remodelling were present in Exc_L4-6 and glial cells alike.

### Disruption of neuroprotection and DNA damage repair in Exc_L4-6

Interruption of Exc_L4-6 and Astrocytes interactions may cause reduced neuroprotection by astrocytes, as Astrocytes can respond to neuronal damages by protecting neurons from further injury [101]. Of note, previous postmortem and animal studies consistently reported decreased neuronal density in cortex of psychiatric cases, especially in layers 3c and 5 [102–104].

One of the mechanisms of neuronal loss is increased DNA damage and impaired DNA repair [105], which are hallmarks of chronic stress-associated accelerated biological aging [106]. Previously, transcriptomic signatures of accelerated biological aging were reported in the psychiatric patients from our cohort regardless of their history of adversity exposure [26]. Although the study showed the reduced DNA repair capacity of Exc_L4-6 in the OFC of psychiatric patients, this phenomenon was not thoroughly explored and its association with adversity exposure was not investigated either [26].

In the current study, we noted downregulation of cholesterol biosynthesis, nucleotide biosynthesis, branched chain amino acid metabolism and DNA repair pathways in Exc_L4-6 (Figures 3A & S19A). In addition, we identified adversity associated co-expression of several DNA repair and nucleotide metabolism genes (Figures 3C & S19C). Impairment of cholesterol homeostasis, branched chain amino acid metabolism, nucleotide biosynthesis and DNA damage repair can have severe consequences for terminally differentiated neurons and may result in neurodegeneration [107–110].

At the gene level, *RHNO1,* which is involved in DNA damage repair [111] and DNA replication stress response [112] was significantly downregulated (log_2_FoldChange ∼ −0.3) only in Exc_L4-6 (Figure S19B and Table S3). Another gene *BRIP1,* which encodes a DNA helicase that participates in homologous recombination repair of DNA double-strand breaks [113], was a part of the DNA repair-related coexpression module (Figure 3C) and had a similar log_2_FoldChange value (with padj = 0.146). The expressions of *RHNO1* and *BRIP1* generally were higher in low-adversity cases compared to both controls and high-adversity cases but were similar in the latter two conditions (Figure S19E), which was probably transdiagnostic (Figure S19F). In a previous study, *BRIP1* was downregulated in schizophrenia patients with high polygenic risk scores but its expression did not significantly differ between controls and high polygenic risk scores [114,115]. Lastly, our spRNA-seq data demonstrated lower Exc_L4-6 abundance in deeper layers in high-adversity cases, but similar trend was not observed for Exc_L2-3 in superficial layers (Figure 6D). Considering our findings in the context of prior reports, we propose that Exc_L4-6 in high-adversity cases may have reduced potential to deal with adversity-induced increases in DNA damage, which may lead to a decline in the abundance of this cell-type.

### Impairment of OPC proliferation, differentiation and metabolism

Our analysis revealed marked impact of high adversity on chromatin accessibility (Figure 2D) and gene expression (Figure S5A) in OPC, which may affect its proliferation, differentiation and energy metabolism.

We first noted molecular signatures of dysregulated OPC proliferation and differentiation. Among the genes with reduced accessibility in high-adversity cases, Protein Phosphatase 1 Regulatory Inhibitor Subunit 14B (*PPP1R14B*) and GIT ArfGAP 1 (*GIT1*) promote OPC lineage progression and differentiation [116,117]. Amidst the upregulated pathways, protein kinase A, ErbB, estrogen, thyroid and WNT signalling pathways may have various context-dependent roles in OPC’s cell division and differentiation into mature myelinating oligodendroglia [69,118–121]. At the cell-cell communication level, interruptions of astrocytes-OPC interactions implicating WNT, PI3K and VEGF signalling pathways (Figure 5C) may influence OPC survival, homeostasis, proliferation and differentiation [119,122,123]. Especially, WNT signalling may have negative impact on OPC differentiation [124]. Finally, our differential abundance analysis of snRNA-seq data (Figures S20B,C) and deconvolution of spRNA-seq data (Figures 6C,D) delineated higher OPC abundance in high-adversity cases. Although there have been inconsistent OPC-related results from studies on stress and psychopathology due to the heterogeneity of OPC subpopulations and stressors [125], a preclinical study reported early life adversity-associated increase in the number of newly formed OPCs and decrease in OPC differentiation [124], which would be consistent with our findings.

Additionally, we observed widespread downregulation of OPC metabolic processes, including ATP metabolism, glycolysis (Figure 3D), cholesterol biosynthesis (Figure S20D) and isoprenoid biosynthesis (Figure S20E) which may affect the biology of this highly dynamic cell-type with high metabolic rates and energy demands, severely impacting its potential for differentiation [126,127]. Remarkably, we found upregulation of several immune-related processes in OPC including cytokine production (Figures S20D,E). Our results were in alignment with earlier reports of stress-associated elevation of an immune subpopulation belonging to the oligodendroglial lineage [128,129].

Taken together, our observations suggested adversity-associated increase in OPC numbers possibly caused by an imbalance between OPC proliferation and differentiation-related pathways, along with disruptions of OPC energy metabolism and elevation of immune responses.

### *CD44* downregulation in astrocytes

Among our other findings, the reduced expression and accessibility of *CD44* in astrocytes of high-adversity cases were noteworthy (Figure 2G). *CD44* is associated with reactive astrocytes [130] and increased susceptibility to stress-induced anxiety-like behaviour was reported in *CD44* knock-out mice [131]. Moreover, it was downregulated in BA9 and BA24 of suicide victims [132]. Lastly, this adhesion molecule may regulate astrocyte-neuron communications and dendritic spine numbers [133], which nicely relates its downregulation to our findings regarding dendritic spine morphogenesis and astrocytes-Exc_L4-6 communications.

## Concluding remarks

Overall, we identified genes and pathways impacted by high adversity, located them in specific cell-types and identified cortical layers where some of these changes might occur. The strength of our study lies in its high-resolution data from multiple omics layers and focus on adversity which is still underexplored in psychiatry. Our findings suggested that several major adversity-associated changes may not be diagnosis-specific but may rather be shared among multiple diagnoses. Based on our findings, we formulated multiple hypotheses that can be tested in future studies.

## Limitations and future directions

A limitation of the current study is that we did not have enough donors to investigate sex-specific molecular changes while accounting for batch effects, or to adjust for the effects of medication and suicide. A further limitation is that diagnosis was not modelled as a covariate, so a residual contribution of diagnostic mix to the adversity-associated signatures cannot be fully excluded, even though we included analyses that considered high-adversity cases with and without schizophrenia separately. Additionally, we could not fully explore changes in Exc_L3-5 and Exc_L5-6 due to their lower nuclei and feature counts in single-nucleus datasets, despite the indications that they were often similarly impacted as Exc_L4-6. Moreover, our oligodendroglia cell populations were not sampled adequately across various stages of their progression to facilitate pseudotime analysis (data not shown). Finally, our study captured a static snapshot of highly dynamic processes such as dendritic spine morphogenesis, DNA repair and OPC proliferation/differentiation.

Future post-mortem studies could further validate the cell-type-specific gene dysregulation reported in this study by measuring their DNA accessibility, RNA and protein levels using more targeted approaches and examine whether these changes are cortical region-specific or shared across multiple regions.

## Resource Availability

### Lead contact

Requests for further information and resources should be directed to the lead contact, Dr. Natalie Matosin.

### Materials availability

This study did not generate new unique reagents.

### Data and code availability

Single-nucleus datasets are available at GEO (accession number snRNA-seq: GSE254569, accession number snATAC-seq: GSE256207). Spatial transcriptomic data will be made available prior to publication. All code for data analysis and figure generation will be made available at https://github.com/MINDS-Neuro-Lab/OFC_multiomics and archived with a DOI on Zenodo prior to publication.

## Acknowledgements

The study was funded by The University of Sydney (Sydney Horizon Fellowship), the Rebecca L Cooper Medical Research Foundation (Project Grant and Al & Val Rosenstrauss Fellowship), the Brain and Behaviour Research Foundation (NARSAD Grant) and the Alexander von Humboldt Foundation (Humboldt Fellowship) awarded to N.M. We thank the donors for consenting to donate their brains to research and the staff at the NSW Brain Tissue Resource Centre for their assistance with accessing this tissue. The NSW Brain Tissue Resource Centre is supported by the National Institute on Alcohol Abuse and Alcoholism of the National Institutes of Health under Award Number R28AA012725 and the Faculty of Medicine and Health, University of Sydney. We thank Prof Elisabeth B Binder and Dr Anna S Fröhlich for generating the single-nucleus data, and for their helpful feedback and support with the project.

## Author Contributions

N.M. conceived and planned the study, acquired funding and was custodian of the postmortem tissues. N.M., J.K.A. and L.O. jointly supervised T.A. J.K.A. provided analysis and bioinformatics expertise. L.O. provided expertise in molecular neurobiology. N.G. preprocessed the single-nucleus datasets. D.K. and A.R.C. generated the spatial transcriptomic datasets and processed the raw data. T.A. performed all downstream analyses of the single-nucleus data and all analyses of the spatial transcriptomic data, prepared the visualisations and wrote the manuscript. All authors reviewed and approved the final version of the manuscript.

## Declaration of generative AI and AI-assisted technologies in the manuscript preparation process

T.A. used Gemini and Claude for code review and polishing as well as writing a few functions, utilised Perplexity Pro for literature survey and made use of Microsoft Copilot and Gemini to rewrite some sentences. All AI-generated information was manually inspected and critically reviewed.

