## Supplementary material for "Adversity-linked cell-type-specific molecular changes in the orbitofrontal cortex in major psychiatric disorders": DocumentS1_Methods_S1-S3

### Methods S1: snRNA-seq and snATAC-seq data generation and preprocessing

#### Generation of snRNA-seq and snATAC-seq datasets

Nuclei extraction and sequencing were performed using our established protocol [1]. In brief, nuclei were isolated from ~50 mg of BA11 tissue homogenized with dounce homogenization in 1 ml nucleus extraction buffer. The homogenate was then purified over a 1.8 ml of sucrose cushion by ultracentrifugation. The resulting pellet was resuspended in a PBS-based buffer containing 1% BSA and RNase inhibitors. snRNA-seq and snATAC-seq libraries were then prepared using the Chromium Next GEM Single Cell 3′ Kit v3.1 with the same donor in the same batch for both modalities, aiming for a recovery of 10,000 nuclei per donor. Final libraries were pooled equimolarly, treated with Illumina Free Adapter Blocking Reagent, and sequenced on an Illumina NovaSeq 6000 platform (Illumina, San Diego, California, USA).

#### Preprocessing and cell-type annotation of snRNA-seq and snATAC-seq data

Alignment, preprocessing and cell-type annotation of the snRNA-seq and snATAC-seq datasets were performed as part of two of our previous studies [1,2]. Raw snRNA-seq and snATAC-seq data were respectively processed by cellranger count v6.0.1 [3] and cellranger-atac count v2.0.0 [4] to align the reads to reference genome (genome build GRCh38, Ensembl 98) and create the count matrices.

For snRNA-seq data, reads were downsampled to the 75% quantile corresponding to 14,786 reads per cell using DropletUtils v1.12.2 [5]. Nuclei with low read counts (< 500), low gene counts (< 300) and high mitochondrial gene counts (> 15%) were removed using Scanpy v1.7.1 [6]. Doublet removal and normalization were performed with DoubletDetection v3.0 [7] and sctransform v0.3.2 [8], respectively. Steps involved in dimensionality reduction, including highly variable gene (HVG) selection, principal component analysis (PCA) and uniform manifold approximation and projection (UMAP), followed by Leiden clustering (resolution 1.0) were done using Scanpy v1.7.1 [6]. Four donors were removed for having > 50% nuclei within a single cluster and one was removed for having overall low-quality including low RNA integrity number (RIN), making the total number of retained donors 86. For cell-type annotation, cell-type labels were transferred from a well-annotated dataset of the Allen Brain Map covering six distinct human cortical regions (Human Multiple Cortical Areas, https://portal.brain-map.org/atlases-and-data/rnaseq/human-multiple-cortical-areas-smart-seq) using scarches v0.4.0 [9], followed by fine-tuning with the same canonical marker genes as previously described [1]. Multiple subpopulations of the same cell-type (three for Exc_L4-6, two each for Exc_L5-6, In_PVALB and astrocytes) were aggregated within the same cluster resulting in a total of one cluster each for Exc_L4-6, Exc_L5-6, In_PVALB and astrocytes to increase nuclei counts for our adversity-stratified analysis.

Further processing of snATAC-seq data was done in ArchR v1.0.2 [10]. Nuclei with transcription start site (TSS) score < 4, unique fragment number of < 1000 or > 100,000 and ArchR-inferred doublets with a filter ratio of 2.5 were removed. Dimensionality reduction was done using iterative latent semantic indexing (iLSI) and the data was projected in UMAP space.

Clustering was done using Louvain algorithm via FindCluster function of Seurat v4.0.4 [11] at a resolution of 1. Two low-quality donors, one coinciding with the low-RIN-value donor for snRNA-seq data, were removed and 89 donors were retained. Next, gene score matrix was obtained using ArchR based on chromatin accessibility pattern 100 kb upstream and 100 kb downstream of a gene, with the signal weighted by distance to gene [10], and was used to align snATAC-seq nuclei with snRNA-seq ones leveraging the FindTransferAnchors function of Seurat via a parallelized interface in ArchR. Cell-type annotation was done based on similarity with annotated snRNA-seq nuclei and fine-tuned with the same marker genes used for snRNA-seq. Although endothelial cells could not be refined with marker gene scores, they were annotated as thus due to their formation of a distinct cluster and unambiguous cell-type assignment during label transfer. Like snRNA-seq annotation, multiple subpopulations of cell-types were aggregated within the same cluster to aid our analysis.

#### Methods S2: Differential analyses

##### Covariate selection for differential expression analysis

Genes with at least 10 counts in at least 90% of the samples were retained. The count data was then normalised using the variance stabilising transformation in DESeq2 v1.50.2. [12]. Principal component analysis (PCA) was then performed. Significant correlations were observed between one of the principal components (PCs) and continuous variables such as RIN, PMI, brain_pH and age. Library preparation batch (lib_batch) was found to be another important confounder using canonical correlation analysis (CCA). Sex, a widely known confounder, was also included. Next, donor x gene count matrices were generated for all cell-types separately.

##### Schizophrenia-only analysis

After filtering out neurotypical controls, along with MDD, BD and SCA patients, and making sure that all selected library batches had both high- and low-adversity cases, 27 donors including 12 high-adversity cases (9 males and 3 females) and 15 low-adversity cases (9 males and 6 females) were retained in snRNA-seq dataset. After the same filtering process, snATAC-seq dataset contained 23 donors, with 11 high-adversity cases (9 males and 2 females) and 12 low-adversity cases (7 males and 5 females). The differential expression and gene score-based differential accessibility analyses were performed for all annotated cell-types in the same way as described in the *Materials and Methods* section. However, PC_noise could not be calculated and outlier removal was not performed due to small sample sizes. For each cell-type, Spearman’s rank correlation coefficient $\rho$ was calculated for the $\log_2$FoldChanges from transdiagnostic (*i.e.*, the original high- vs low-adversity cases incorporating all psychiatric diagnoses) and schizophrenia-only approaches. GSEA was performed in exactly the same way as described in the *Materials and Methods* section.

##### Analysis involving cases without Schizophrenia

After making sure that all library preparation batches contained donors from both conditions being compared, there were not enough donors left to perform the differential expression and differential accessibility analyses while accounting for all selected covariates. So, we did more targeted analyses to determine if the observed changes were also occurring in cases without Schizophrenia.

For snRNA-seq data, we removed the effects of RIN, PMI, age, brain pH, sex and library preparation batches from the pseudobulk counts from donors with all diagnoses while preserving the effects of the biological condition (*i.e.*, high-adversity cases and low-adversity cases) using the removeBatchEffects function from limma [13]. The corrected counts for the genes of interest were then extracted and visualized separately for cases with and without Schizophrenia. Wilcoxon effect sizes were estimated using rstatix package [14]. However, the aim of this analysis was just to show whether the changes in gene expressions for high- vs low-adversity cases showed similar trends across the diagnoses, and it should not be treated as a substitute for differential gene expression analysis.

For snATAC-seq data, gene scores for diagnoses other than schizophrenia were extracted. Lowly accessible genes (those with gene scores of < 0.1 in > 25% of the donors) were removed and $log_2$FoldChange values were calculated as described in the Methods section. Spearman’s correlation coefficients between these log2FoldChange values and those from the transdiagnostic analyses were then computed.

#### Methods S3: Spatial transcriptomic data

##### Spatial transcriptomic dataset generation

The spRNA-seq dataset was prepared following our previous protocol [15]. Briefly, 10 μm thick fresh frozen OFC (BA11) sections containing all cortical layers were mounted onto Visium (10x Genomics) spatial transcriptomics slides’ (6 x 6 mm) capture areas in a cryostat. Next, the mounted tissue sections were fixed in methanol at -20º C for 30 minutes. The sections were then sequentially incubated in hematoxylin (7 minutes), bluing buffer (2 minutes) and eosin (1 minute). Stained tissue sections were imaged using a Leica SP8 microscope (Wetzlar, Germany, objective: HC PL APO 10x/0.40 CS2). Tissues were then permeabilised and sequencing libraries were prepared as per the manufacturer’s protocol. Libraries were pooled and sequencing was done in a single run across 4 lanes on a NovaSeq 6000 sequencing platform. The estimated library size was > 115,000 read pairs per spot. A total of 48,154 spots (2,645-4,422 per slide) across 13 samples (7 controls, 2 low-adversity cases and 4 high-adversity cases) were sequenced (Supplementary table 1). The mean UMI per spot was 109,893 (range: 67,462-165,669). Space Ranger v2.1.0 (10x Genomics) was used to process and align the reads to a reference genome (genome build GRCh38, Ensembl 98) using the ‘count’ pipeline. 90% of the UMIs were confidently mapped to genome.
