## Supplementary material for "Adversity-linked cell-type-specific molecular changes in the orbitofrontal cortex in major psychiatric disorders": DocumentS2_Figures_S1-S23

### Supplemental Information

Figures S1-S23

#### Adversity-linked cell-type-specific molecular changes in the orbitofrontal cortex in major psychiatric disorders


Tamim Ahsan, Dominic Kaul, Amber Curry, Nathalie Gerstner, Lezanne Ooi, Janine Knauer-Arloth, Natalie Matosin

#### A. Donor counts across batches

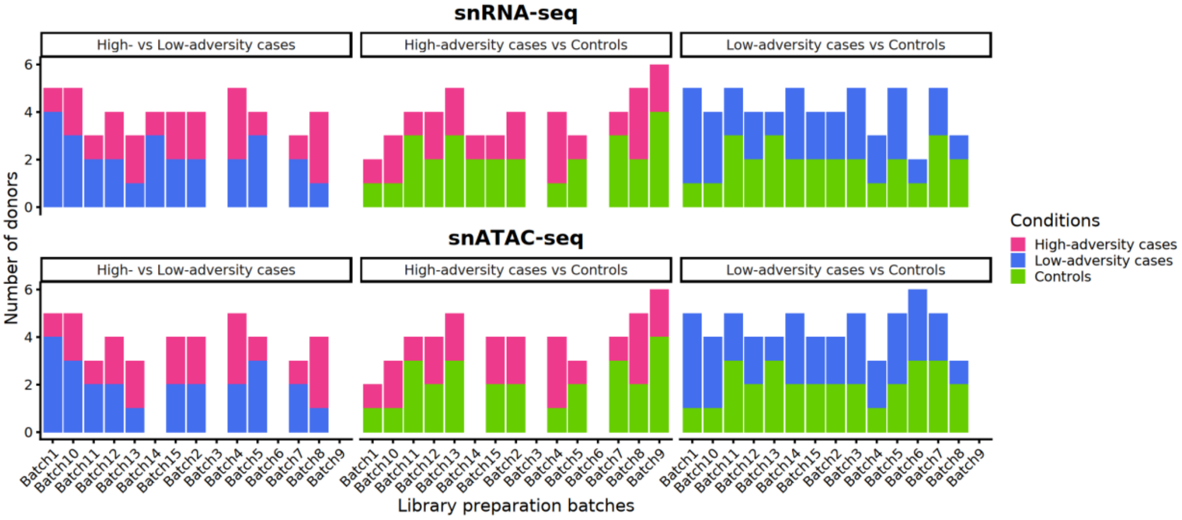


#### B. Percentage of psychiatric cases across contrasts in snRNA-seq

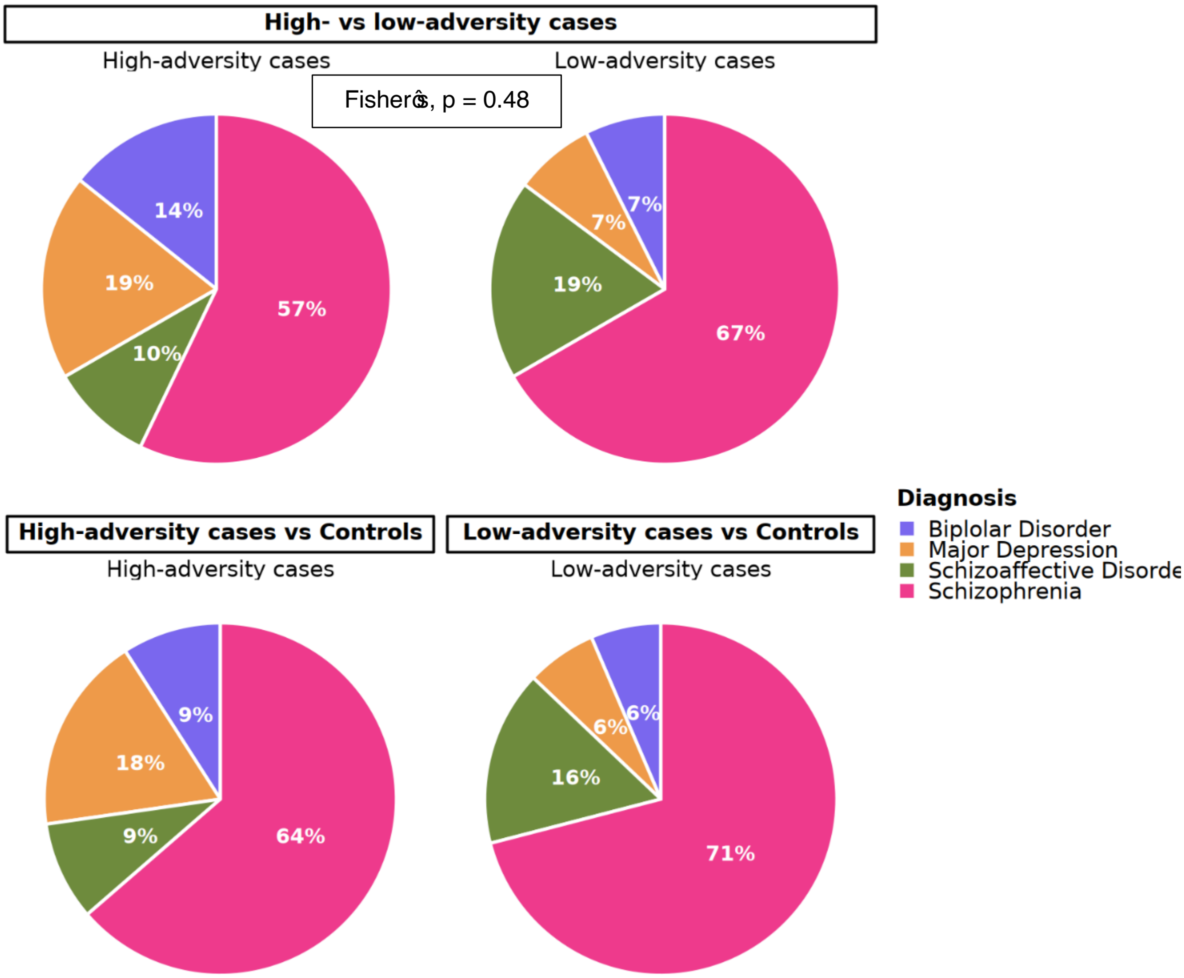

**C. Percentage of psychiatric cases across contrasts in snATAC-seq**

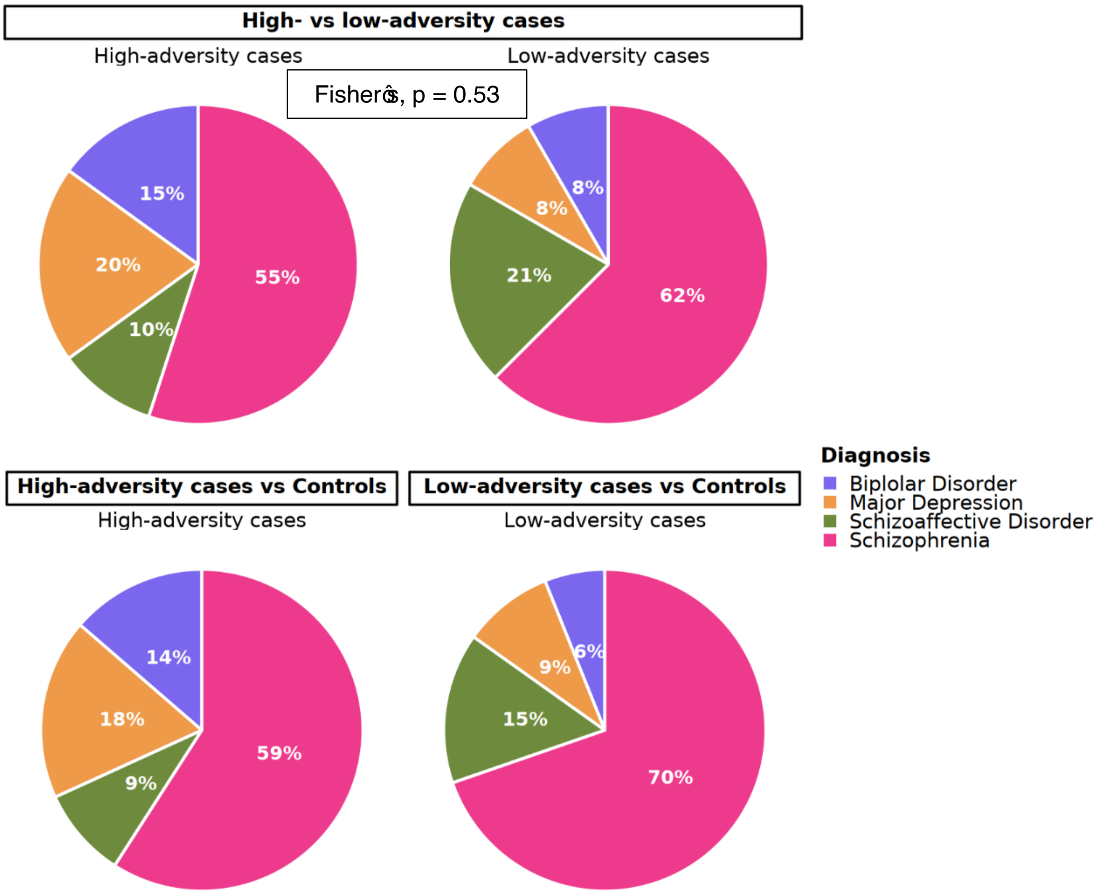

#### D. Comparison of covariates across the contrasts in snRNA-seq

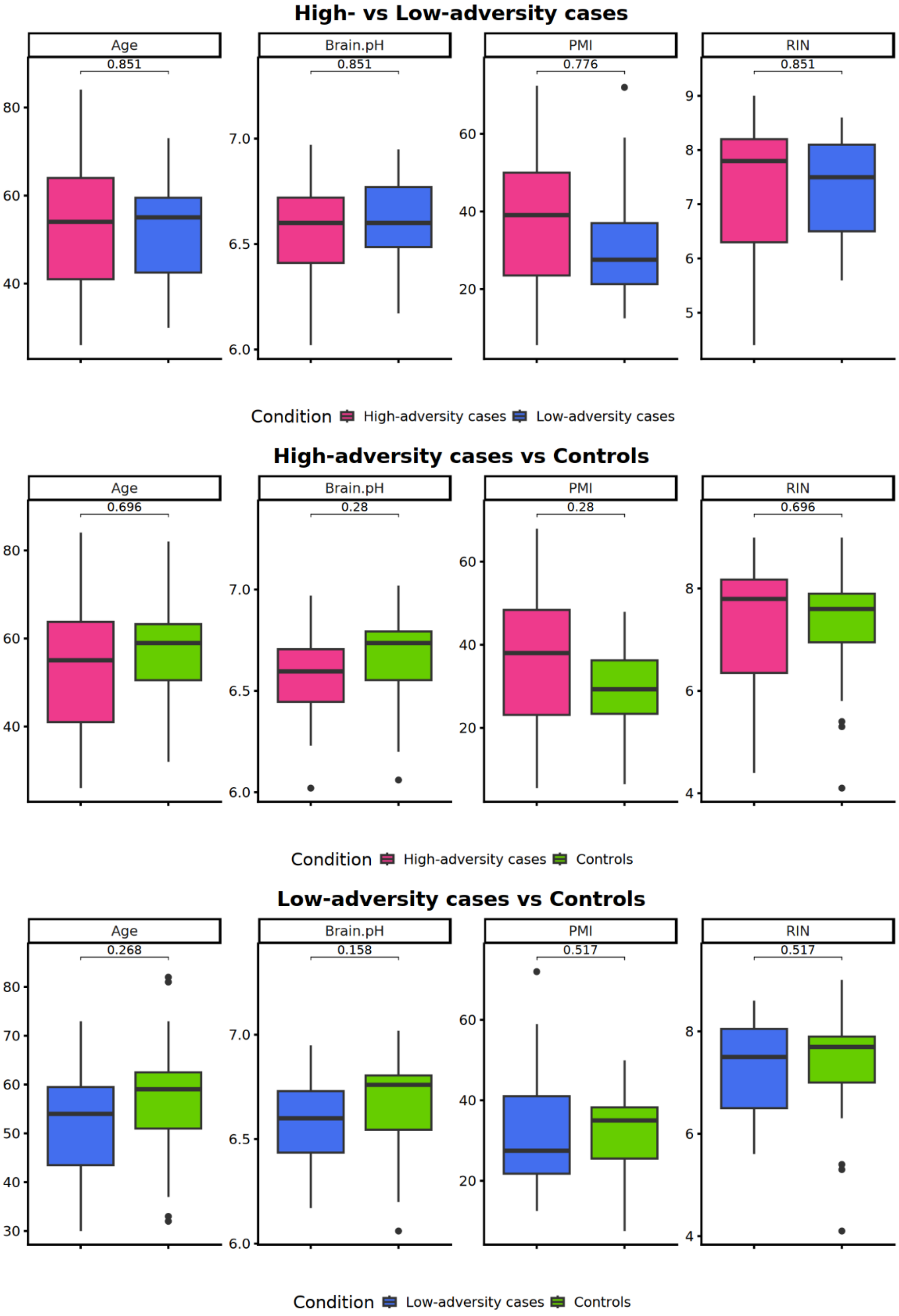

#### E. Comparison of covariates across the contrasts in snATAC-seq

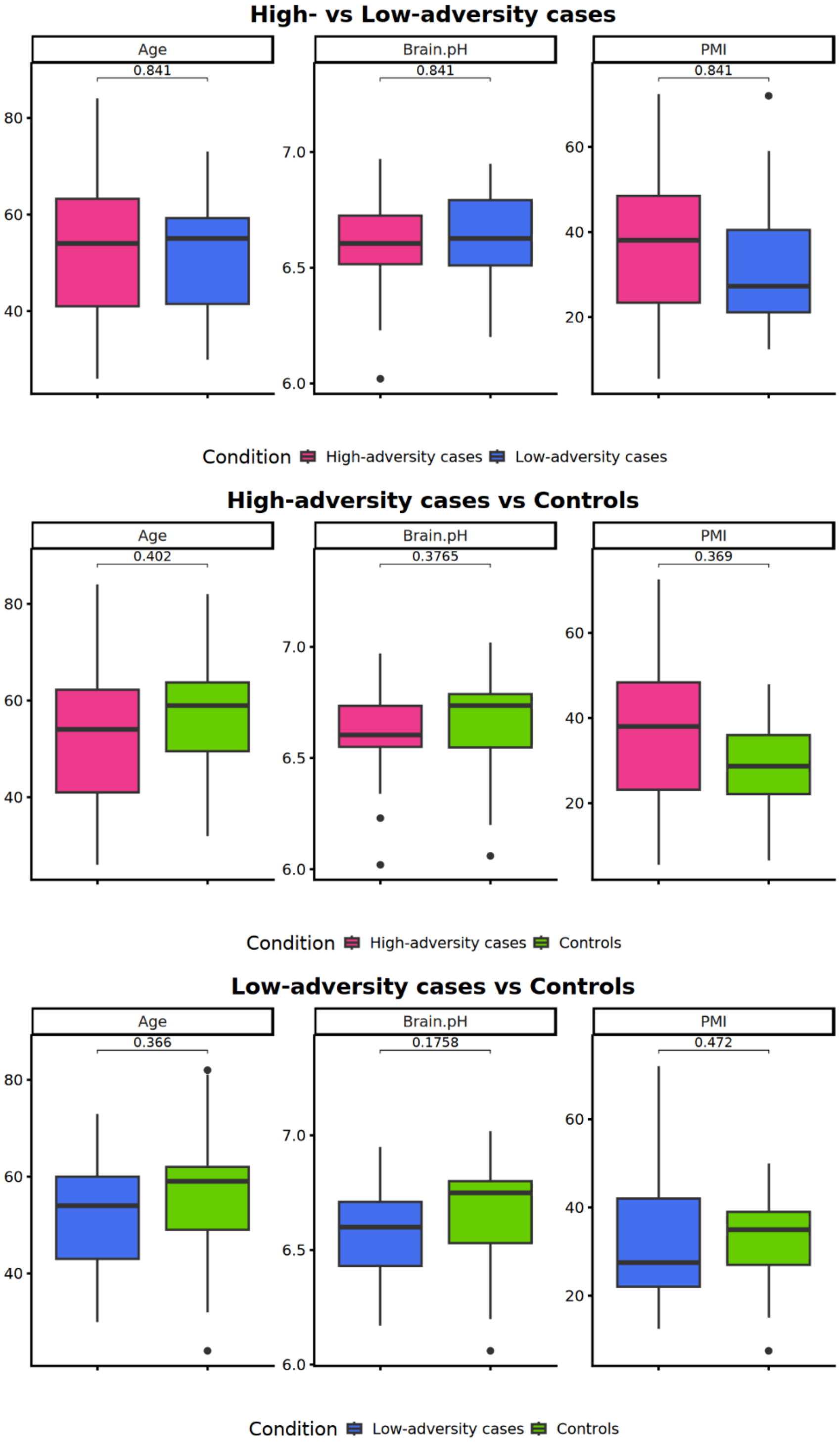



**Figure S1: Distributions of donors, along with biological and technical covariates, in single-nucleus datasets.**

**(A)** Number of donors per condition for each batch across the contrasts in snRNA-seq and snATAC-seq datasets. Each batch included into the analysis had donors from both conditions.

**(B)** Percentage of subjects with different diagnoses of psychiatric disorders across the contrasts in snRNA-seq dataset. The p value from the Fisher’s test ($p > 0.05$) indicated that the distribution of psychiatric diagnoses did not differ between the conditions.

**(C)** Percentage of subjects with different diagnoses of psychiatric disorders across the contrasts in snATAC-seq dataset. The p value from the Fisher’s test ($p > 0.5$) indicated that the distribution of psychiatric diagnoses did not significanlty differ between the conditions.

**(D)** Distribution of continuous covariate values in each condition across the contrasts for snRNA-seq dataset. The comparisons were made using Wilcoxon Rank Sum test and p values were adjusted using the Benjamini-Hochberg (BH) method. None of the covariates significantly differed (padj > 0.05) between the conditions.

**(E)** Distribution of continuous covariate values in each condition across the contrasts for snATAC-seq dataset. The comparisons were made using Wilcoxon Rank Sum test and p values were adjusted using the Benjamini-Hochberg (BH) method. None of the covariates significantly differed (padj > 0.05) between the conditions.

**A. Cell-type proportions in snRNA-seq dataset**

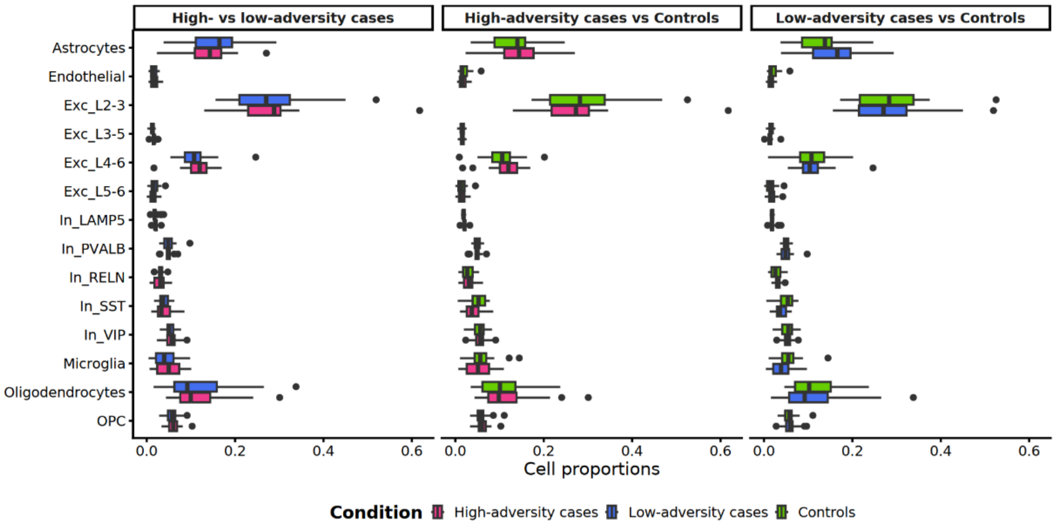


**B. Cell-type proportions in snATAC-seq dataset**

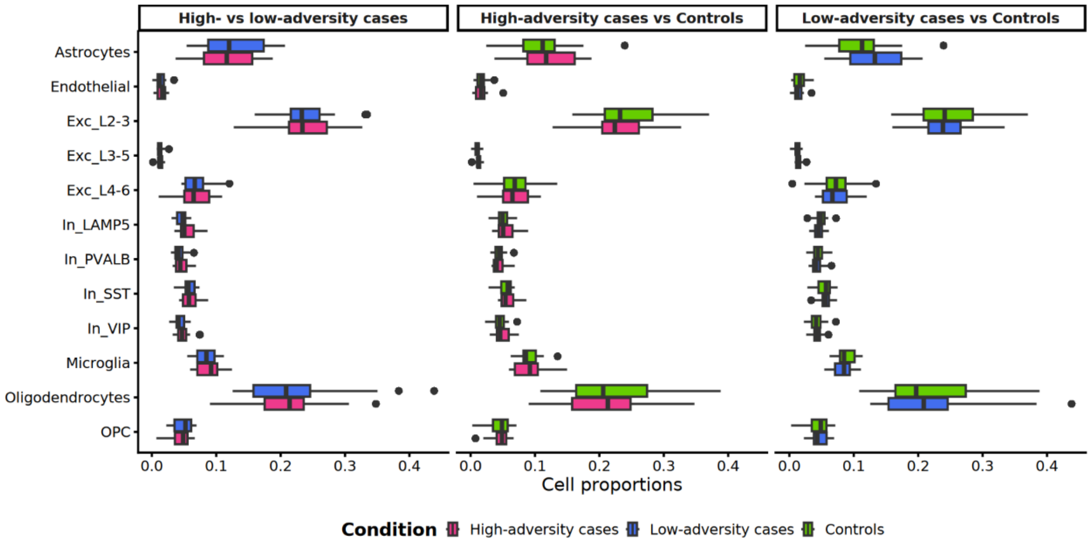

**C. Feature sampling in snRNA-seq dataset**

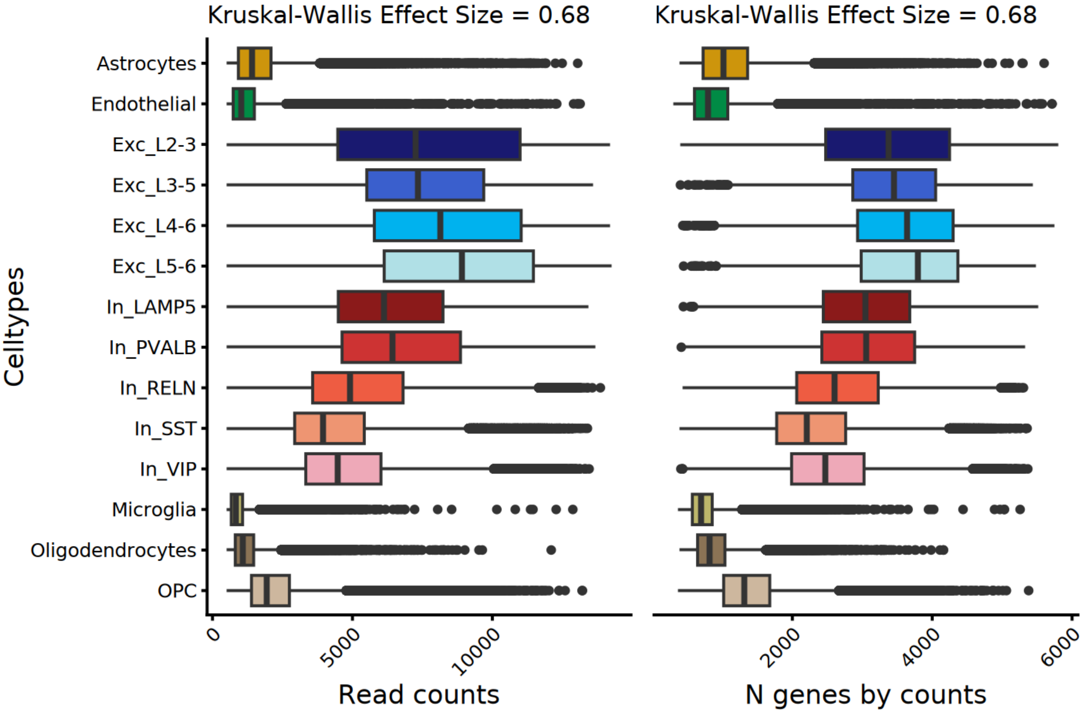


**D. Feature sampling in snATAC-seq dataset**

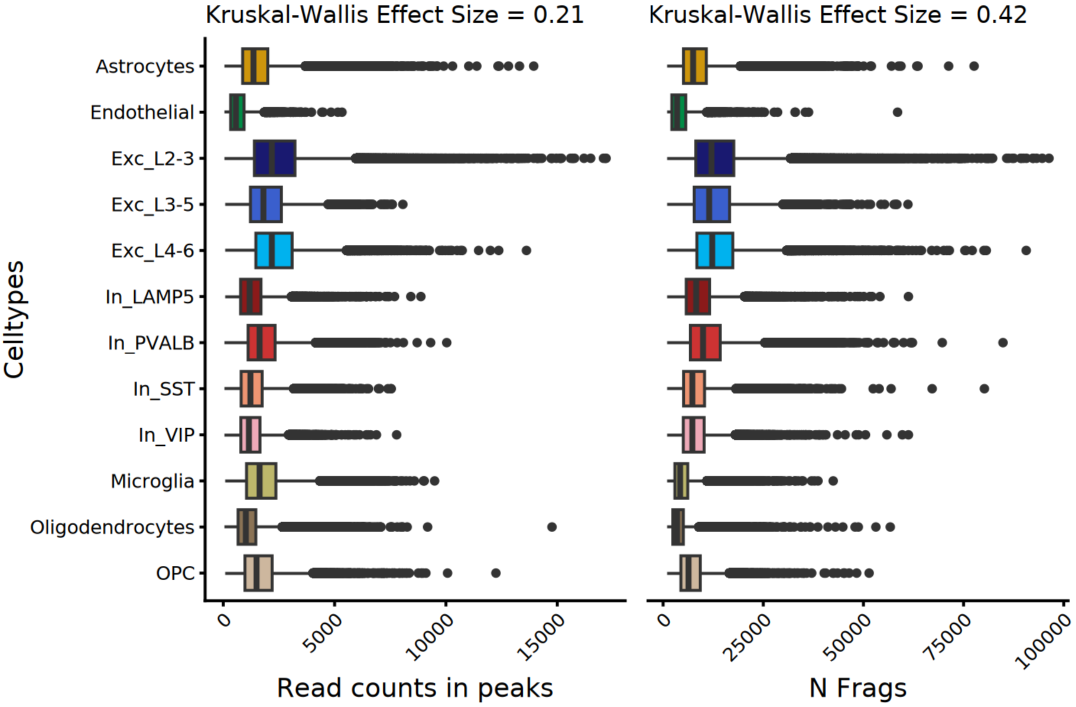


**Figure S2: Cell-type proportions and feature sampling across the single-nucleus datasets.**
**(A)** Proportions of the identified cell types in each condition and contrast for snRNA-seq data. None of Wilcoxon effect sizes for comparison between conditions in each contrast for each cell-type was large.

**(B)** Proportions of the identified cell types in each condition and contrast for snATAC-seq data. None of Wilcoxon effect sizes for comparison between conditions in each contrast for each cell-type was large.

**(C)** Distributions of raw read counts and number of genes with at least 1 count across the cell-types from all retained donors in snRNA-seq dataset. The Kruskal-Wallis effect sizes were estimated using rstatix package in R using default parameters. The magnitudes of the effect sizes were large ($\geq 0.14$), indicating significant differences in feature sampling across the cell-types.

**(D)** Distributions of read counts in peaks and number of fragements across the cell-types from all retained donors in snATAC-seq dataset. The Kruskal-Wallis effect sizes were estimated using rstatix package in R using default parameters. The magnitudes of the effect sizes were large ($\geq 0.14$), indicating significant differences in feature sampling across the cell-types.

**A. Spatial domains (cortical layers) across the donors**

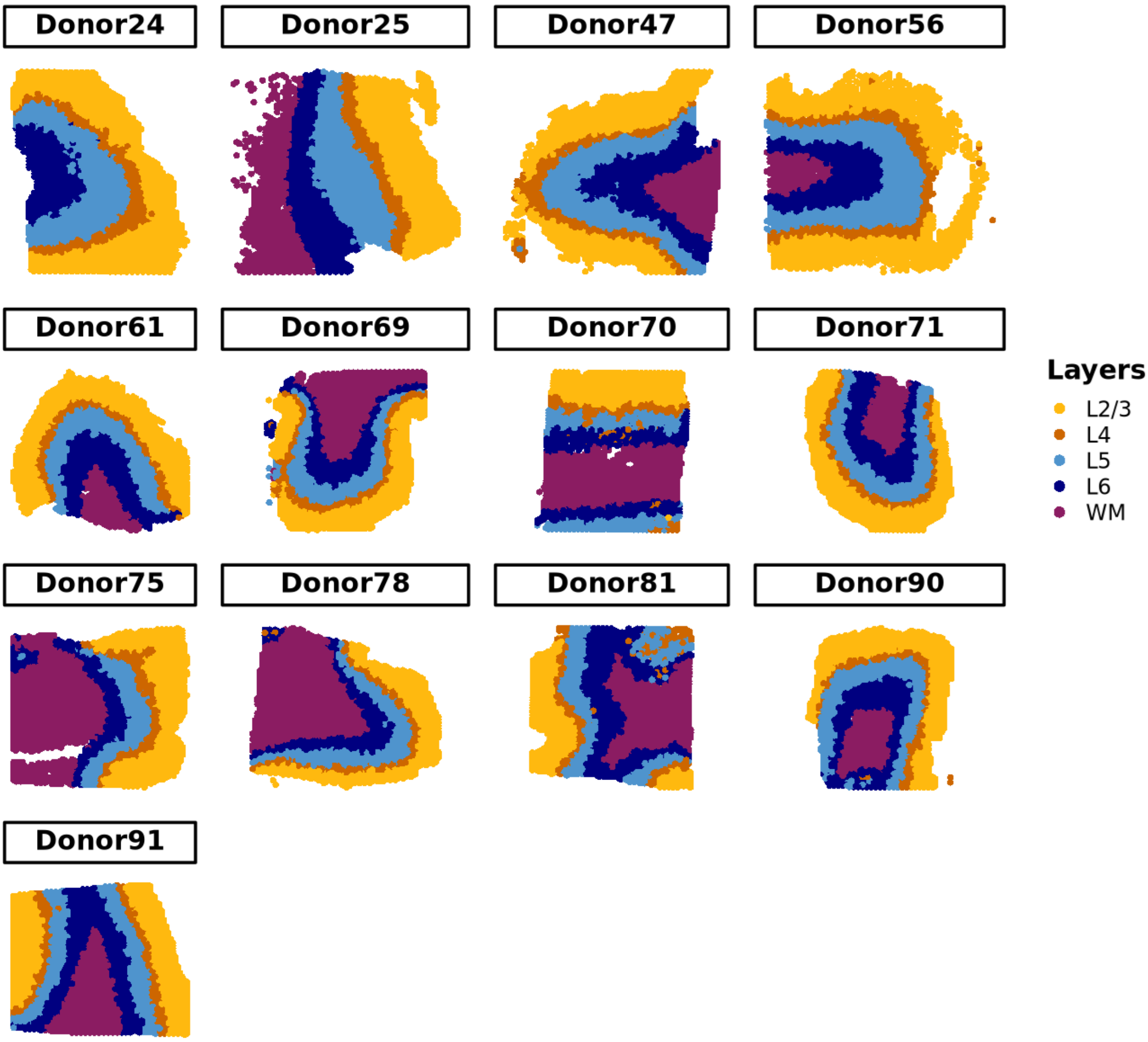

**B. Proportions of spots across the cortical layers and white matter in different conditions**

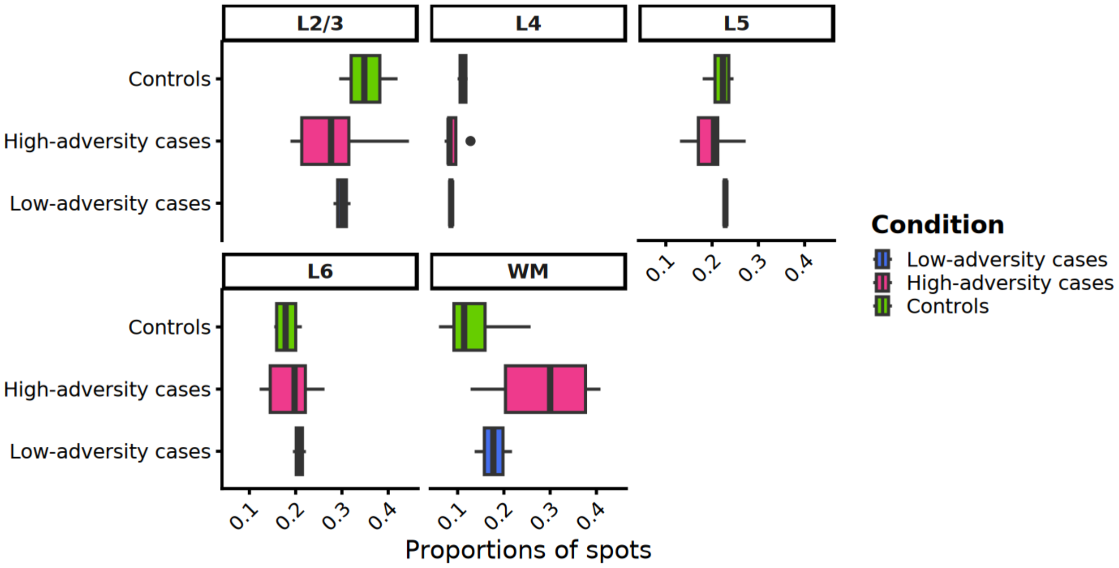


**Figure S3: Spatial domain identification.**

**(A)** Computationally detected spatial domains, i.e. cortical layers in the 13 tissue sections from 13 subjects in spRNA-seq dataset.

**(B)** Proportions of spots across the layers and conditions. As low-adversity cases had low sample sizes (donors, n = 2), Kruskal-Wallis effect sizes are not being reported. Instead, Wilcoxon effect sizes were estimated using rstatix (not shown on figure) to compared the spot proportions between controls and high-adversity cases. Layer 4 (L4) and white matter (WM) had large effect sizes (> 0.5). Layer 2/3 (L2/3) had moderate effect size (0.45) and the rest had small effect sizes (< 0.3). Whether these differences have biological relevance or are simply results of random sampling would be hard to infer from this small sample size.

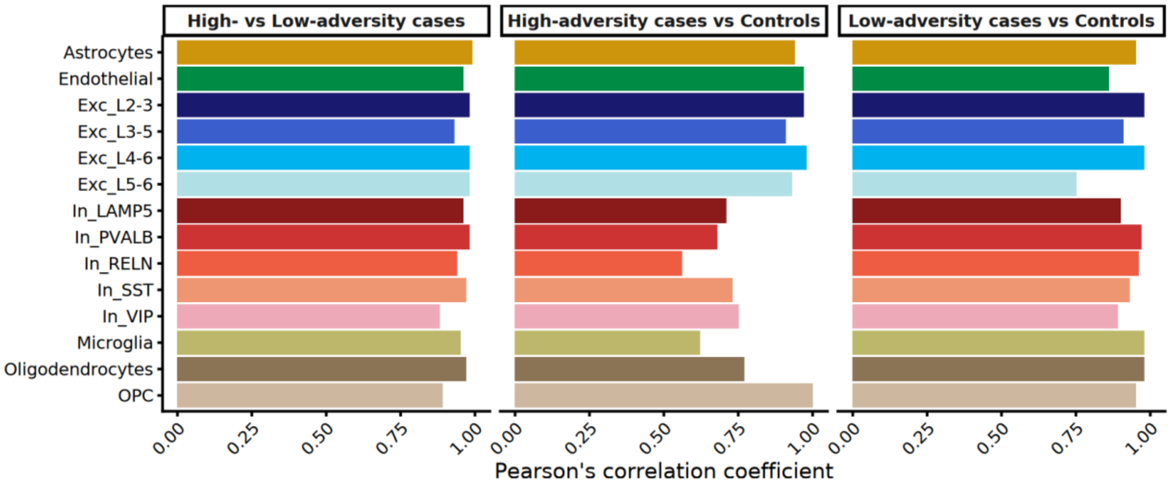


**Figure S4: Correlations between DESeq2 and edgeR results.** Pearson’s correlation coefficients between the adjusted p-values from differential expression analysis with DESeq2 and edgeR for each cell-type across the contrasts.

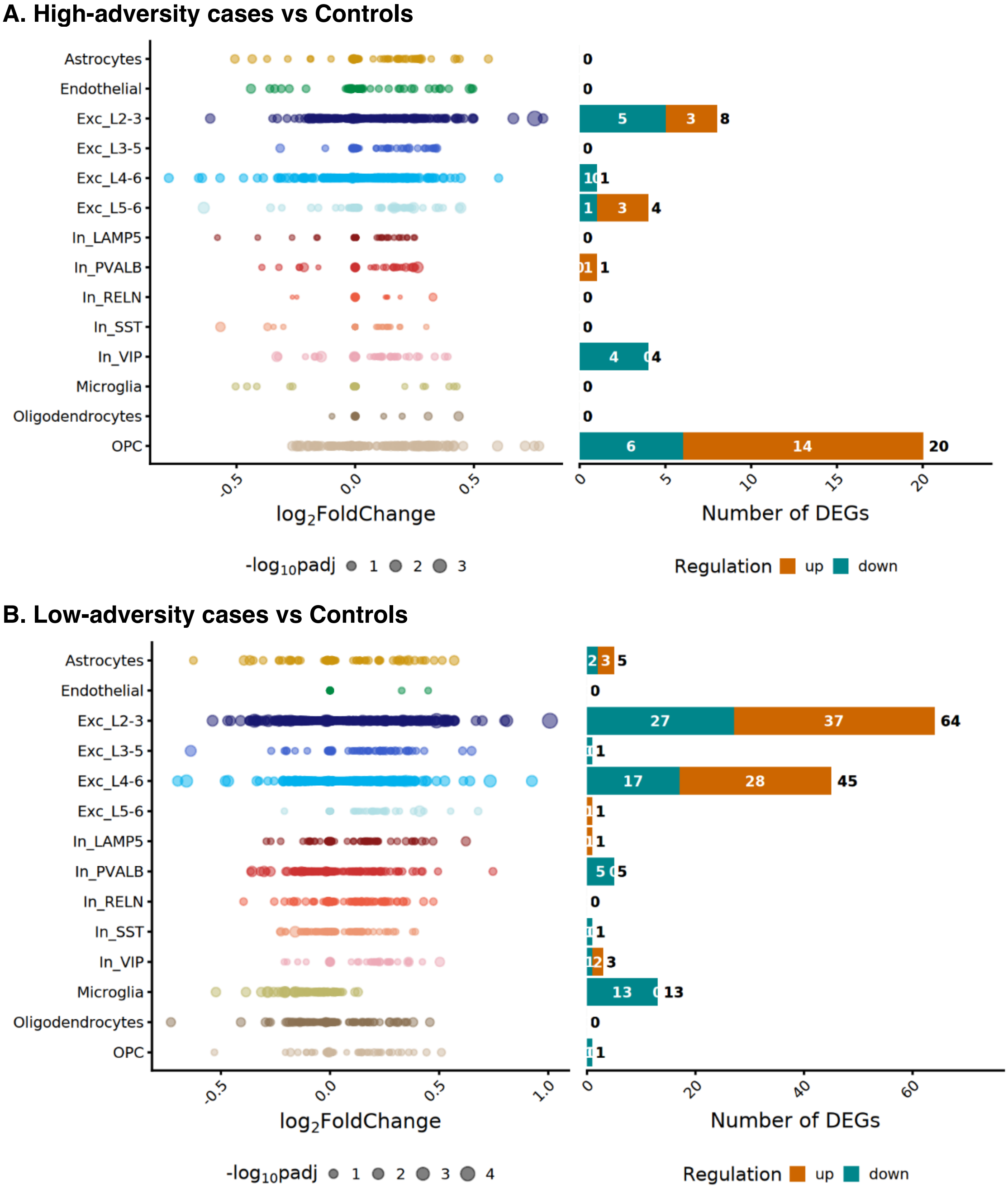


**Figure S5: Results from differential expression analysis between cases and controls.** Distribution of adjusted p-values and log2FoldChanges, along with the number of significantly (adjusted p-value < 0.1) up- and down-regulated genes in **(A)** high-adversity cases vs controls and **(B)** low-adversity cases vs controls.

**A. DEG counts per cell-type across 100 iterations of nuclei down-sampling and DEA**

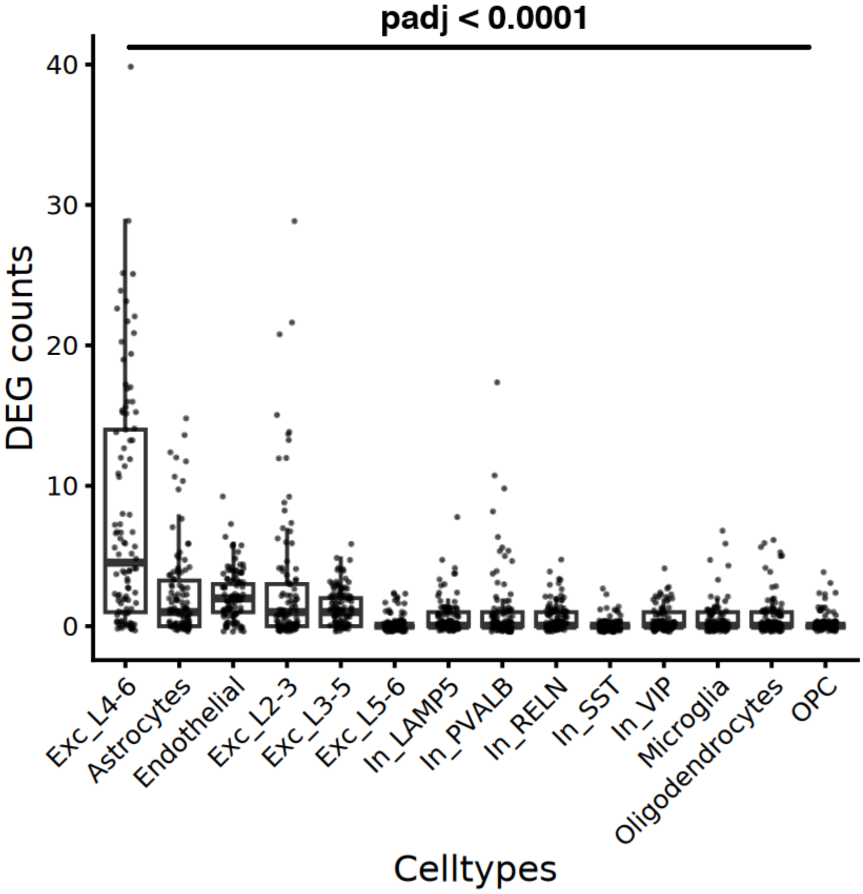



**B. Overlaps of DEGs in Exc_L4-6 across the contrasts**

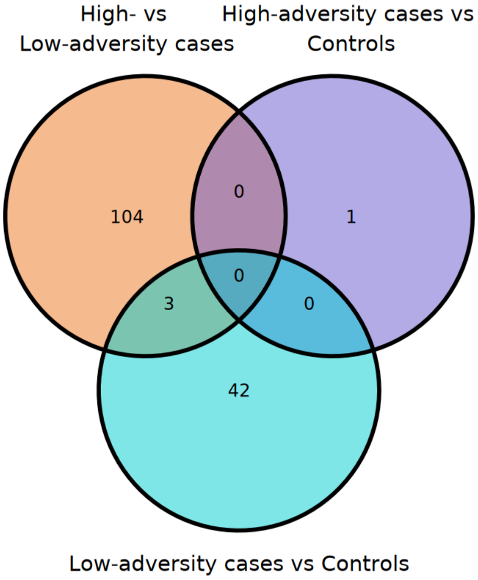

**C. $Log_2$FoldChange values for random down-sampling followed by DEA**

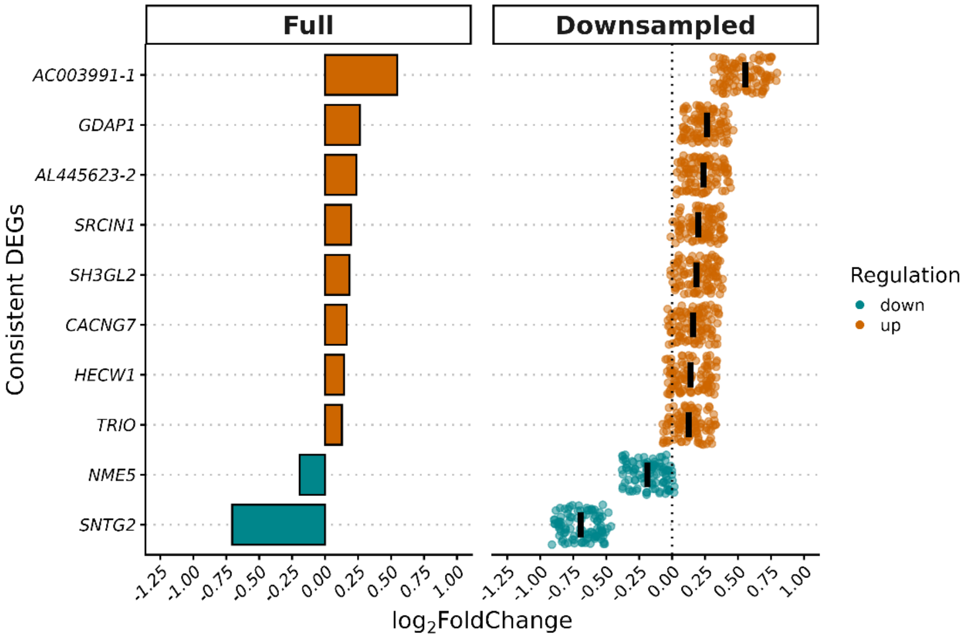


**D. $Log_2$FoldChange value of *SH3GL2* gene across the contrasts**

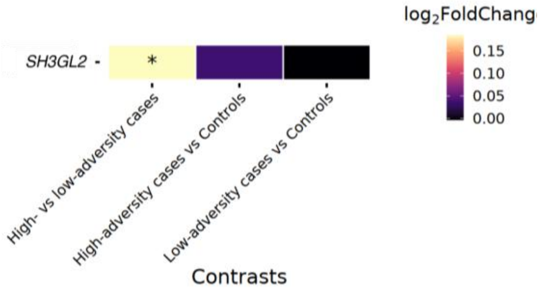


**E. Log2FoldChange value of SH3GL2 gene across the cell-types**

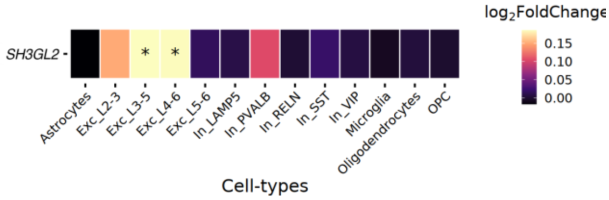


**Figure S6: Differential expression analysis results for Exc_L4-6.**

**(A)** Boxplots showing the number of differentially expressed gene (DEG) (padj < 0.1) counts across the cell-types from 100 iterations of random nuclei downsampling (6000 nuclei per cell-type) followed by differential expression analysis (DEA) for high- vs low-adversity cases. Exc_L4-6 had significantly higher number of DEG counts compared to all other cell-types (pairwise Wilcoxon rank sum test followed by p value adjustment using Benjamini-Hochberg method).

**(B)** Venn diagram showing shared and unique differentially expressed genes (padj < 0.1) in Exc_L4-6 across the contrasts.

**(C)** Genes that were identified to be significant DEGs in 100 out of the 100 iterations of random nuclei down-sampling (80% of Exc_L4-6 nuclei) followed by DEA for high- vs low-adversity cases. The $log_2$FoldChange values from the DEA performed on the full dataset, i.e. on all nuclei retained after quality control and library preparation batch selection to avoid confounding batch effects, are being shown using bar plots (left subpanel). The $log_2$FoldChange values from the 100 iterations of down-sampling experiment are being shown using points (individual values) and crossbars (median values) (right subpanel). Both Y axes have the same scale to aid comparison.

**(D)** $Log_2$FoldChange values of *SH3GL2* in Exc_L4-6 for the three contrasts

**(E)** $Log_2$FoldChange values *SH3GL2* for high- vs low-adversity cases in the 14 cell-types. *padj < 0.1

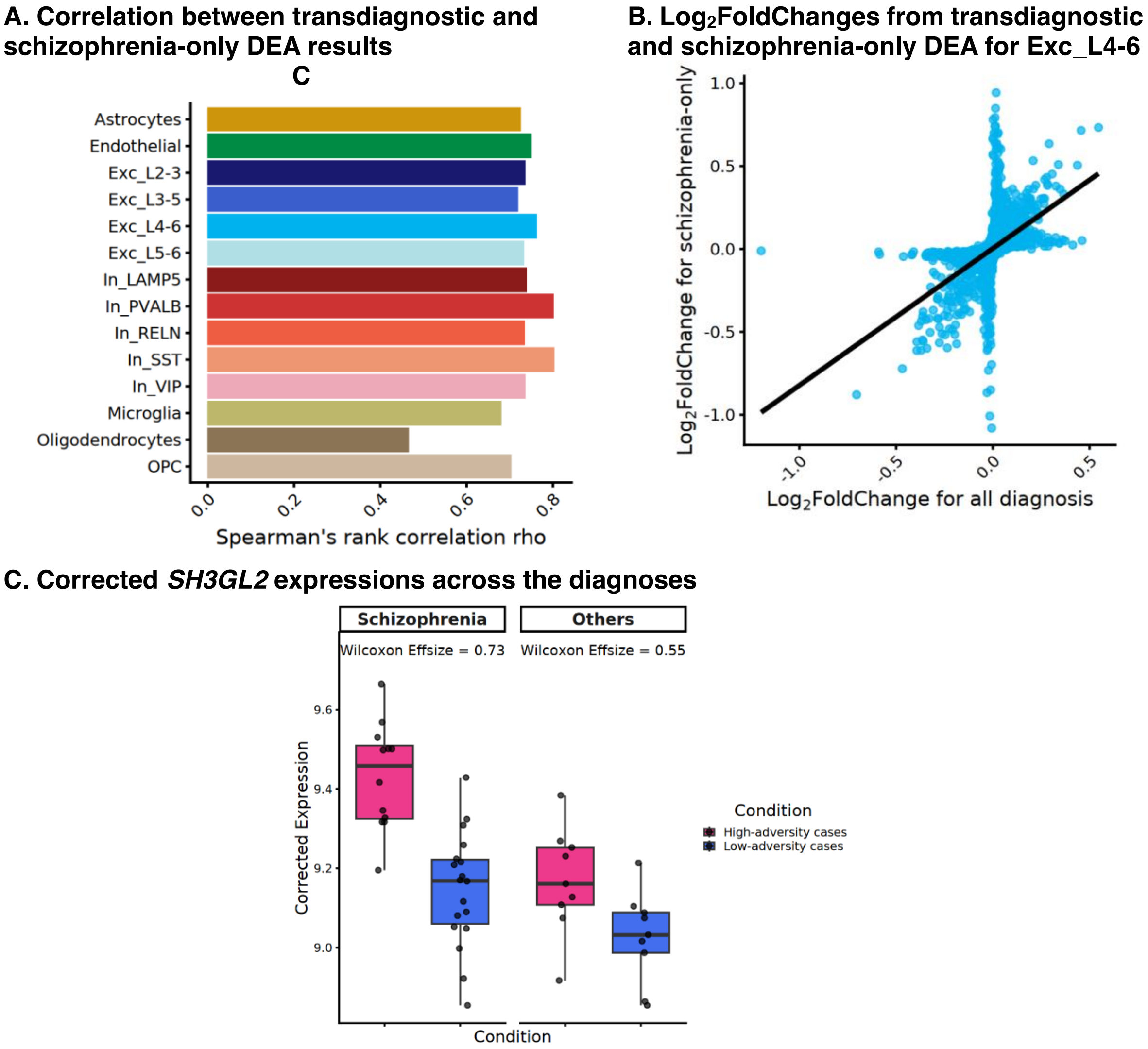



**Figure S7: Differential expression analysis results involving all psychiatric cases (transdiagnostic) and only schizophrenia cases.**

**(A)** Spearman’s correlation coefficient (rho, alternative = two-sided) between the log2FoldChange values from differential expression analysis (high- vs low-adversity cases) involving all diagnosis and only schizophrenia cases.

**(B)** Linear relationship between the log2FoldChange values from differential expression analysis (high- vs low-adversity cases) involving all diagnosis and only schizophrenia cases for Exc_L4-6. The straight line was fitted using a simple linear regression model.

**(C)** Boxplots showing the corrected *SH3GL2* expressions (*i.e.*, effects of library batches, sex, RIN, PMI, age and brain pH were removed while retaining the effects of the conditions) across the low- and high-adversity cases with different diagnosis. Even though most of the cases had a diagnosis of schizophrenia, the Wilcoxon effect sizes were large (> 0.5) regardless of whether only schizophrenia (left subpanel) or the rest of the diagnoses (right subpanel) were considered, with the high-adversity cases showing higher expressions of this gene. These effect sizes were calculated only to show that the impact of adversity on *SH3GL2* expression may not be tied to the diagnosis alone. Due to small sample sizes, DEA could not be performed separately on individuals with diagnosis other than schizophrenia, while accounting for all the covariates of interest. Others = any other diagnosis apart from Schizophrenia

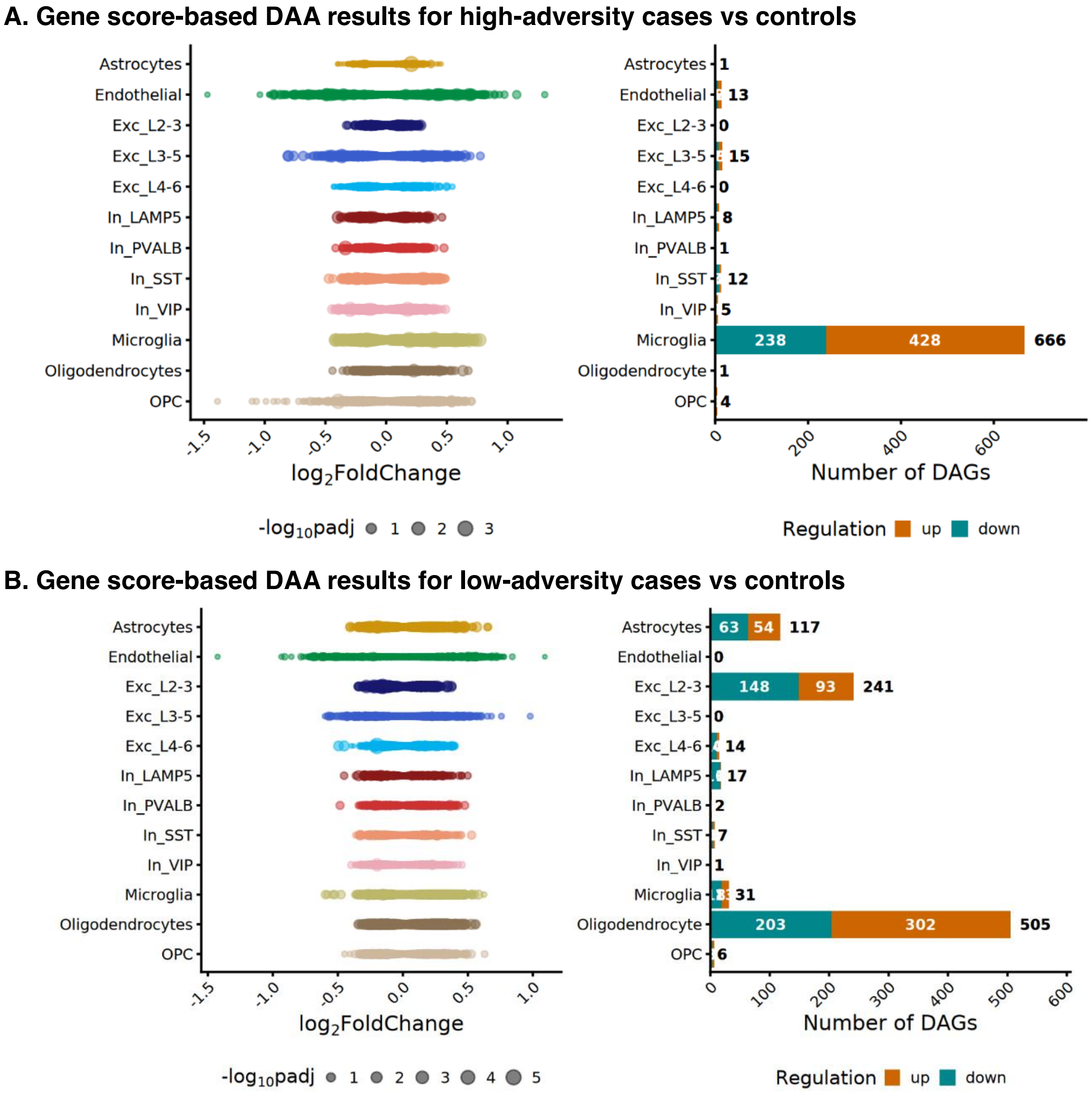

**C. $Log_2$FoldChanges for microglia and oligodendrocytes across contrasts involving controls**

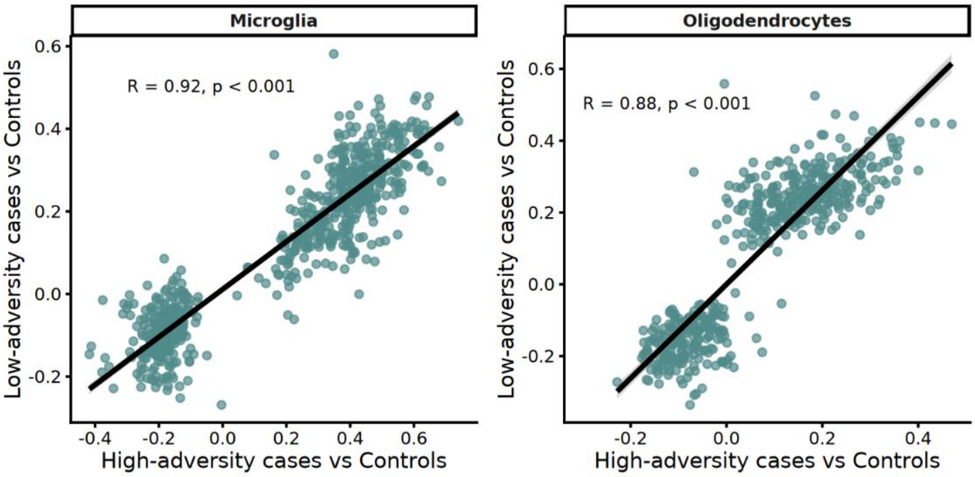


**Figure S8: Results from gene score-based differential accessibility analysis between cases and controls.**

**(A)** Distribution of adjusted p-values and $log_2$FoldChanges, along with the number of significantly (adjusted p-value $< 0.1$) more (up) or less (down) accessible genes in high-adversity cases vs controls.

**(B)** Distribution of adjusted p-values and $log_2$FoldChanges, along with the number of significantly (adjusted p-value $< 0.1$) more (up) or less (down) accessible genes in low-adversity cases vs controls.

**(C)** Correlations between the gene score-based differential accessibility results for microglia and oligodendrocytes. $Log_2$FoldChange value of the differentially accessible genes for either high-adversity cases vs controls or low-adversity cases vs controls, and Pearson’s correlation coefficients between them, in microglia and oligodendrocytes. The lines from the linear models fitted to the data from each cell-type individually, along with the 95% confidence intervals (shaded areas), are shown. The Pearson’s correlation coefficient values (R) and the p-values (p) are displayed on the plots.

**A. Correlation between transdiagnostic and schizophrenia-only DAA results**

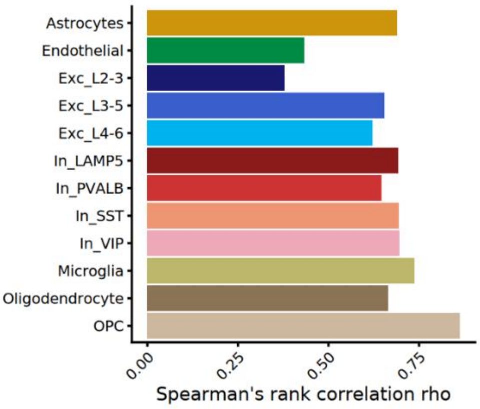


**B. $Log_2$FoldChanges from transdiagnostic and schizophrenia-only DAA for OPC**

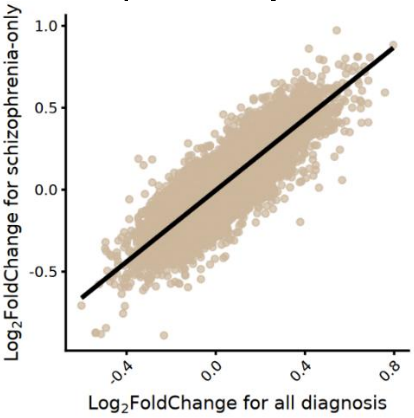

**C. Correlation between log2FC from transdiagnostic and non-schizophrenia-based analysis**

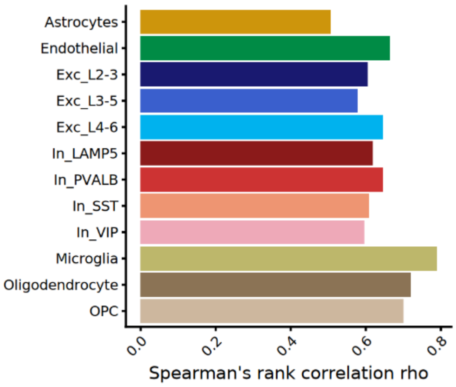


**D. $Log_2$FoldChanges from transdiagnostic and non-schizophrenia-based analysis for OPC**

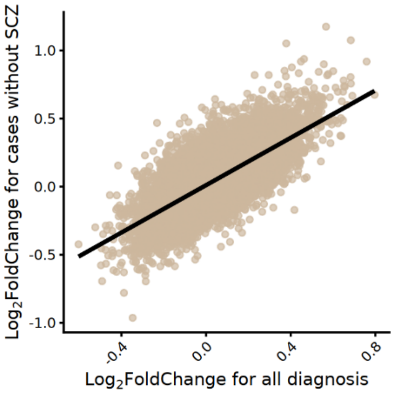


**E. Log2FoldChange values for top genes in OPC across the diagnoses**

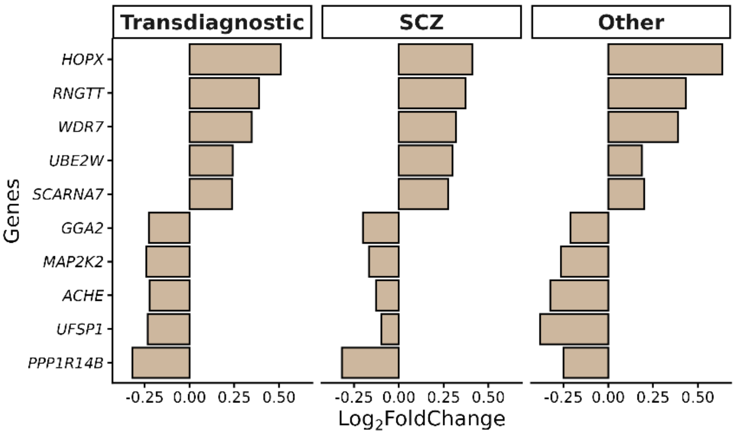


**Figure S9: Correlations between the gene score-based differential accessibility analysis results involving psychiatric cases with different diagnoses.**

**(A)** Spearman’s correlation coefficient (rho, alternative = two-sided) between the $log_2$FoldChange values from differential accessibility analysis (high- vs low-adversity cases) involving all diagnosis and only schizophrenia cases.

**(B)** Linear relationship between the $log_2$FoldChange values from differential accessibility analysis (high- vs low-adversity cases) involving all diagnosis and only schizophrenia cases for OPC. The straight line was fitted using a simple linear regression model.

**(C)** Sperman’s correlation between the $log_2$FoldChange values for transdiagnostic differential accessibility analysis and calculation involving cases without schizophrenia. The latter analysis did not involve fitting the linear models (Method S1).

**(D)** Linear relationship between the $log_2$FoldChange values for all diagnoses and non-schizophrenic cases for OPC.

**(E)** $Log_2$FoldChange values of top 5 up- and top 5 down-regulated differentially accessible genes in OPCs for high- vs low-adversity cases based on the ranking metric (-$log_{10}$(pvalue)*sign($log_2$FoldChange)) from transdiagnostic analysis, as well as analyses performed on cases with various diagnoses. SCZ = Schizophrenia, Other = any diagnosis other than Schizophrenia.

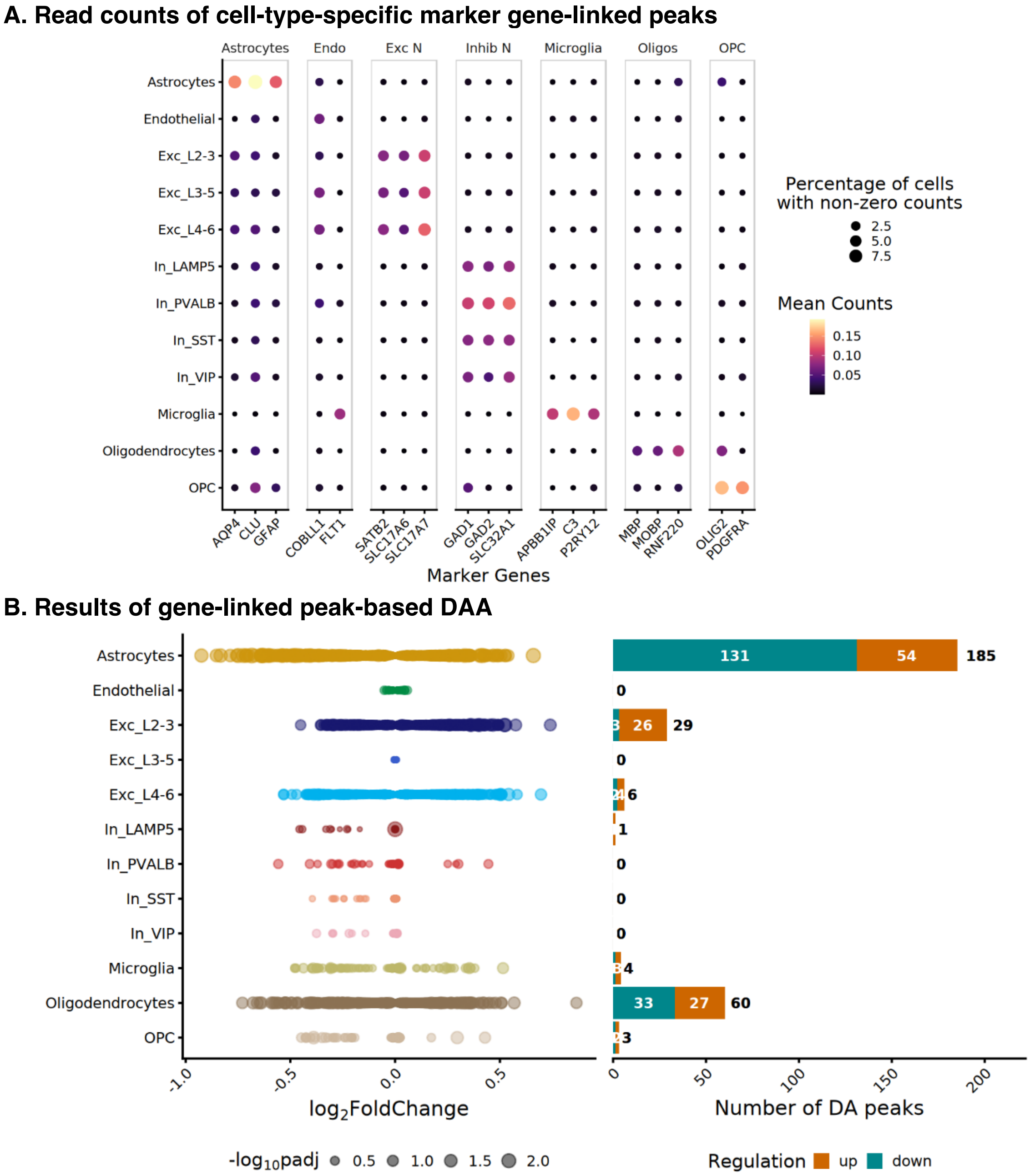



**Figure S10: Linking peaks snATAC-seq peaks to snRNA-seq gene expressions.**

**(A)** Distribution of read counts mapped to canonical marker gene-linked peaks across the cell types. When multiple peaks were linked to a single marker gene, the counts for them were aggregated and averaged.

**(B)** Results from the peak-based differential accessibility analysis for high-adversity cases vs controls. The distribution of the $log_2$FoldChange and adjusted p values, along with the number of differentially more (up) and less (down) accessible (adjusted p-value < 0.1) gene-linked peaks, in each cell-type.

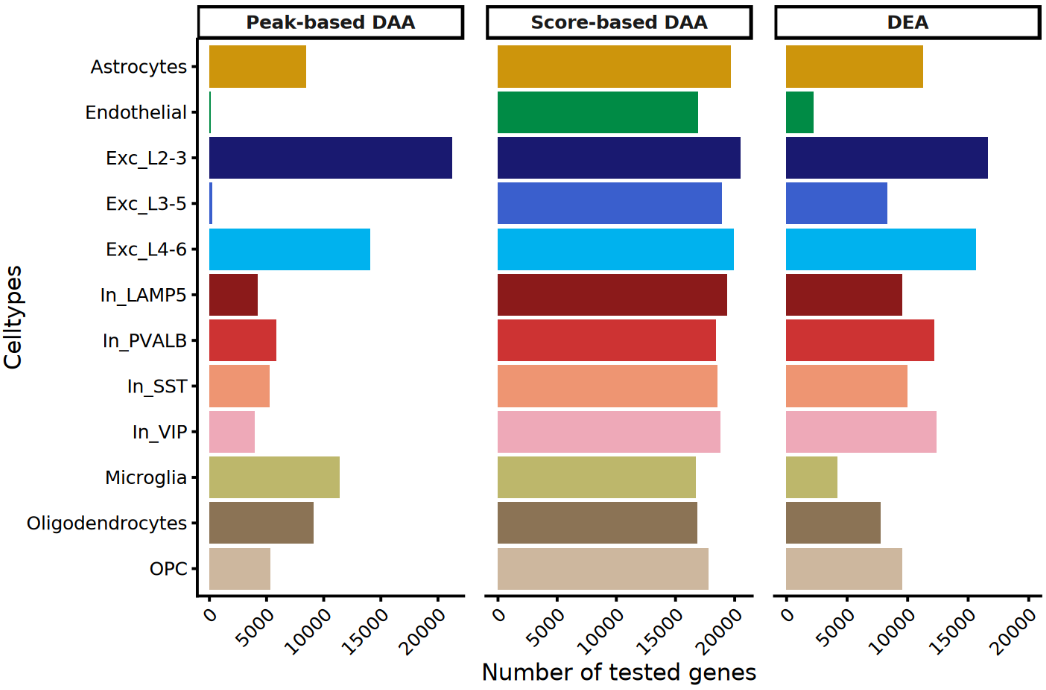


**Figure S11: Number of tested genes in differential analyses.** The number of genes tested in gene-linked peak-based (Peak-based DAA) and gene score-based (Score-based DAA) differential accessibility analyses, as well as differential expression analysis (DEA), for high- vs low-adversity cases across the 12 cell-types found in both snATAC-seq and snRNA-seq datasets.

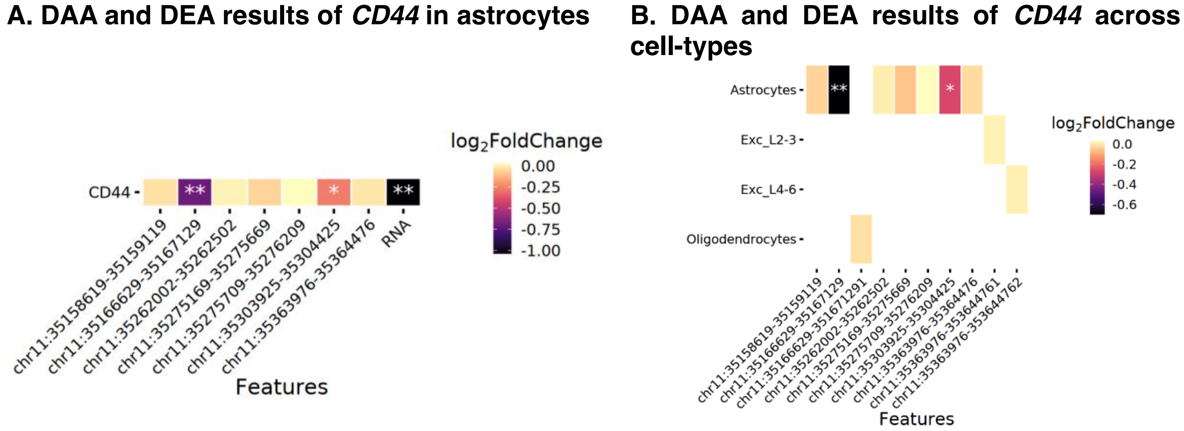


**Figure S12: Differential expression and chromatin accessibility patterns of *CD44*.**

**(A)** Log2FoldChange values of the peaks linked to CD44 and CD44 gene expression for high- vs low-adversity cases in astrocytes.

**(B)** Log2FoldChange values of the *CD44*-linked peaks across cell-types for high- vs low-adversity cases. *padj $< 0.1$, **padj $< 0.05$

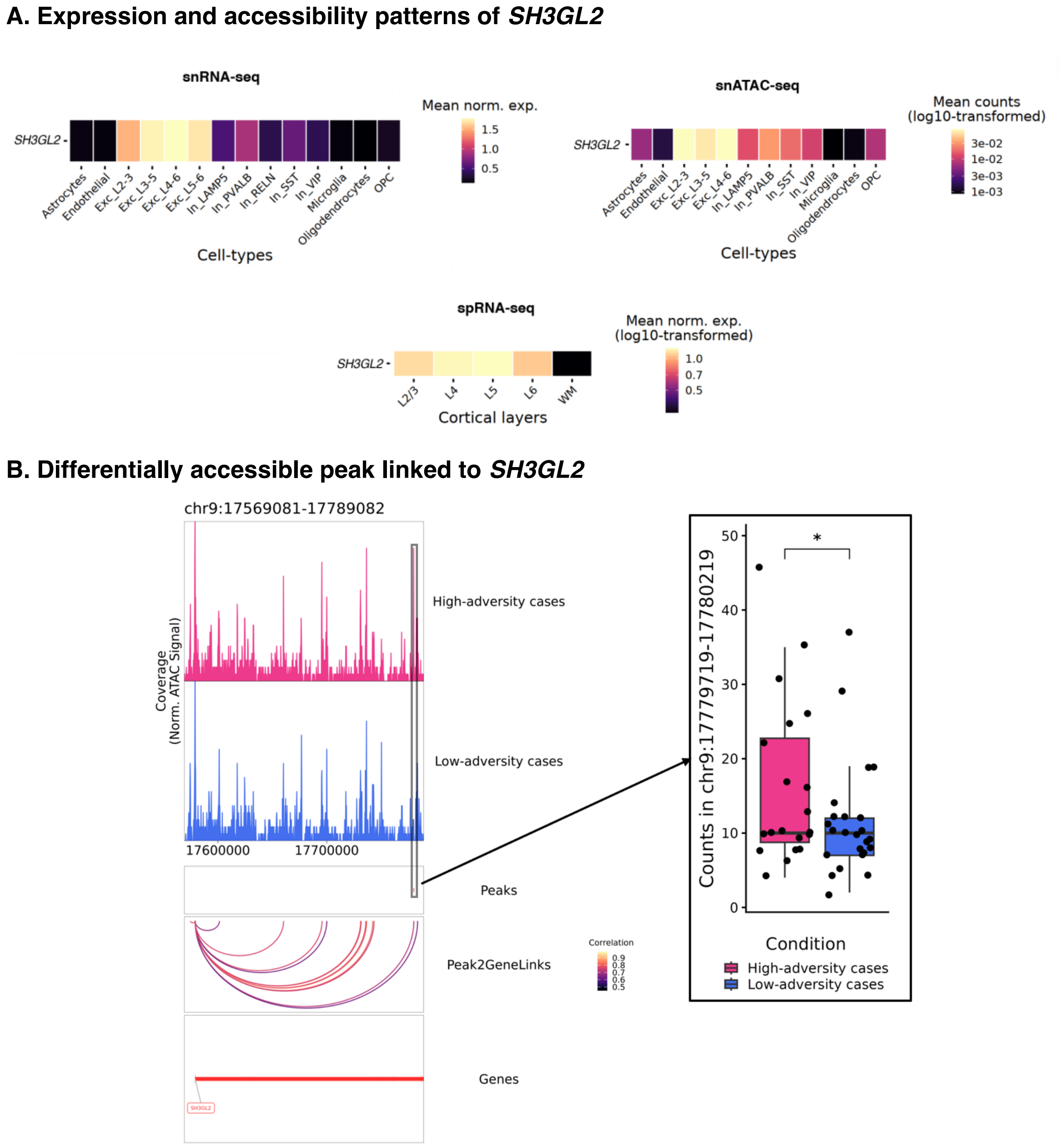


**Figure S13:** Expression and accessibility patterns of *SH3GL2*.

**(A)** Mean normalized *SH3GL2* expression across the cell-types in snRNA-seq data (upper left subpanel), mean read counts (log10-transformed for visualization) mapped to *SH3GL2*-linked peaks across the cell-types in snATAC-seq data (upper right subpanel) and mean normalized *SH3GL2* expressions (log10-transformed for visualization) across the layers in spRNA-seq data (lower panel). It is predominantly expressed in excitatory neurons and in grey matter.

**(B)** Differential accessibility of peaks linked to *SH3Gl2* gene. On the left, panels from the bottom to the top sequentially show the location of *SH3GL2* gene, links between peaks and *SH3GL2* gene with colour gradient representing the correlations between read counts under the peaks and expression of *SH3GL2,* location of the peak found to be differentially accessible for high- vs low-adversity cases by fitting generalized linear models to counts under the peaks, normalized ATAC signal for low- and high-adversity cases. On the right, the read counts in the differentially accessible *SH3GL2* peaks are being illustrated using boxplots. *padj < 0.1

#### A. GSEA in Exc_L4-6 for high-adversity cases vs controls

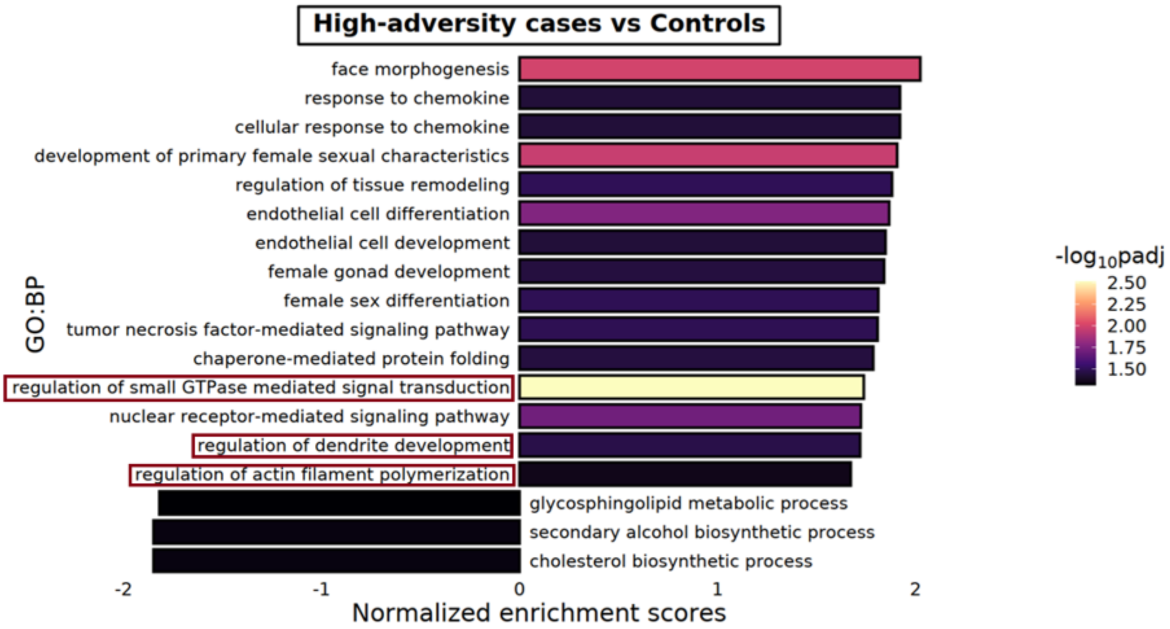


#### B. GSEA in Exc_L4-6 for low-adversity cases vs controls

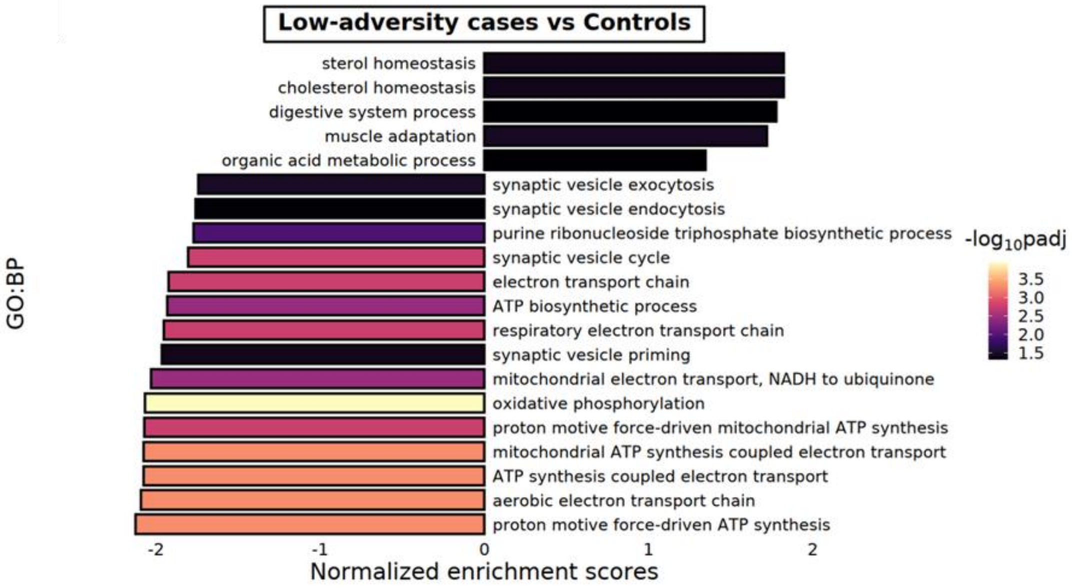

**C. Multiomics pathway enrichment for Exc_L4-6**

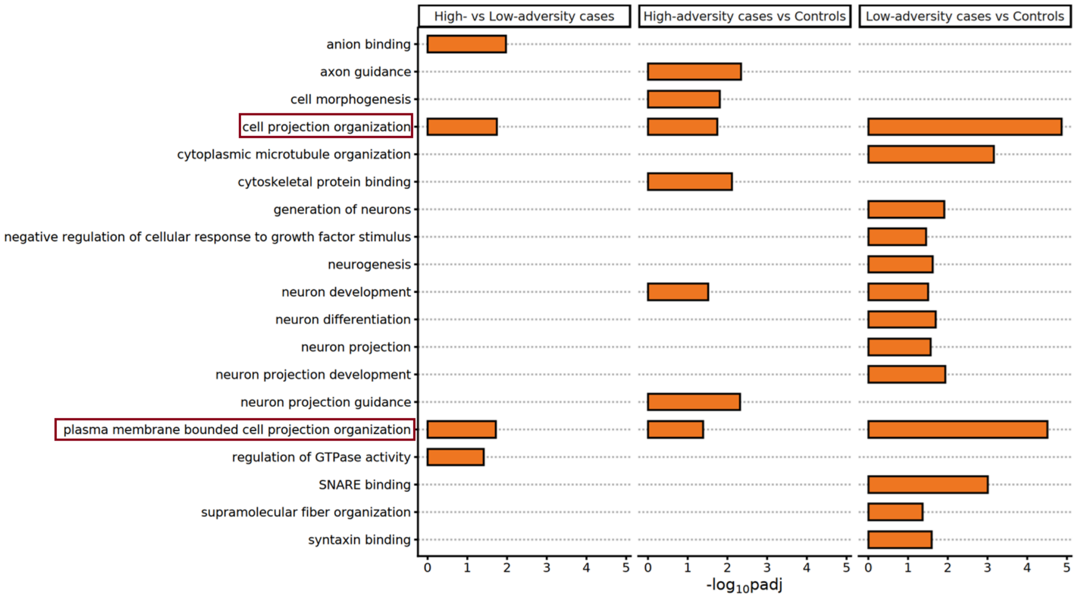


**Figure 14: Gene set enrichment results for Exc_L4-6.**

**(A)** Dysregulated gene ontology (GO) biological processes (BP) based on differential expression results from high-adversity cases vs controls. Small GTPase, dendrite development and cytoskeleton-related terms are enclosed in red boxes.

**(B)** Dysregulated GO:BP terms from low-adversity cases vs controls based on differential expression results.

**(C)** Multiomics pathway enrichment analysis in Exc_L4-6. The gene ontology terms found to be significantly enriched in three contrasts after combining results from differential expression and gene score-based differential accessibility analysis. Only the terms with combined evidence, *i.e.*, evidence from both single-nucleus modalities are being shown here. The enriched terms shared across all three contrasts are enclosed in red boxes.

**A. GSEA results for Exc_L4-6 from schizophrenia-only analysis: GO terms**

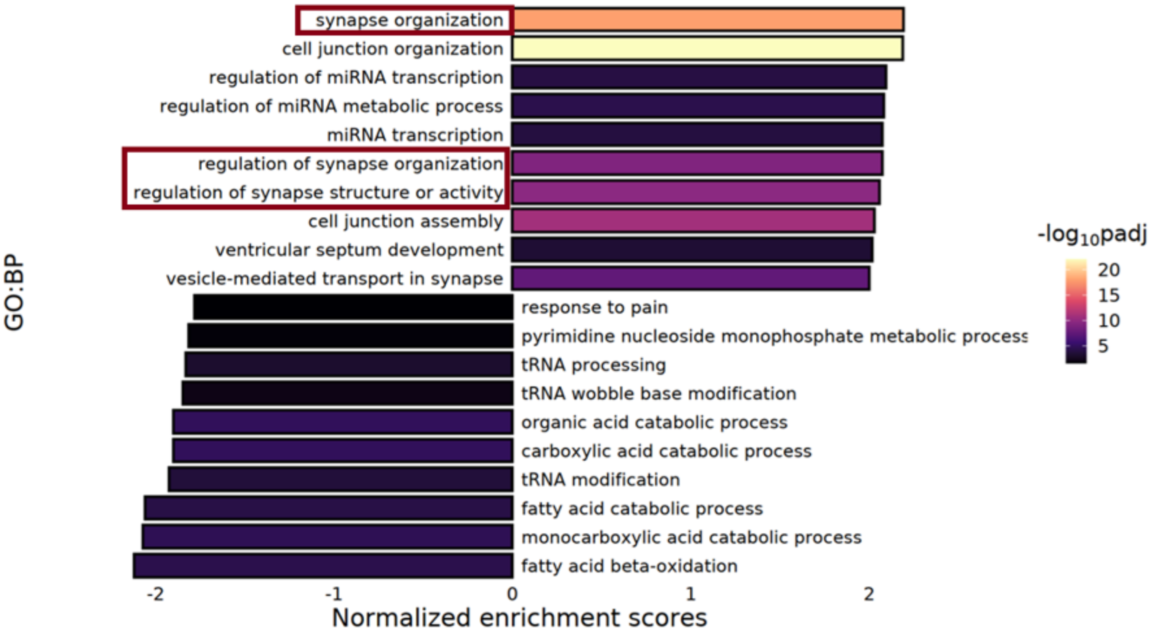


**B. GSEA results for Exc_L4-6 from schizophrenia-only analysis: Reactome pathways**

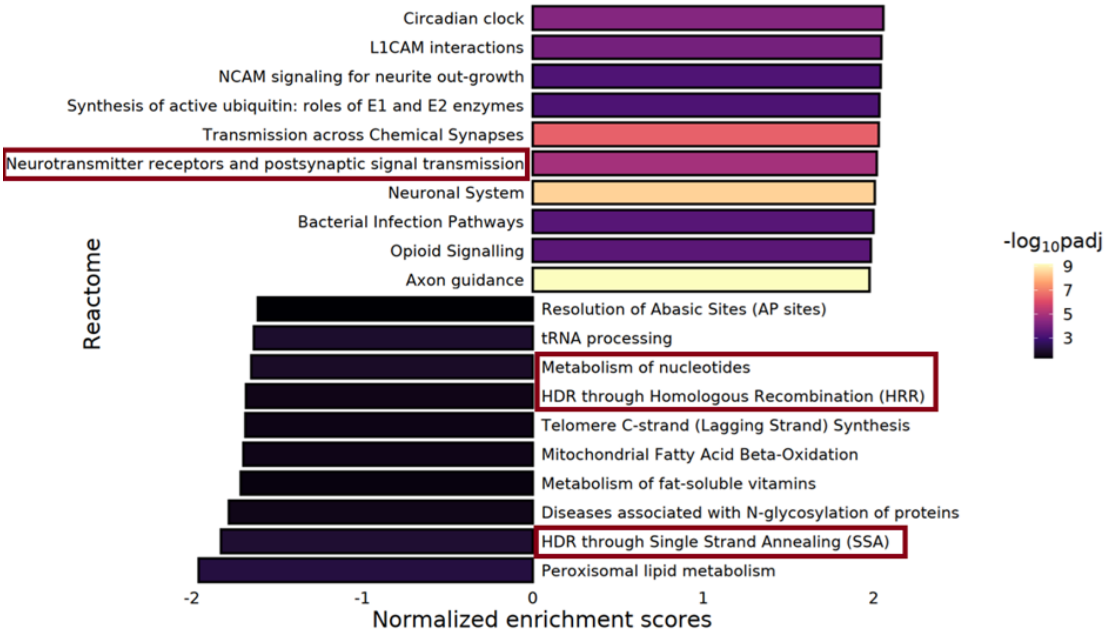


**Figure S15: Top significantly enriched gene sets in Exc_L4-6 for schizophrenia-only analysis.**

**(A)** Top10 upregulated and top 10 downregulated gene ontology biological processes from the GSEA based on DEA results (*i.e.*, snRNA data) in Exc_L4-6 for high- vs low-adversity schizophrenia cases only.

**(B)** Top10 upregulated and top 10 downregulated Reactome pathways from the GSEA based on DEA results. In both A & B panels, processes and pathways of interest were enclosed in dark red boxes.

**A. GSEA results based on DEA results for Exc_L3-5**

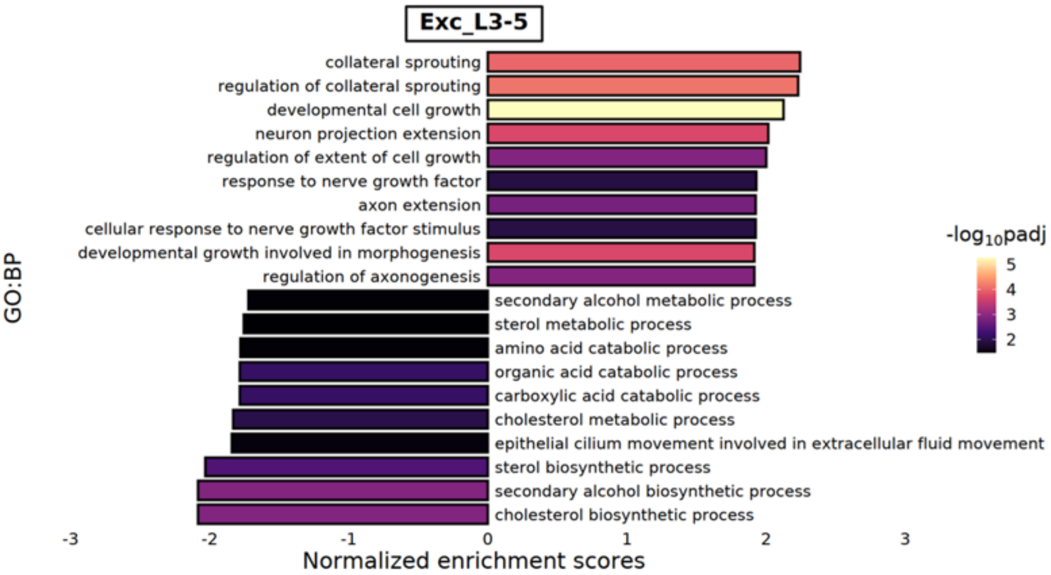



**B. GSEA results based on DEA results for Exc_L2-3**

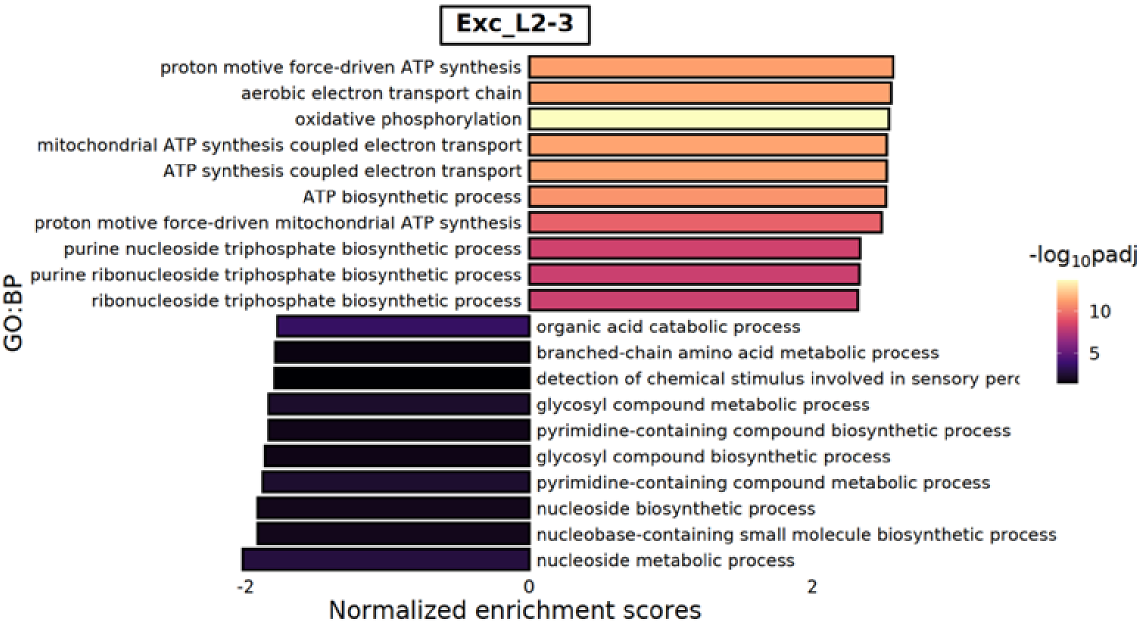



**Figure S16: Gene set enrichment results of two excitatory neuronal subtypes for high- vs low-adversity cases.** Top 10 significantly upregulated and top 10 significantly downregulated gene ontology (GO) biological processes (BP) based on the gene set enrichment analysis using differential expression results in **(A)** Exc_L3-5 and **(B)** Exc_L2-3.

**A. Correlation between *SH3GL2* expression and spine density in Exc_L4-6**

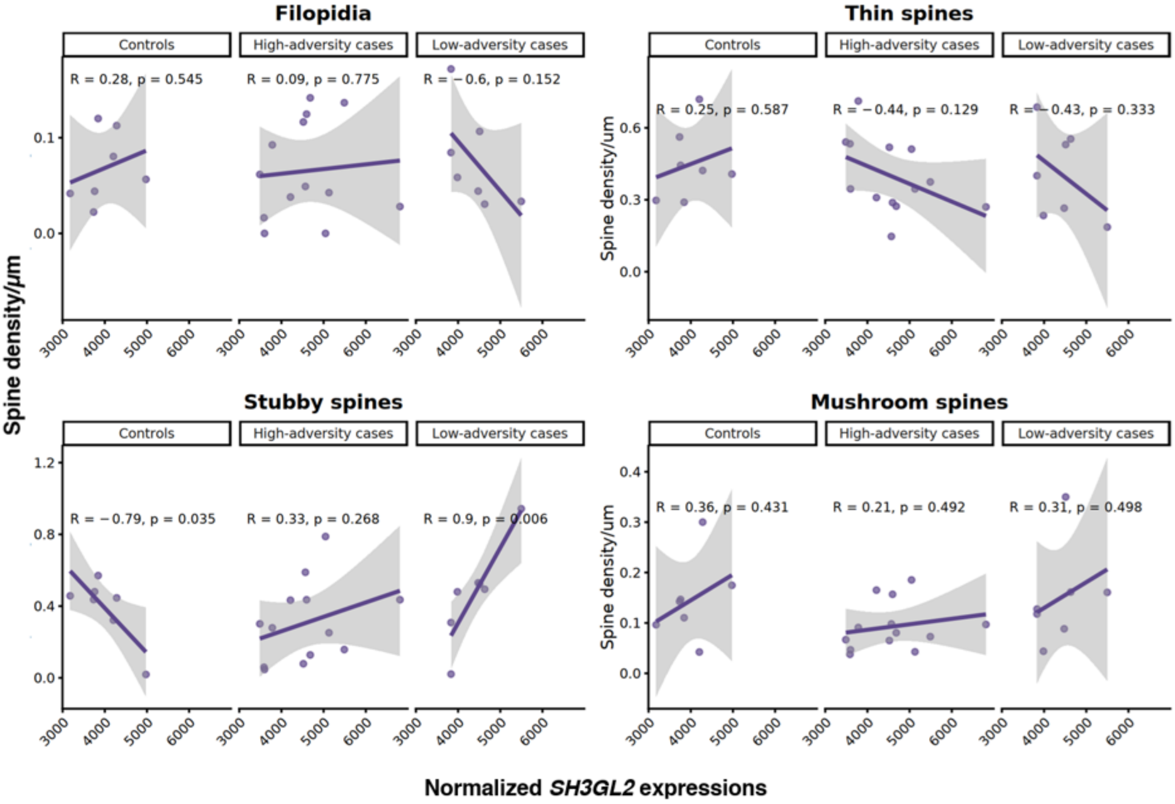


**B. Proportions of psychiatric diagnoses across the conditions**

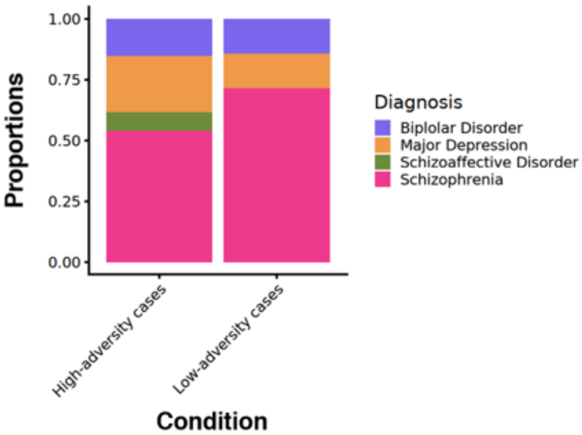


**C. Correlation between *SH3GL2* expressions and spine density in schizophrenia patientsôExc_L4-6**

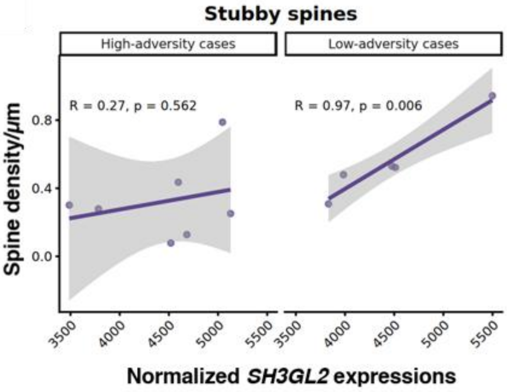


**Figure S17: Correlations between *SH3GL2* expression and mean spine densities.**

**(A)** Correlations between the normalized *SH3GL2* expression and mean density/µm for various types of dendritic spines across the conditions. Pearson’s correlation coefficients (R) and raw p-values (p) are displayed on the plot. Lines from the linear models fitted to the data, along with the 95% confidence intervals (shaded areas), are also shown.

**(B)** Proportions of psychiatric diagnoses across the conditions for the subjects selected for this analysis.

**(C)** Correlation between normalized *SH3GL2* expression and stubby spine density for schizophrenia cases only.

**A. Enriched dendrite-related process in astrocytesôtranscriptome**

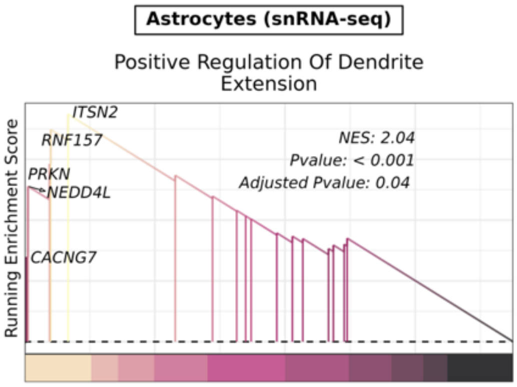


**B Enriched post-synapse-related process in oligodendrocytesôtranscriptome**

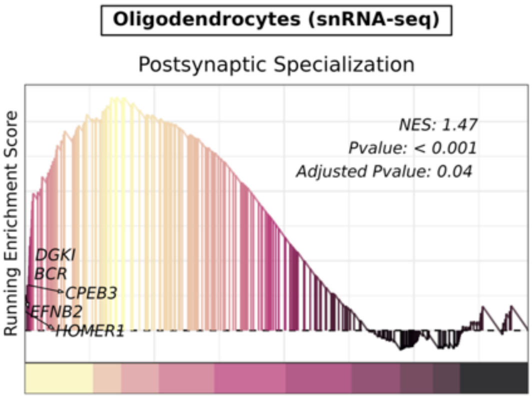


**C. Enriched spine-related process in microgliasôtranscriptome**

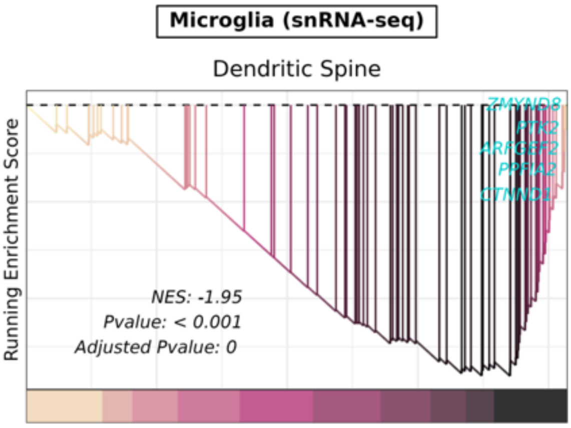


**D. Enriched dendrite-related process in microgliasôepigenome**

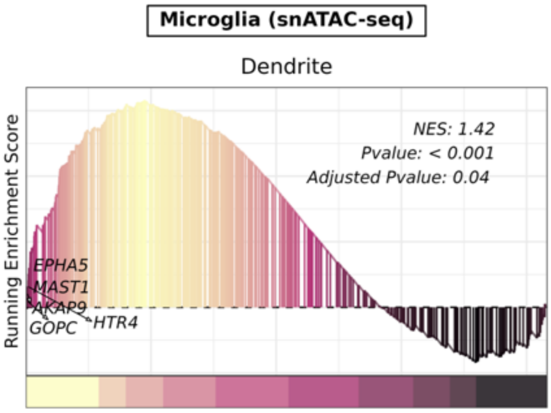


**Figure S18: Enrichment of dendrite and dendritic spine-related gene ontology terms in glial cells.** Gene set enrichment plots showing (A-B) the upregulation of dendrite-related terms based on the DEA results (*i.e.*, snRNA-seq data) for high- vs low-adversity cases in **(A)** astrocytes and **(B)** oligodendrocytes, along with **(C)** the downregulation of dendritic-spine related term in microglia. **(D)** Results from gene score-based differential accessibility analysis (*i.e.,* snATAC-seq data) showed upregulation of dendrite-related genes in microglia.

**A. Downregulation of DNA repair pathways in Exc_L4-6**

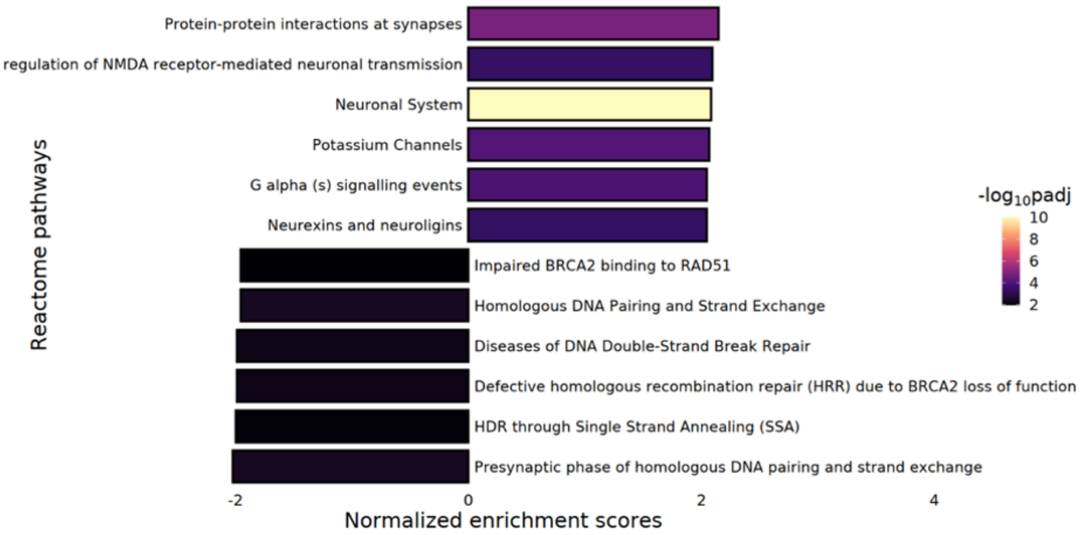


**B. DEA results for common leading gene belonging to DNA repair pathways in Exc_L4-6**

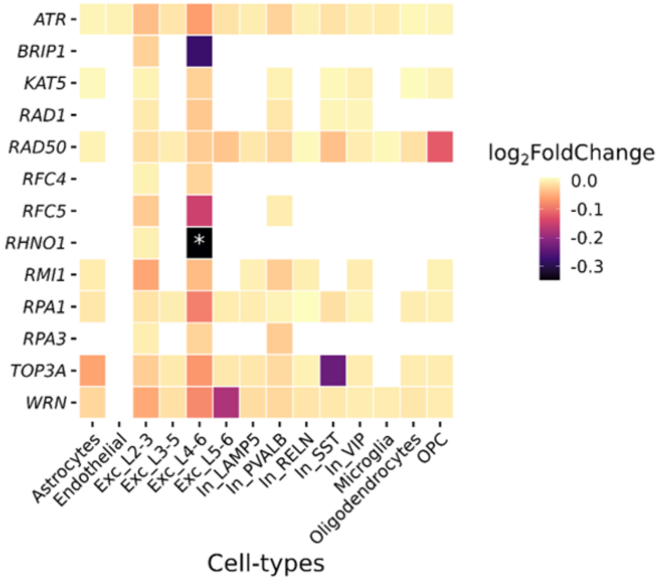


**C. Correlation with gene expression module and covariates of interest**

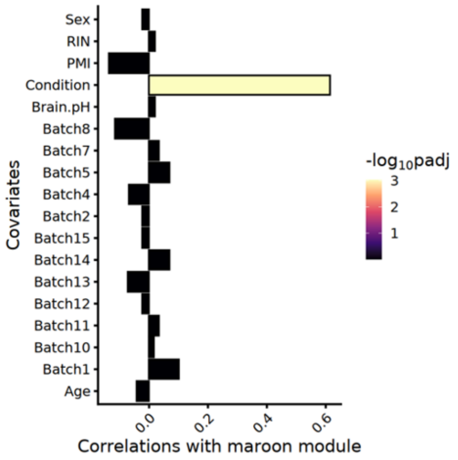


**D. Enriched pathways for a selected gene cluster within maroon coexpression module**

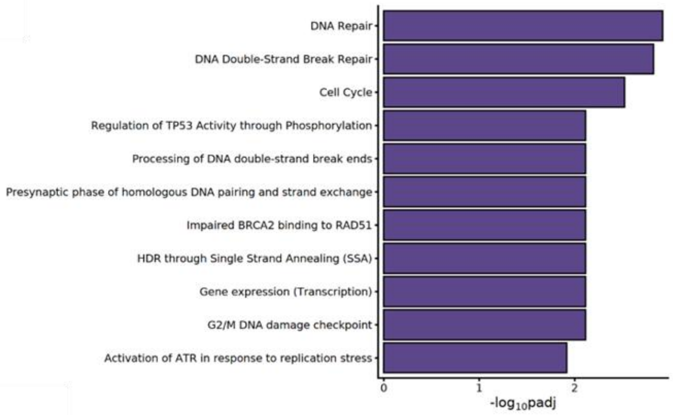


**.**

**E. Expressions of *RHNO1* and *BRIP1* across the conditions**

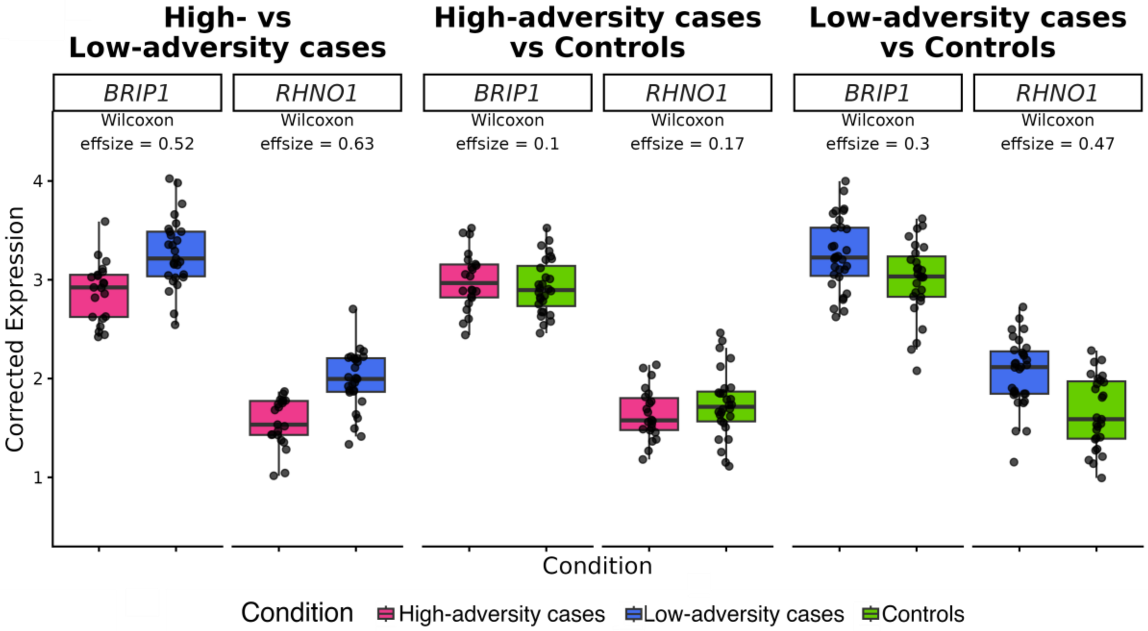


**F. Expressions of *RHNO1* and *BRIP1* across diagnoses**

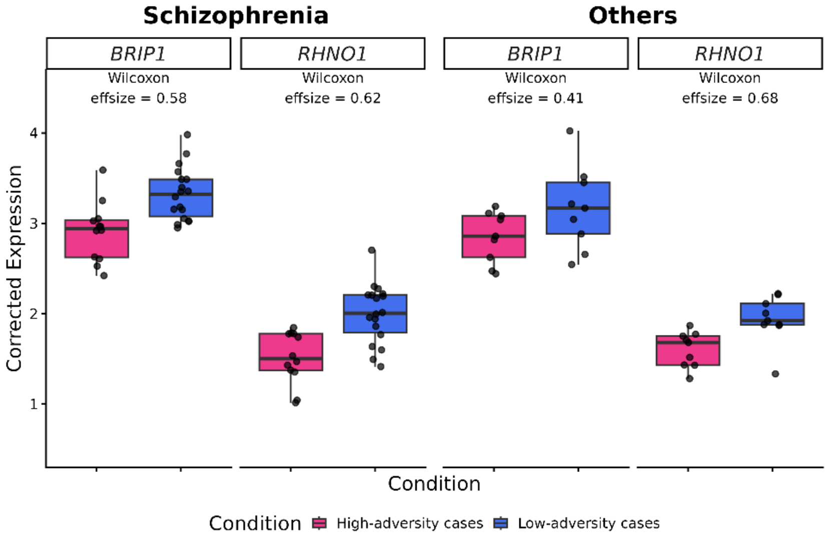


**Figure S19: Downregulation of DNA repair pathways in Exc_L4-6.**

**(A)** Enriched Reactome pathways in Exc_L4-6 for high- vs low-adversity cases. Top 6 significantly upregulated and top 6 significantly downregulated Reactome pathways in Exc_L4-6 based on differential expression analysis outcomes for high- vs low-adversity cases.

**(B)** Differential expression of common leading genes across the downregulated DNA repair-related Reactome pathways across the cell-types. Log2FoldChange values in 14 cell-types for the 13 common leading edge genes across the six top DNA repair-related pathways downregulated in Exc_L4-6 for high- vs low-adversity cases. *padj $< 0.1$

**(C)** Correlations between maroon co-expression module and covariates of interest. Pearson’s correlation coefficients between the eigengene of maroon co-expression module, which is the first principal component of the expression matrix for the module’s genes, and covariates of interest.

**(D)** Enriched Reactome pathways for the genes belonging to a cluster within maroon coexpression module. Multiple DNA reapair-related Reactome pathways were found to be significantly enriched in the 8 protein-coding genes from the cluster within the protein-protein interaction network built from maroon co-expression module’s protein-coding genes. The entire protein-protein interaction network was the background for this pathway enrichment analysis.

**(E)** Corrected expressions of *RHNO1* and *BRIP1* per donor across the contrasts. The effects of PMI, RIN, age, brain pH, sex and library batches were removed while preserving the impacts of the biological conditions of interest. Wilcoxon effect sizes were also displayed just to show the patterns of their expression changes across the conditions and diagnosis (in F), and should not be considered as a substitute for differential expression analysis. It appears that low-adversity cases might increase *RHNO1* and *BRIP1* expressions compared with controls. This pattern however was not observed for high-adversity cases where the expressions were not significantly different from controls.

**(F)** Corrected expressions of *RHNO1* and *BRIP1* for high- and low-adversity cases with schizophrenia (left subpanel) and other diagnoses (right subpanel). Overall, the reduced expressions of these genes in high-adversity cases seemed to occur across multiple diagnoses. Bigger sample sizes would be needed to further clarify this pattern. Others = any other diagnosis apart from Schizophrenia

**A. Enriched KEGG pathways based on DEA results from OPC**

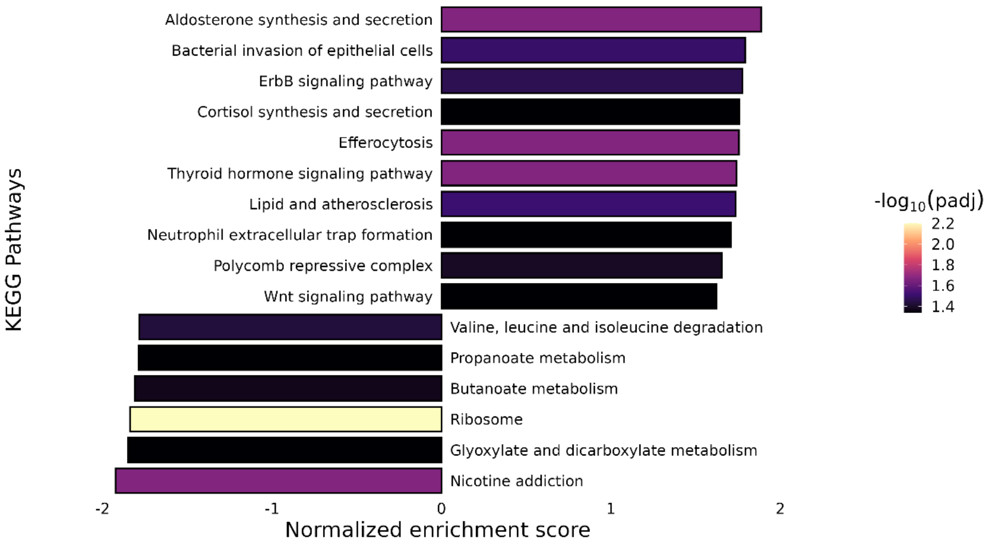

**B. Differential abundance analysis on snRNA-seq data**

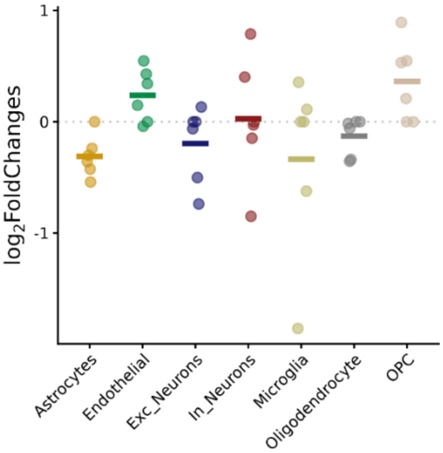


**C. Percentage of credible effects from differential abundance analysis**

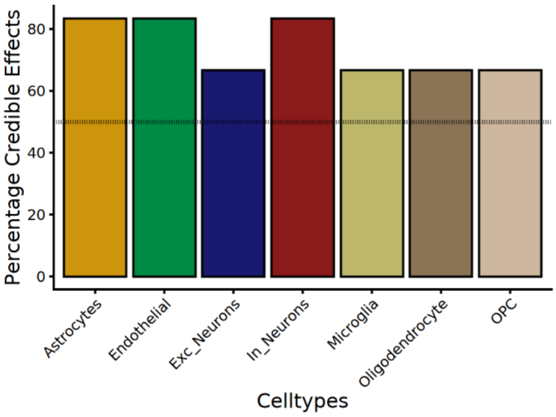


**D. Enriched GO terms based on DEA results in OPC**

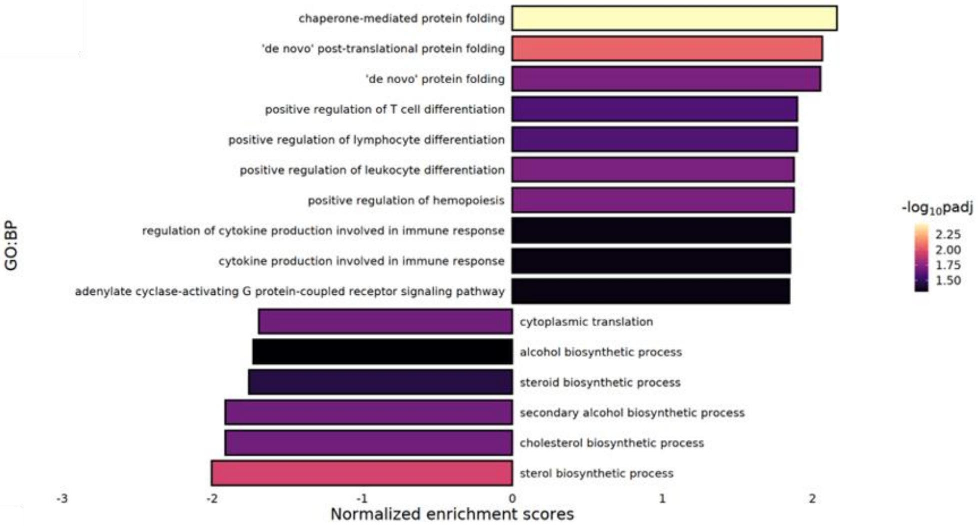


**E. Multiomics pathway enrichment for OPC**

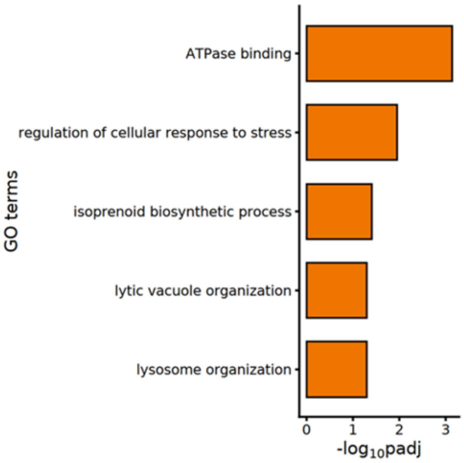


**Figure S20: Changes in OPC metabolism and abundance.**

**(A)** Enriched KEGG pathways in OPC. Top 10 upregulated and all downregulated KEGG pathways from the GSEA based on DEA results (*i.e.*, snRNA data) in OPC for high- vs low-adversity cases.

**(B)** Results from differential abundance analysis for the seven major cell-types in snRNA-seq data. $Log_2$FoldChange values from the differential abundance analysis with scCODA for each cell-type compared to the other six cell-types. High- and low-adversity cases were compared. The horizontal bars represent mean log2FoldChange values. OPC had the highest mean, with non-zero values for each comparison. It may indicate its abundance did not decrease in high-adversity cases regardless of which reference cell-type was used.

**(C)** Percentages of iterations for which credible effects were obtained for each cell-type during the differential abundance analysis using scCODA. Majority of the effects were credible.

**(D)** Enriched gene ontology biological processes (GO:BP) in OPC. Top10 upregulated and all downregulated gene ontology biological processes from the GSEA based on DEA results (*i.e.*, snRNA data) in OPC for high- vs low-adversity cases.

**(E)** Multiomics pathway enrichment in OPC. Statistically significant gene ontology (GO) terms from multiomics pathway enrichment analysis in OPC for high- vs low-adversity cases. Only terms with combined evidence (RNA + ATAC) are being shown here.

**A. Enriched GO terms based on schizophrenia-only DAA for OPC**

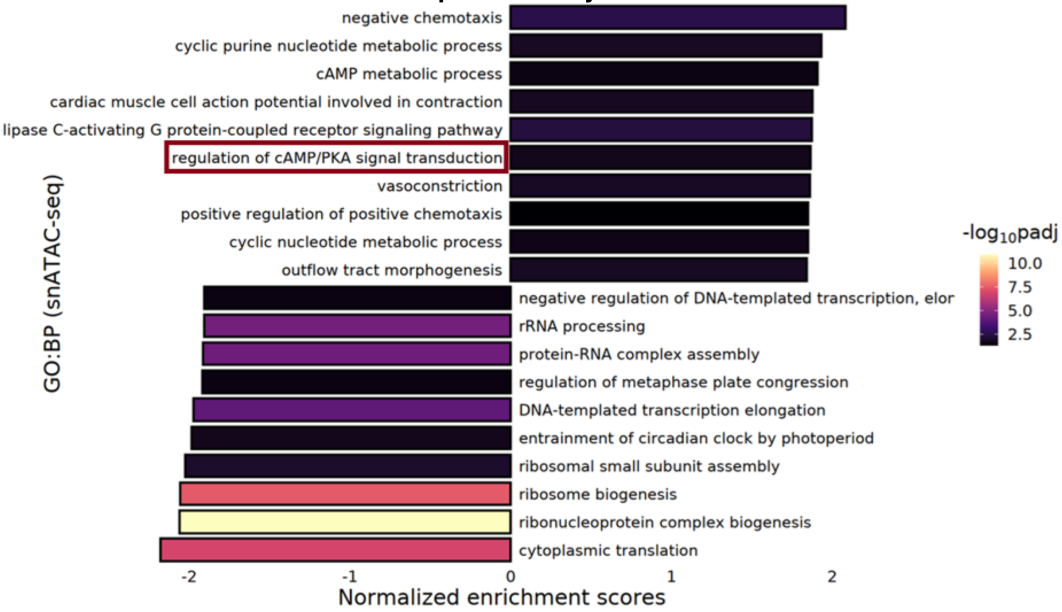

**B. Enriched KEGG pathways based on schizophrenia-only DEA for OPC**

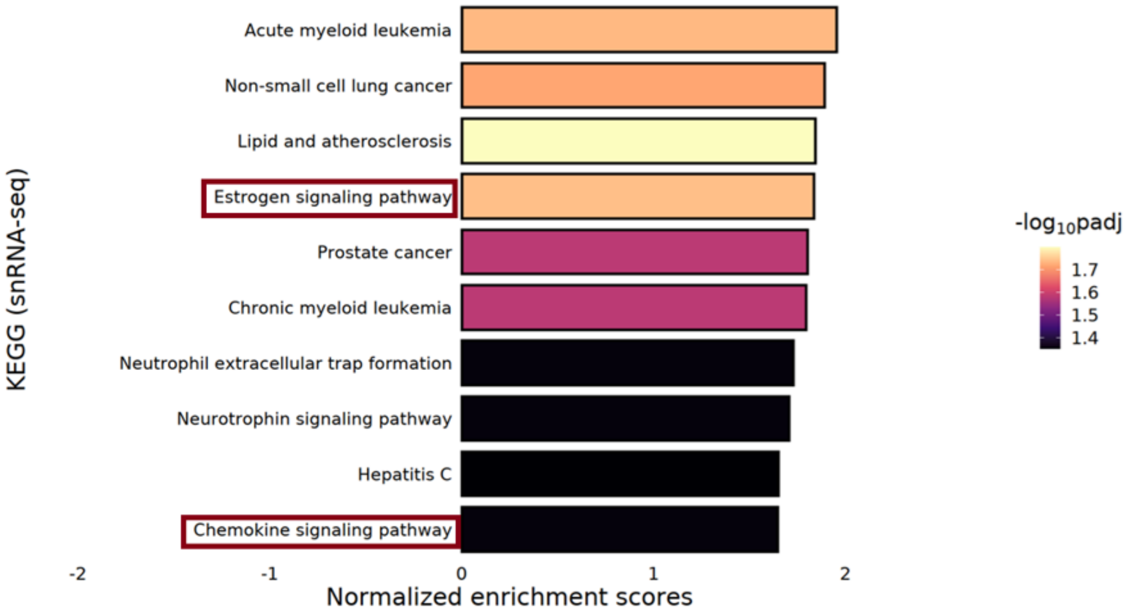



**Figure S21: Enriched gene sets in OPC for schizophrenia-only analysis.**

**(A)** Top10 upregulated and top 10 downregulated gene ontology biological processes from the GSEA based on gene score-based differential accessibility analysis results (*i.e.*, snATAC-seq data) in OPC for high- vs low-adversity schizophrenia cases only.

**(B)** Top10 upregulated KEGG pathways from the GSEA based on differential expression analysis results (*i.e.*, snRNA-seq data) in OPC for high- vs low-adversity schizophrenia cases only. No downregulated pathways were found. In both A & B panels, the processes and pathways of interest are enclosed in dark red boxes.

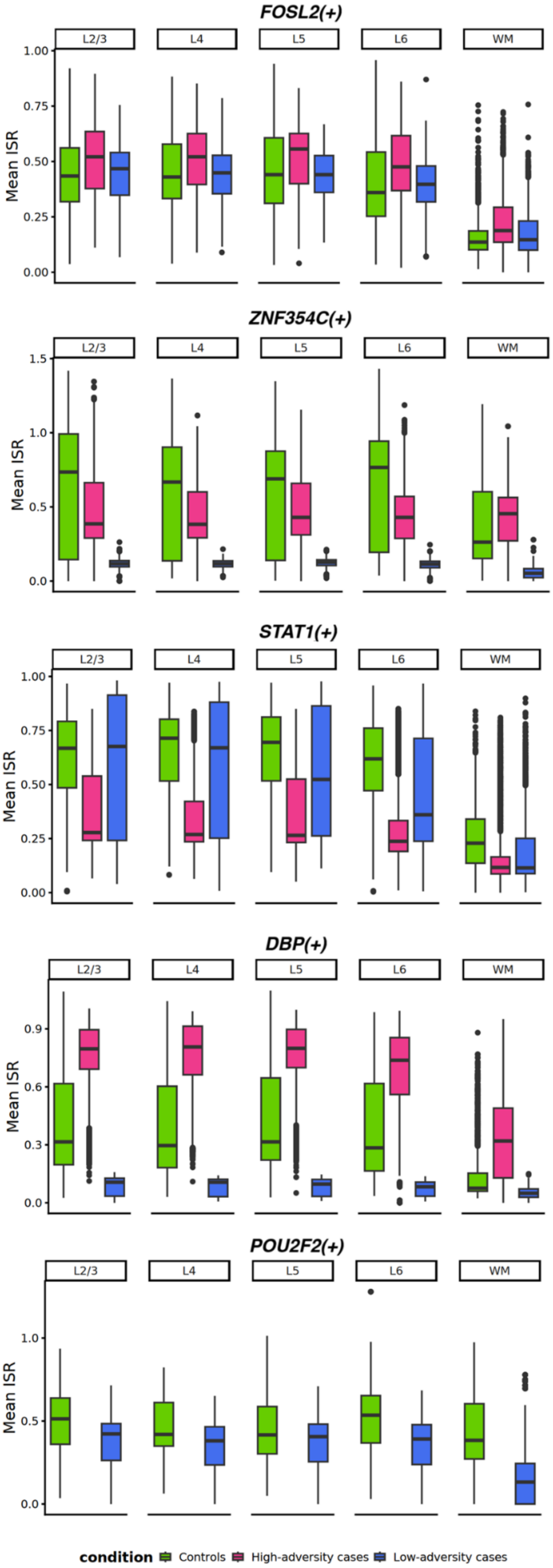


**Figure S22: Intracellular signalling regulation scores.** The distribution of mean intracellular signalling regulation scores (ISR) per subject for *FOSL2, ZNF354C, STAT1, DBP* and *POU2F2*-activated receptor-involved regulons for each condition across the cortical layers.

**A. Comparison of factor scores between high- and low-adversity cases from the initial round of CCCI analysis (Factors, n =15)**

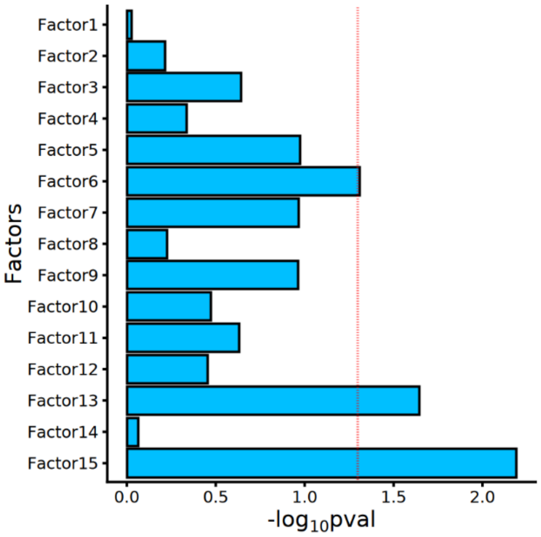


**B. R2 values for the factors from the initial round of CCCI analysis (Factors, n =15)**

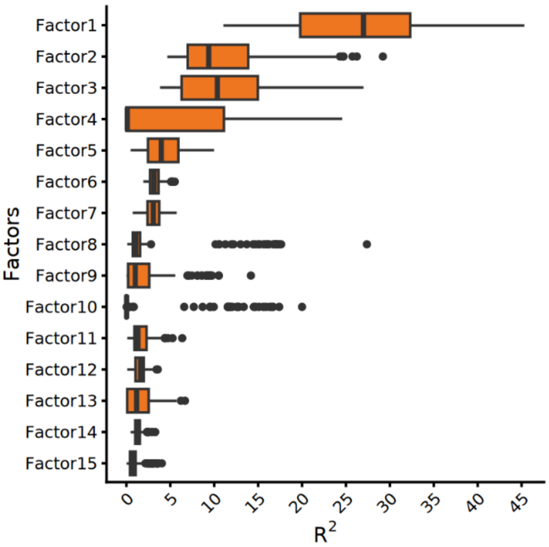


**C. Cell-cell communication patterns across the factors for the initial round of CCCI analysis (Factors, n =15)**

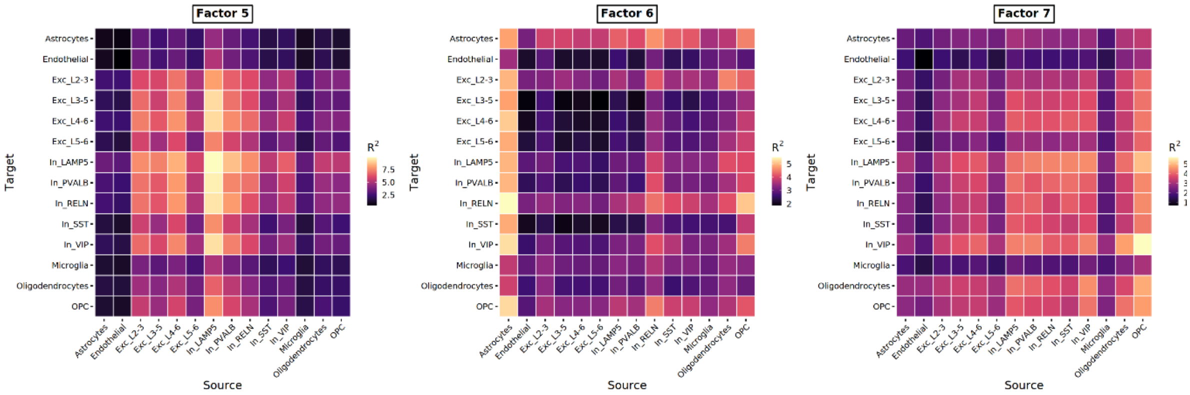


**D. Factor 6 scores across batches for the initial round of CCCI analysis (Factors, n =15)**

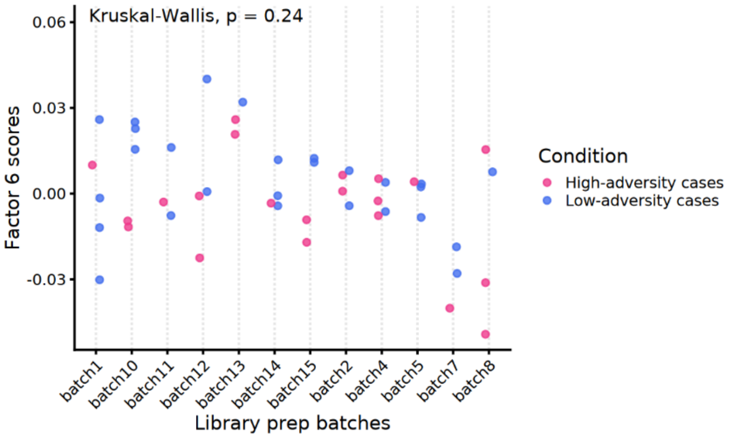

**E. Comparison of factor scores between high- and low-adversity cases from the further rounds of analyses**

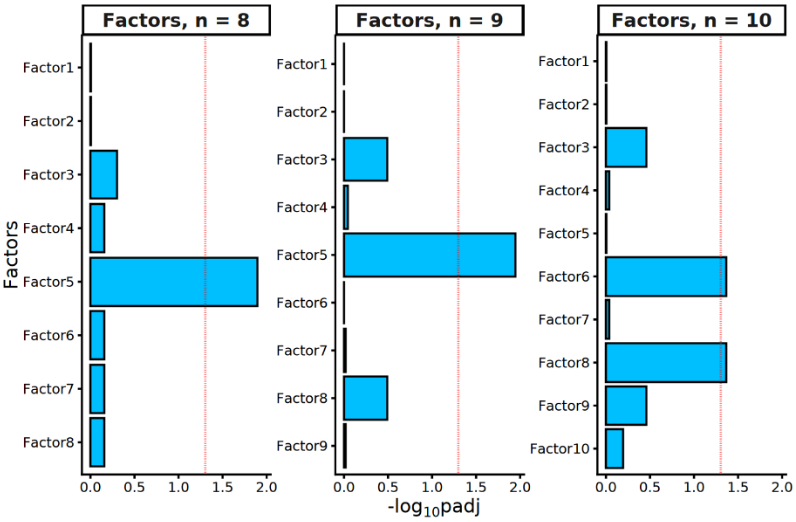


**F. Distribution of selected factor scores across the batches for further rounds of analyses**

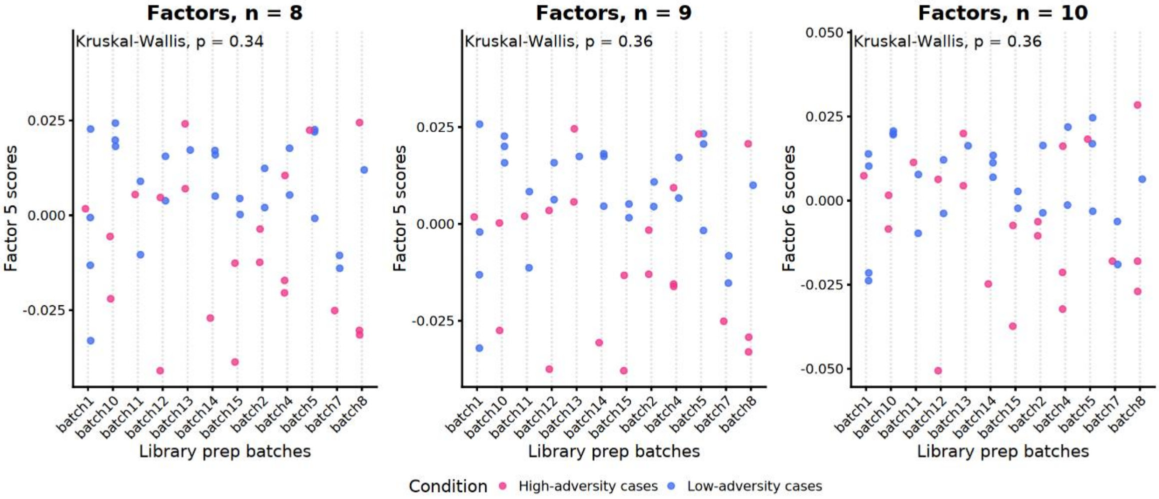


**G. Scores of the significantly different factors acorss the diagnoses**

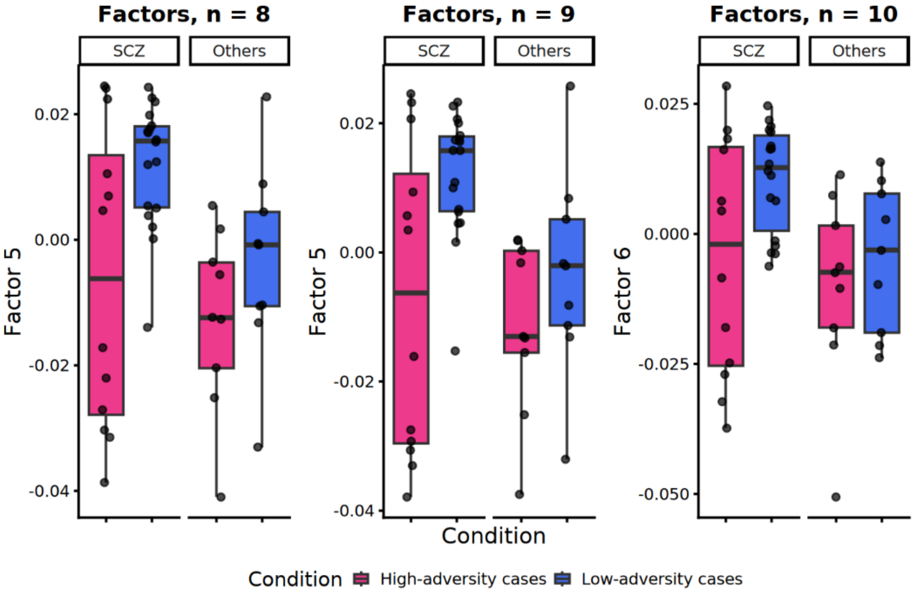

**Figure S23: Cell-cell communication inference for psychiatric cases with high or low adversity exposures.**

**(A)** -log10-transformed p values (raw) for the 15 factors from the initial round of cell-cell communication inference (CCCI) analysis, where the factor number was intentionally kept high for exploratory purposes. P values were estimated by fitting linear models to the factors scores to account for biological and technical covariates of interest. The vertical line indicates p value of 0.05.

**(B)** Distributions of $R^2$ values of cell-cell communication-related factors ($n = 15$). These values indicate how much variance for each source-target cell pair is being explained by that factor.

**(C**) Cell-cell communication patterns captured by factors 5, 6 and 7 from the initial exploratory analysis with 15 factors. Factors 5, 6 and 7 had mean $R^2$ values of $> 3$ and p-values of $< 0.1$ for comparison between the scores from high- and low-adversity cases. Only factor 6, which had a p value of $< 0.05$, captured cell-cell communications involving specific cell-type, namely astrocytes as the main source. Factors 5 and 7, by contrast, captured patterns involving broad participation of multiple cell-types.

**(D)** Scores of factor 6 from cell-cell communication inference across the library preparation batches. No significant differences in factor 6 scores were observed across the batches, with a p-value of 0.24 from Kruskal-Wallis test.

**(E)** -log10-transformed adjusted p values for all the factors across three rounds of follow-up analyses with 8, 9 and 10 factors. Factor scores were compared between high- and low-adversity cases. Linear models were fitted to the factor scores and the p values were adjusted using Benjamin-Hochberg (BH) method. The vertical line represent padj $< 0.05$. All analyses had at least one factor with significantly different (padj $< 0.05$) scores between the conditions.

**(F)** Batch distribution of scores of the factors that showed significant differences (padj $< 0.05$) between high- and low-adversity cases and were chosen for further explorations based on the cell-cell communication patterns they captured. None of these factor scores were impacted by batch effects (Kruskal-Wallis, $p > 0.05$).

**(G)** Scores of the factors from the follow-up rounds of analyses (with factors 8, 9 and 10) across the diagnoses. Schizophrenia and the rest of the diagnoses were visualized separately. In general, high-adversity cases had lower scores compared to low-adversity cases for all these factors. However, due to small sample sizes, linear models were not fitted to these values. It was however previously shown (in panel F) that these factor scores were not impacted by library preparation batches. Therefore, the differences in median values between high- and low-adversity cases were unlikely to be due to batch effects.
